# EasyGuide 4: A Multimodal CRISPR System for *Saccharomyces cerevisiae* via In Vivo gRNA and Donor Assembly

**DOI:** 10.64898/2026.12.15.774374

**Authors:** Joneclei Alves Barreto, Lucas Souza de Bem, Sara Franchin Duarte de Souza, Ana Paula Jacobus, Jeferson Gross

## Abstract

CRISPR/Cas9 technologies have transformed synthetic biology in *Saccharomyces cerevisiae*, yet many genome-editing workflows remain constrained by the need to pre-clone functional components in *Escherichia coli*. Here, we present EasyGuide 4, a next-generation vector platform that unifies diverse CRISPR applications via in vivo assembly of gRNA and DNA donor cassettes from PCR amplicons in yeast. The streamlined pEasyG4 series offers a range of selectable markers (*nat*, *hph*, *zeo*, *kan*, *URA3*) and replication origins (2µ and CEN/ARS), enabling standardized PCR amplification and modular multi-gRNA assembly, with the potential to express up to six gRNAs across independently selectable episomes. Combined with the EasyOligo strategy, it condenses donor generation, gRNA vector assembly, and strain transformation into a single-day workflow without in vitro ligation or bacterial propagation. For genomic deletions, pEasyG4 vectors achieved efficiencies of up to 100% for single-gene knockouts, 63–80% for double knockouts, and over 80% for simultaneous triple-gene deletion driven by a tripartite donor. We further demonstrate that pEasyG4 enables straightforward in vivo assembly of multi-gRNA vectors for CRISPRi, CRISPRa, and cytidine base editing. Complementary to gRNA cloning, EasyAssembler and EasyFusion facilitate the construction of multipart DNA donors and expression cassettes. To demonstrate its applicability to pooled phenotypic screening, we competed 31 CRISPR-modified strains alongside four controls under industrial stresses (acetic acid, furfural, and lignocellulosic hydrolysate), tracking strain dynamics by sequencing 20-nt gRNA spacers as intrinsic barcodes. Altogether, EasyGuide 4 provides a robust, flexible, and cost-effective platform for streamlining genome engineering and accelerating yeast cell factory development.

## INTRODUCTION

CRISPR/Cas9-based genome editing has greatly expanded the scope of biotechnology, enabling precise genomic modifications across diverse organisms and facilitating the engineering of optimized cell factories.^1^ This progress has been particularly significant in *Saccharomyces cerevisiae*, a model eukaryotic organism that combines genetic tractability with conserved cellular machinery. Its widespread use in bioethanol production, commodity chemical synthesis, and research involving metabolic engineering and adaptive laboratory evolution^2–8^ creates a sustained demand for rapid, user-friendly, and versatile genome engineering tools.

Since its initial adaptation to *S. cerevisiae* by DiCarlo et al.,^9^ CRISPR/Cas-based genome engineering in yeast has evolved rapidly. Continuous technological refinements have streamlined vector architectures, simplified multi-gRNA assembly workflows, and enabled high-efficiency multiplex editing, as reviewed elsewhere.^10–13^ Beyond double-strand break-mediated editing, the development of catalytically inactive Cas9 (dead Cas9, dCas9) and Cas9 nickase (nCas9) variants fused to specialized effector domains has expanded the yeast toolkit to encompass targeted transcriptional repression (CRISPRi), activation (CRISPRa), and cytidine base editing (CBE).^10–15^ Collectively, these advances reflect ongoing efforts to simplify, modularize, and expand CRISPR tools for high-throughput synthetic biology applications in *S. cerevisiae*.

Despite these advances, many CRISPR/Cas9 workflows in *S. cerevisiae* still rely on gRNA and donor pre-cloning in *E. coli*, a multistep process encompassing in vitro ligation, bacterial transformation, colony screening, plasmid isolation, and sequence verification that typically requires at least three days. To bypass these time-consuming steps and accelerate yeast genome editing, the EasyGuide platform, based on the pEasyG1–3 vectors, was developed to enable direct in vivo gRNA assembly through native homologous recombination of PCR products in yeast, consolidating vector construction and genome editing into a single transformation step.^16^ Although the pEasyG1–3 series simplified this workflow, further opportunities remained to optimize vector architecture, enhance modularity, extend the platform to other CRISPR modalities, and exploit its modular design for multipart DNA assembly and broader cloning applications.

Building on this foundation, we present EasyGuide 4, a next-generation platform that expands the scope of in vivo DNA assembly for CRISPR-based engineering in *S. cerevisiae*. The redesigned pEasyG4 vector series combines optimized plasmid architectures with an expanded range of selectable markers and replication origins, while the EasyOligo, EasyAssembler, and EasyFusion strategies further simplify gRNA cloning and the construction of repair donors and complex DNA cassettes. We demonstrate the versatility of this integrated platform through efficient genome editing, transcriptional modulation, cytidine base editing, and pooled phenotypic screening, exploiting gRNA spacers as intrinsic molecular barcodes.

## RESULTS

### pEasyG4 Plasmids and In Vivo gRNA Cloning from PCR Modules

The EasyGuide system exploits the efficient endogenous homologous recombination machinery of *S. cerevisiae* to assemble DNA fragments with terminal homology into functional plasmids. Building on this principle, our earlier pEasyG1–3 vector series bypassed laborious *E. coli* pre-cloning by enabling direct in vivo gRNA vector assembly.^16^ The new pEasyG4 design retains the core gRNA assembly mechanism of the earlier pEasyG3 series, whereby two compact PCR amplicons lacking bacterial backbone sequences are generated using universal primers gA and gB (Figures 1A and 1B). The 5′ overhangs of these primers carry the 20-nt spacer and its reverse complement, while their 3′ core regions anneal to the gRNA scaffold and the p*SNR52* promoter, respectively. This bipartite architecture yields two linear amplicons: one carrying the 2µ replication origin and the other a selectable marker (e.g., *nat*, *hph*, or *zeo*). Upon co-transformation of these unpurified PCR products into host cells expressing Cas9 from the separate plasmid pEasyCas9 (*kan*), homologous recombination at the 20-bp spacer overlaps generates a circular episomal vector in which the p*SNR52* promoter drives gRNA transcription. Because vector assembly occurs directly within Cas9-expressing cells, gRNA cloning and targeted genome editing are consolidated into a single transformation step.

**Figure 1.**
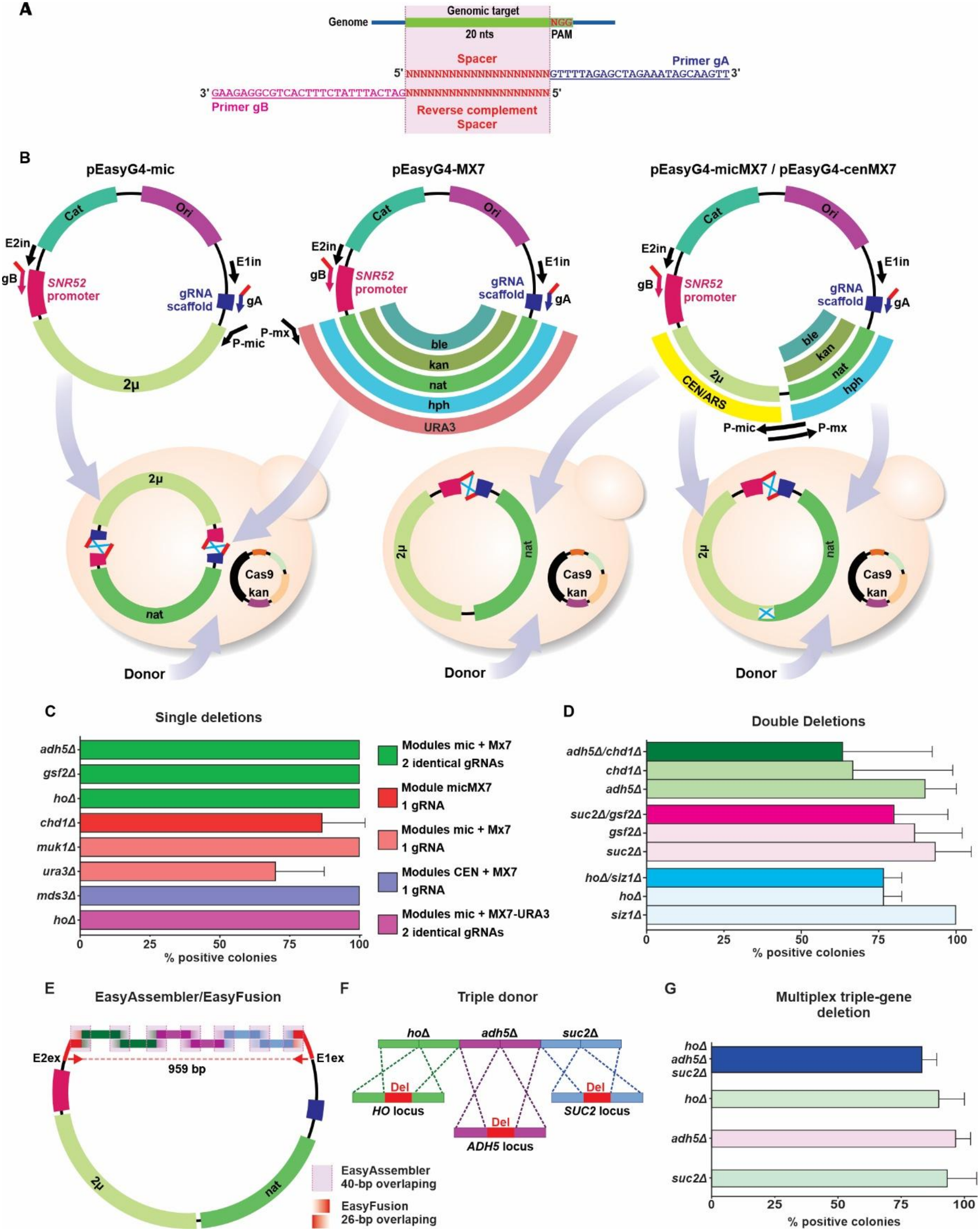
The EasyGuide 4 platform. (A) Universal primers gA and gB for PCR amplification of pEasyG4 modules, with 5′ overhangs specifying the 20-nt spacers. (B) pEasyG4 vector series showing functional elements and primer-binding sites for modular PCR amplification. Co-transformation of PCR modules into a Cas9-expressing host promotes homologous recombination between overlapping ends, reconstituting functional episomal gRNA vectors and driving genome editing in the presence of co-transformed repair donors. (C) Genome-editing efficiencies (% positive colonies) for single-gene deletions achieved by assembling mic and MX7 modules (PCR-amplified from pEasyG4-mic and pEasyG4-MX7), circularizing micMX7 amplicons (from pEasyG4-micMX7), or using cenMX7 (pEasyG4-cenMX7) and MX7-URA (pEasyG4-MX7-URA) modules. (D) Simultaneous double-gene deletions, showing locus-specific and double-knockout efficiencies within the same transformation population. (E) Composite repair donor assembly using EasyAssembler (direct in vivo homologous recombination with 40-bp overlaps) or EasyFusion (in vitro fusion PCR with 26-bp overlaps followed by transformation and in vivo assembly). The assembled donor was recovered as a 959-bp PCR product using primers E1ex and E2ex. (F) Schematic representation of the composite repair donor designed for simultaneous deletion of *HO*, *ADH5*, and *SUC2*. (G) Simultaneous triple-gene deletion, showing locus-specific and triple-knockout efficiencies within the same transformation population. Bars and error bars represent the mean ± standard deviation (SD) of three independent transformations, with 10 colonies screened per transformation for each experimental condition.

To optimize PCR amplification, the pEasyG4 series (Figure 1B) was engineered to reduce amplicon lengths relative to those of the earlier pEasyG3 vectors (Table S3). The p*SNR52* promoter was shortened by 53 bp, the p*TEF* promoter of the MX selection cassette^17^ by 81 bp, and the original cassette terminator (t*TEF*) by 155 bp. The shortened terminator was subsequently fused to the synthetic terminator Tsynth7.^18^ Additionally, a 74-bp nonfunctional intervening sequence between the promoters was removed, and a minimized yeast 2µ replication origin was adopted. These modifications generated the pEasyG4-mic template for PCR amplification of the 2µ module and the pEasyG4-MX7 template series carrying antibiotic resistance markers—*zeo* (zeocin), *nat* (nourseothricin), *hph* (hygromycin B), and *kan* (geneticin)—as well as the *URA3* auxotrophic marker, which enables counterselection and plasmid curing using 5-fluoroorotic acid (5-FOA) (Figure 1B and Figures S1–S6). Amplification of these compact templates with primers gA and gB yields shorter PCR products intended to improve PCR efficiency and facilitate DNA uptake during yeast transformation.

The two-module pEasyG4 architecture, based on PCR amplicons derived from pEasyG4-mic (2µ replication origin) and pEasyG4-MX7 (selectable marker), enables in vivo assembly of vectors expressing two gRNAs with either identical or distinct spacers. Vectors carrying identical gRNAs achieved 100% editing efficiency for single-gene deletions of *ADH5*, *GSF2*, and *HO* (Figure 1C). This configuration may also provide functional redundancy against sporadic oligonucleotide synthesis errors, as an intact gRNA copy could compensate for a defective spacer in the other. Alternatively, vectors assembled with two distinct gRNAs enabled simultaneous deletion of two genes, with editing efficiencies ranging from 63% to 80% (Figure 1D).

In addition to plasmids carrying separate selectable markers and replication origins, we engineered a consolidated architecture designated as the pEasyG4-micMX7 series (Figure 1B and Figures S7–S10). This series combines the 2µ replication origin and a selectable marker (*zeo*, *nat*, *kan*, or *hph*) into a single module, enabling in vivo single-gRNA vector assembly through circularization of a single PCR amplicon generated with primers gA and gB. This approach, however, requires DpnI digestion to eliminate template plasmid carryover. Alternatively, DpnI digestion can be bypassed by pairing universal primers P-mx and P-mic with gA and gB, respectively, to amplify the selectable marker and 2µ replication origin as separate fragments from either distinct pEasyG4-micMX7 plasmids or the pEasyG4-mic and pEasyG4-MX7 template series (Figure 1B). Using these single-gRNA configurations, deletions of *CHD1*, *URA3*, and *MUK1* were achieved with editing efficiencies ranging from 70% to 100% (Figure 1C).

To further expand gRNA cloning versatility, we developed the low-copy-number vector pEasyG4-cenMX7, in which the 2µ replication origin was replaced with a CEN/ARS element (Figure 1B and Figure S11). This vector was validated for gRNA assembly and genome editing through deletion of *MDS3*, achieving 100% editing efficiency (Figure 1C).

Together, these vector modifications and cloning configurations highlight the modularity of the EasyGuide 4 system. By using complementary gA and gB primer overhangs carrying distinct 20-nt spacer sequences, multiple PCR amplicons can be assembled in vivo into a single circular vector expressing multiple gRNAs, each driven by an individual *SNR52* promoter. This strategy was demonstrated through the assembly of three-gRNA vectors for CRISPRi and CRISPRa (Figure 4) and four-gRNA vectors for cytidine base editing (Figure 5). Beyond multiplexing within a single plasmid, the expanded range of antibiotic resistance markers (*kan*, *nat*, *hph*, and *zeo*) enables the maintenance of multiple independently selectable episomes. Since pEasyCas9 carries the *kan* marker, the remaining three markers (*nat*, *hph*, and *zeo*) allow the coexistence of up to three distinct pEasyG4 vectors, potentially expressing six gRNAs in total (Figure S12). These vectors can be introduced simultaneously or through sequential transformations without intermediate plasmid curing.^16^

### EasyAssembler and EasyFusion: Multipart DNA Assembly with pEasyG4

Having demonstrated the functionality of pEasyG4 for gRNA cloning, we extended its in vivo assembly framework to the construction of composite repair donors for CRISPR/Cas9 genome editing and broader multipart DNA assembly applications. Although we previously employed the pEasyG3 system to assemble genetic cassettes for genomic modifications,^19^ the structural optimizations introduced in pEasyG4 further facilitate this approach, herein designated EasyAssembler. This strategy relies on PCR-amplified DNA fragments carrying 40-bp terminal overlaps between adjacent modules (Figures 1E and 2). Upon co-transformation into *S. cerevisiae* with either a PCR-linearized vector backbone (primers E1in/E2in; Figures 1B and 2A) or separate modules carrying the replication origin (primers E2in/P-mic) and selectable marker (primers E1in/P-mx), endogenous homologous recombination mediates the assembly of the overlapping DNA fragments into a circular plasmid (Figures 1E and 2A,B; Table S3).

**Figure 2.**
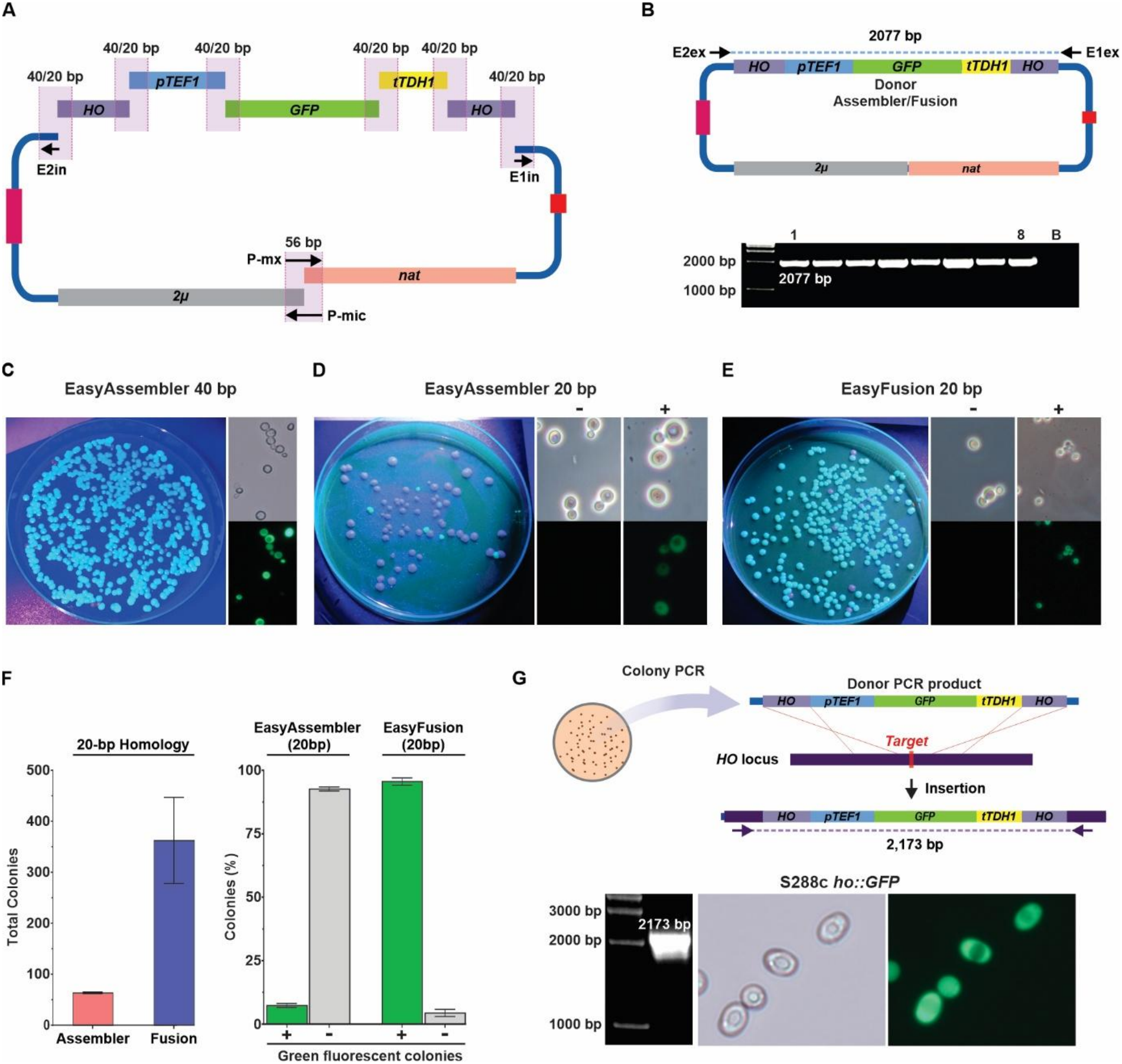
Multipart DNA assembly via EasyAssembler and EasyFusion. (A) Assembly scheme of the p*TEF1-GFP*-t*TDH1* reporter cassette targeting the *HO* locus using EasyAssembler (40-bp and 20-bp overlaps) or EasyFusion (20-bp overlaps), together with vector backbone modules carrying the 2µ replication origin and the *nat* resistance marker. (B) Plasmid structure containing the assembled cassette (2,077 bp) and agarose gel electrophoresis of diagnostic PCR amplicons (lanes 1–8; B, blank control). (C–E) Transformation plates illuminated with a handheld UV-A light source to distinguish GFP-expressing (+) from nonfluorescent (−) colonies: EasyAssembler with 40-bp overlaps (C), EasyAssembler with 20-bp overlaps (D), and EasyFusion with 20-bp overlaps (E). Insets show brightfield and fluorescence microscopy images of representative colonies. (F) Quantification of total transformant yield and assembly efficiency, estimated from the proportion of green fluorescent colonies, highlighting the performance of EasyFusion with 20-bp overlaps. Bars and error bars represent the mean ± SD of three independent transformations. (G) Chromosomal integration of the reporter cassette at the *HO* locus in strain S288C (*hoΔ::*p*TEF1-GFP-*t*TDH1*), confirmed by diagnostic colony PCR (2,173-bp amplicon) and fluorescence microscopy showing homogeneous intracellular GFP expression.

To reduce oligonucleotide synthesis costs, we also evaluated DNA assembly using shorter terminal overlaps (20–26 bp). However, direct co-transformation of fragments with these shorter overlaps resulted in lower assembly efficiency than that achieved with 40-bp overlaps (Figures 2C,D). To address this limitation, we developed EasyFusion, a strategy incorporating a preliminary in vitro fusion PCR step. Individual PCR amplicons are pooled and co-purified on a single silica column, and the resulting eluate is subjected to primerless fusion PCR (15–30 cycles with a 15-s extension time). This step promotes the extension and partial fusion of overlapping fragments before in vivo assembly. The resulting PCR products can be directly transformed into yeast without further purification. By extending terminal homologies prior to transformation, EasyFusion substantially improves the assembly efficiency of DNA fragments with short overlaps while reducing oligonucleotide synthesis costs.

The EasyFusion strategy was validated through the construction of a composite repair donor designed for simultaneous deletion of *HO*, *ADH5*, and *SUC2* (Figures 1E,F; Table S3). Each individual donor was designed by joining the left and right homology arms flanking the target locus. Assembly of the composite triple donor thus required six distinct DNA fragments and the vector backbone PCR-amplified with primers E1in/E2in. Three independent transformations using EasyFusion yielded 100% correctly assembled constructs among the analyzed colonies (Figure S20), whereas direct assembly using EasyAssembler yielded very few transformants.

A key advantage of the EasyAssembler and EasyFusion strategies is the recovery of assembled DNA constructs by colony PCR, bypassing plasmid extraction. In most cases, assembled cassettes can be amplified directly from yeast transformants using primers E1ex/E2ex (Figures 1E and 2B). Alternatively, transformants can be cultured overnight for conventional DNA extraction. To demonstrate the applicability of this workflow, we recovered the composite triple donor by colony PCR and used the resulting amplicon for simultaneous genome editing at three loci (*HO*, *ADH5*, and *SUC2*). Colony screening confirmed efficient triple-gene deletion, with over 80% of analyzed colonies carrying all three deletions (Figure 1G).

To compare the performance of EasyAssembler and EasyFusion in assembling complex expression cassettes, we designed a green fluorescent protein reporter construct (p*TEF1-GFP*-t*TDH1*) flanked by homology arms for genomic integration at the *HO* locus (Figures 2A,B). The donor cassette comprised five DNA modules: the p*TEF1* promoter, the *GFP* coding sequence, the t*TDH1* terminator, and two flanking *HO* homology arms. These five fragments were assembled with two vector backbone modules carrying the 2µ replication origin and the nourseothricin resistance marker (*nat*), respectively.

In vivo assembly assays using EasyAssembler revealed a strong dependence on terminal overlap length. While 40-bp overlaps supported efficient assembly and high transformant yields, reducing these overlaps to 20 bp substantially impaired assembly performance (Figures 2C,D), yielding approximately 60 colonies, of which only ∼8% displayed green fluorescence (Figure 2F). In contrast, EasyFusion enabled efficient assembly with 20-bp overlaps by incorporating a preliminary in vitro fusion PCR step. Transformation of the resulting PCR products into *S. cerevisiae* led to a sixfold increase in transformant yield (∼360 colonies) and an increase in assembly efficiency to over 95%, as determined by the proportion of green fluorescent colonies (Figures 2E,F).

The EasyFusion-assembled donor was recovered by colony PCR as a 2,077-bp amplicon and directly deployed to drive CRISPR/Cas9-mediated integration at the *HO* locus (*hoΔ::*p*TEF1-GFP-*t*TDH1*), with a gRNA vector assembled from PCR-amplified pEasyG4-mic and pEasyG4-MX7 modules. Colony PCR using external locus-flanking primers confirmed the targeted integration, yielding the expected 2,173-bp diagnostic amplicon (Figure 2G). Fluorescence microscopy confirmed reporter expression, revealing intense and homogeneous intracellular green fluorescence in all analyzed cells from edited colonies. Subsequent sequencing of the integrated cassette confirmed the correct assembly of all constituent fragments without sequence errors.

### EasyOligo: A Strategy for Rapid gRNA Cloning and Donor Generation

To streamline gRNA cloning and reduce PCR reaction times, we devised the EasyOligo strategy. This approach relies on a 40–50-nt single-stranded central oligonucleotide (Oligo C-gRNA) carrying a 20-nt target spacer flanked by 10–15-nt homology tails matching the p*SNR52* promoter and the gRNA scaffold, respectively (Tables S1 and S2). The central oligonucleotide is PCR-amplified using universal primers P70 and G70 to generate a 160-bp double-stranded DNA (dsDNA) product (Figure 3A). This amplicon is directly co-transformed into *S. cerevisiae* with linear pEasyG4 backbone fragments previously PCR-amplified using tailless gA and gB primers. Endogenous homologous recombination reconstitutes functional episomal gRNA vectors, enabling Cas9-mediated genomic cleavage. A key operational advantage of EasyOligo is that linear vector backbones can be PCR-amplified in bulk, purified, and stored in ready-to-use aliquots, requiring only rapid PCR amplification of the target-specific central oligonucleotide for each new gRNA construct (Figure 3A).

**Figure 3.**
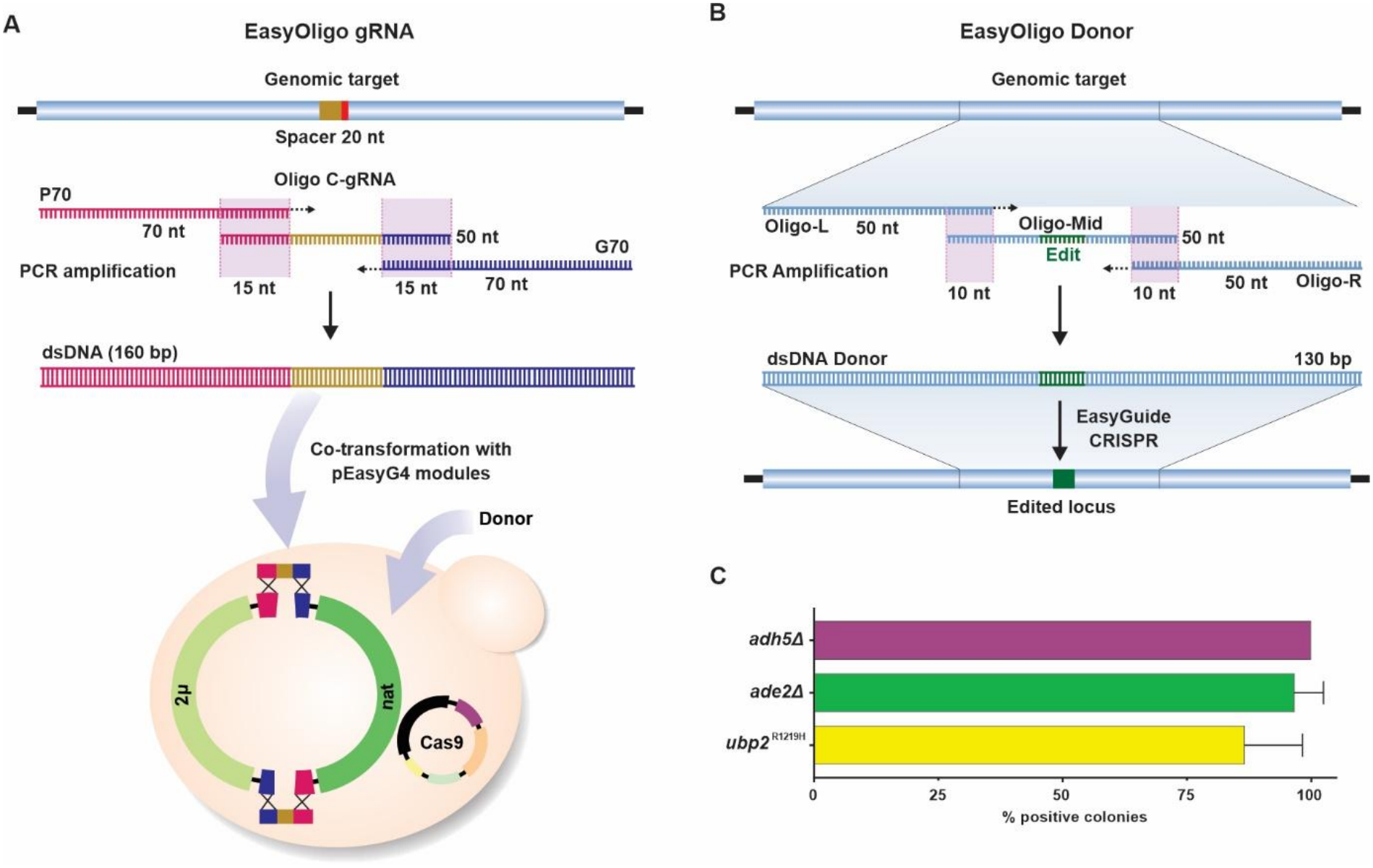
The EasyOligo system for gRNA and repair donor assembly. (A) gRNA cloning strategy based on a central single-stranded oligonucleotide (Oligo C-gRNA) PCR-amplified using universal primers P70 and G70. The resulting amplicon is co-transformed with pEasyG4 backbone modules. (B) Three-oligonucleotide assembly scheme (Oligo-L, Oligo-Mid, and Oligo-R) for PCR-based generation of repair donors carrying targeted genetic alterations. (C) Genome-editing efficiencies (% positive colonies) using EasyOligo-generated gRNAs and repair donors for single-gene deletions (*adh5Δ*, 100%; *ade2Δ*, ∼96%) and introduction of a targeted point mutation (*ubp^2R1219H^*, ∼86%). Bars and error bars represent the mean ± SD of three independent transformations, with ten colonies screened per transformation, except for the third *ade2Δ* replicate, in which 15 colonies were screened.

Similarly, EasyOligo enables the generation of repair donors for gene deletions and targeted nucleotide substitutions through a three-oligonucleotide assembly strategy. A central oligonucleotide (Oligo-Mid) carrying the desired genetic alteration is flanked by two lateral oligonucleotides (Oligo-L and Oligo-R) that provide the chromosomal homology arms. The individual oligonucleotides range from 37 to 60 nt in length, typically 50 nt, with terminal overlaps of 10–20 nt (Tables S1 and S2). A brief PCR reaction assembles these oligonucleotides into 111–159-bp double-stranded DNA repair donors ready for yeast transformation, substantially reducing experimental preparation time (Figure 3B).

The EasyOligo strategy for gRNA and repair donor generation achieved high genome-editing efficiencies, reaching 100% positive colonies in benchmark assays (Figure 3C). Although our experience suggests that editing efficiencies with oligonucleotide-derived donors may be slightly lower than those obtained with conventional cloned donors, the substantial time savings and the ability to perform direct heat-shock transformation using unpurified PCR products make EasyOligo a practical and cost-effective approach for high-throughput yeast genome engineering.

### pEasyG4-Mediated Multi-gRNA Assembly for CRISPRi and CRISPRa

Beyond conventional genome editing, we evaluated the EasyGuide 4 platform for multi-gRNA assembly in CRISPR interference (CRISPRi) and CRISPR activation (CRISPRa) systems. Both approaches rely on a catalytically inactive Cas9 (dCas9), carrying the D10A and H840A substitutions in SpCas9, fused to specialized effector domains that modulate transcription without inducing double-strand DNA breaks.^20^ In CRISPRi, dCas9 is fused to Mxi1, a mammalian-derived repressor domain that recruits transcriptional corepressor complexes to attenuate or silence target gene expression.^21,22^ Conversely, CRISPRa employs dCas9 fused to VPR, a synthetic tripartite activation domain comprising VP64, p65, and Rta, which promotes transcriptional activation through the recruitment of transcriptional machinery.^23^ To evaluate the compatibility of pEasyG4-mediated multi-gRNA assembly with these systems in *S. cerevisiae*, we employed the previously established CRISPRi plasmid EC2_3_dCas9_Mxi1_sgRNA and CRISPRa plasmid EC2_10_dCas9_VPR_HC_sgRNA.^14^

Transcriptional activation and repression assays were performed in *S. cerevisiae* S288C harboring the p*TEF1-GFP*-t*TDH1* reporter cassette integrated at the *HO* locus (Figure 2G) and carrying either the EC2_10_dCas9_VPR_HC_sgRNA (CRISPRa) or EC2_3_dCas9_Mxi1_sgRNA (CRISPRi) plasmid. These strains were transformed with PCR amplicons derived from pEasyG4-mic and pEasyG4-MX7 to assemble a vector expressing three gRNAs (Figure 4A) targeting distinct sites within the p*TEF1* promoter (Figure 4B). As controls, strains were transformed with non-targeting gRNA vectors assembled using the same plasmid architecture. Flow cytometry revealed a marked increase in GFP fluorescence intensity upon CRISPRa-mediated activation relative to the controls (Figure 4C), demonstrating the functionality of pEasyG4-derived multi-gRNA vectors. Notably, CRISPRa targeting the p*TEF1* promoter was also associated with a substantial growth defect, possibly due to increased expression of the endogenous *TEF1* gene, as its overexpression is known to impair yeast growth.^24^

**Figure 4.**
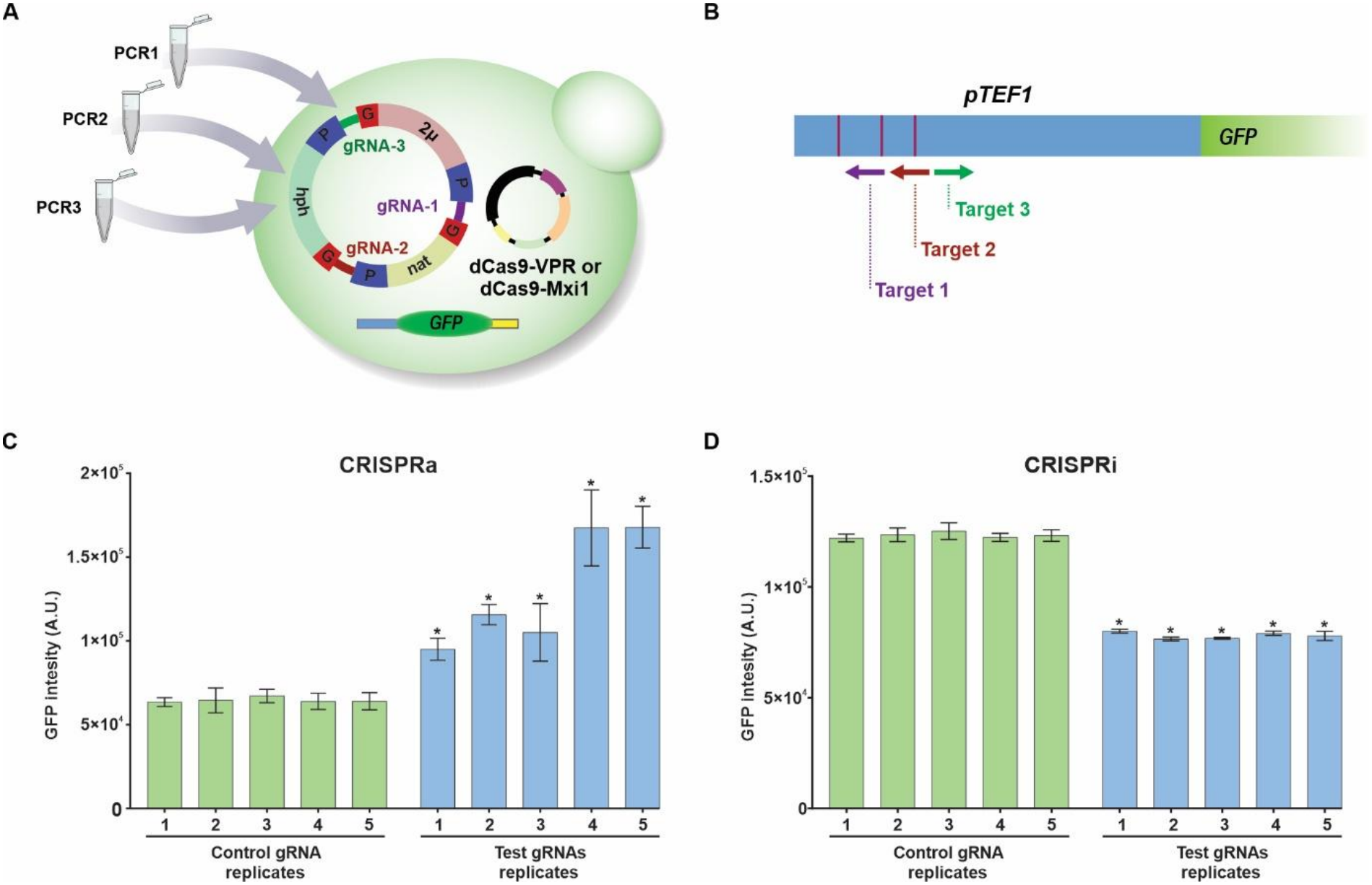
Transcriptional regulation of GFP expression by CRISPRa and CRISPRi using pEasyG4 vectors. (A) Schematic representation of in vivo multi-gRNA vector assembly from pEasyG4 PCR amplicons (PCR1–3) in *S. cerevisiae* carrying a chromosomally integrated p*TEF1-GFP* reporter and either the dCas9-VPR (CRISPRa) or dCas9-Mxi1 (CRISPRi) effector. (B) Positions of gRNA target sites (Targets 1–3) within the p*TEF1* promoter, with red dashes indicating upstream activation sequences (UAS). (C,D) Flow cytometry quantification of GFP fluorescence intensity (arbitrary units, a.u.) showing transcriptional activation mediated by dCas9-VPR (C) and transcriptional repression mediated by dCas9-Mxi1 (D) across five independent transformants (1–5) relative to non-targeting controls (Control gRNA 1–5). Each bar represents the mean ± SD of three independent cultures grown from an individual transformant. Statistical significance was assessed using two-tailed one-sample Student’s t-tests, comparing the fluorescence values of each experimental transformant with the overall mean fluorescence of the five non-targeting control transformants. Asterisks (*) indicate statistically significant differences (p < 0.01).

Complementing the transcriptional activation achieved with CRISPRa, CRISPRi targeting the pTEF1 promoter significantly reduced GFP fluorescence intensity across all five independent transformants relative to the non-targeting controls (Figure 4D). Together, these results demonstrate that pEasyG4-derived multi-gRNA vectors support both transcriptional activation and repression within the same reporter system. To extend this validation to a different promoter, we evaluated two dual-gRNA configurations targeting the pHSP12 promoter using the Hsp12-GFP reporter.^6^ While gRNAs 1 and 2 effectively repressed basal reporter expression under non-stress conditions, gRNAs 3 and 4 produced no significant repression (Figure S13), highlighting the influence of gRNA target positioning on CRISPRi efficiency, consistent with previous reports.^22,25^

### pEasyG4-Mediated Multi-gRNA Assembly for Cytidine Base Editing

We extended pEasyG4-mediated multi-gRNA assembly to CBE using the pGAL-BE3 plasmid, which expresses the rAPOBEC1-nCas9-UGI fusion protein.^15^ This approach enables targeted C-to-T transitions without requiring double-strand breaks (DSBs) or exogenous DNA repair donors.^26^ Mechanistically, gRNA-directed R-loop formation exposes single-stranded DNA to APOBEC1-mediated cytosine deamination, converting cytosine to uracil. UGI inhibits uracil excision, while nCas9-mediated nicking of the complementary DNA strand biases DNA repair toward the edited allele.^15^ The combination of BE3 with pEasyG4-mediated multi-gRNA assembly provides a flexible framework for multiplexed base editing in *S. cerevisiae*.

To expand selectable marker options, we replaced the original *LEU2* marker of pGAL-BE3 with a nourseothricin resistance cassette (*nat*), generating pGAL-BE3-nat. In this low-copy-number CEN/ARS vector, BE3 expression is controlled by the galactose-inducible p*GAL1* promoter, allowing temporal regulation of base editor activity during pEasyG4-guided editing.^15^

To validate pEasyG4-mediated multi-gRNA assembly for CBE, we selected the counterselectable *URA3* gene and the integrated *GFP* reporter as target loci (Figure 5). Mutational inactivation of *URA3* confers resistance to 5-fluoroorotic acid (5-FOA).^27^ Four gRNAs targeting the region encompassing the first 300 bp of the *URA3* coding sequence were assembled into a single pEasyG4 vector in *S. cerevisiae* harboring pGAL-BE3-nat (Figure 5A). Following galactose induction, spot dilution assays on 5-FOA-containing medium revealed functional inactivation of *URA3* in edited populations relative to the controls (Figure 5B). Oxford Nanopore Technologies (ONT) sequencing of the *URA3* coding sequence revealed mutations concentrated near the gRNA target sites (Figure 5E; Table S4). In addition to the expected C-to-T transitions, noncanonical substitutions (C-to-G and C-to-A) and minor indels were detected. These mutational outcomes have been previously reported and are consistent with the activity of base-excision repair and translesion DNA synthesis pathways acting on uracil intermediates generated by BE3.^28–30^

**Figure 5.**
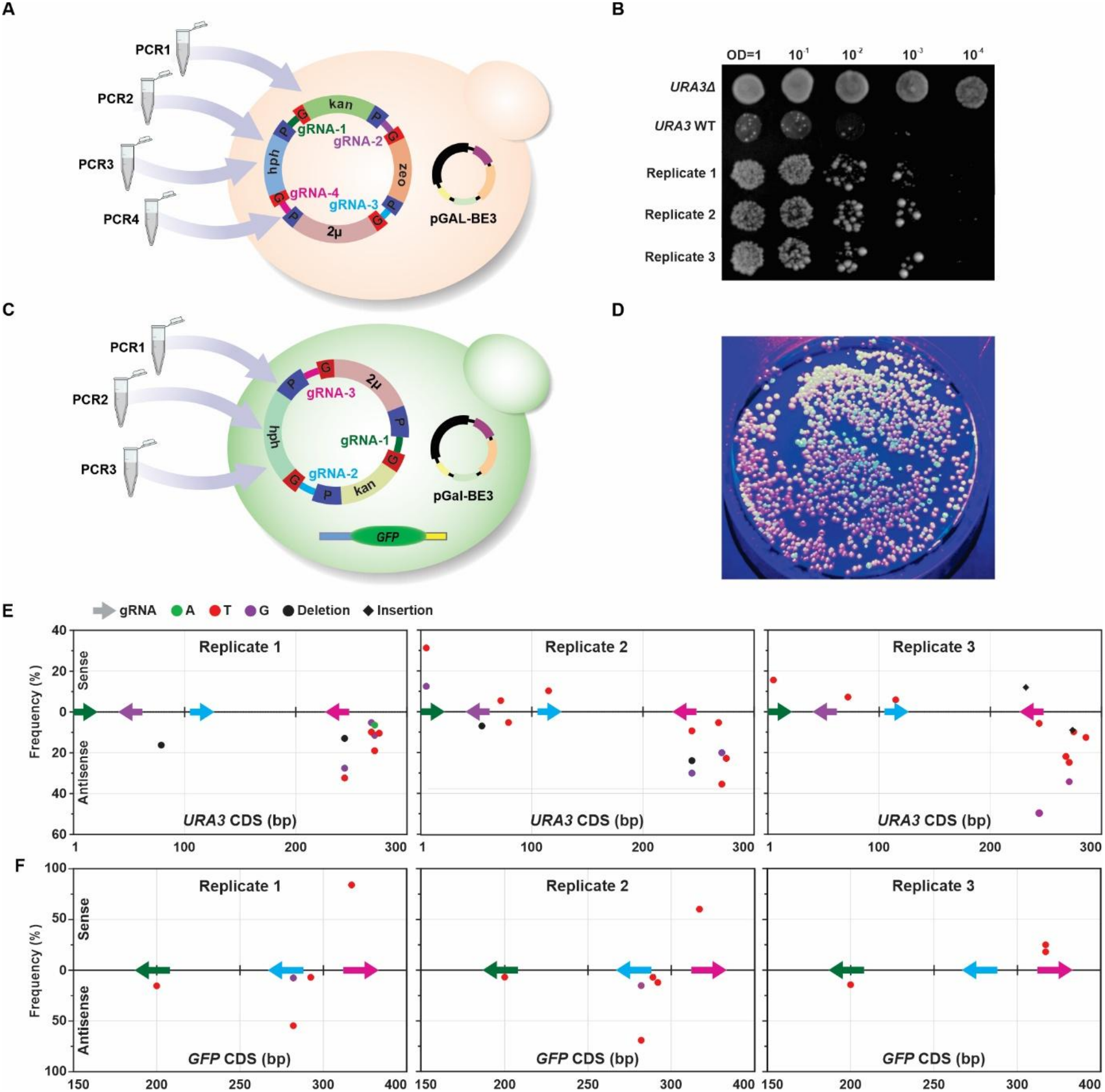
Cytidine base editing at the *URA3* and *GFP* loci using pEasyG4 vectors. (A) In vivo assembly of four *URA3*-targeting gRNAs from PCR amplicons (PCR1–4) in *S. cerevisiae* harboring pGAL-BE3-nat. (B) Spot dilution assay (10-fold serial dilutions to 10⁻⁴ from an initial OD₆₀₀ of 1.0) on 5-FOA-containing medium showing functional inactivation of *URA3* in edited populations (Replicates 1–3) relative to *ura3Δ* and wild-type (WT) controls. (C) In vivo assembly of three gRNAs from PCR amplicons (PCR1–3) targeting the integrated *GFP* reporter. (D) Agar plate illuminated with a handheld UV-A light source, showing fluorescent and nonfluorescent colonies following base editor induction. (E,F) ONT-based positional mutation profiles across the *URA3* (E) and *GFP* (F) coding sequences, showing mutations clustered near gRNA target sites (arrows) on the sense and antisense strands. The mutational spectrum includes canonical C-to-T transitions (red), noncanonical substitutions (C-to-G, purple; C-to-A, green), and indels (black circles and diamonds).

An analogous strategy was applied to the integrated *hoΔ::*p*TEF1-GFP-*t*TDH1* reporter cassette (Figure 2G) in *S. cerevisiae* harboring pGAL-BE3-nat. Three gRNAs targeting the *GFP* coding sequence were assembled into a single pEasyG4 vector (Figure 5C). Following galactose induction, cultures were diluted and plated onto solid medium. Illumination with a handheld UV-A light source revealed a subpopulation of nonfluorescent colonies (Figure 5D). ONT sequencing of the *GFP* coding sequence from independent edited populations revealed predominantly canonical C-to-T transitions clustered near the gRNA target sites, which were absent from the non-targeting control population (Figure 5F; Table S5).

### pEasyG4-Mediated Pooled Fitness Screening under Industrial Stress

Beyond DNA assembly and gRNA cloning, we explored the applicability of pEasyG4 to pooled functional screening by repurposing gRNA spacers as intrinsic molecular barcodes to monitor strain dynamics within mixed populations. As a proof of concept, we assembled a panel of 35 sequence-verified yeast strains comprising 31 engineered lineages carrying candidate genetic alterations derived from previous studies of adaptation to ethanol or sugarcane lignocellulosic hydrolysate (LCH) stress in our laboratory,^3,6^ alongside four non-targeting controls (Table S6). These genetic modifications were introduced using pEasyG4 and included targeted gene deletions, promoter replacement for gene overexpression (p*TEF1-PDR3*), and targeted nucleotide substitutions (Table S2). Following genome editing, the episomal pEasyG4 vectors were retained within each strain, allowing their gRNA spacers to serve as lineage-specific molecular barcodes. The individually generated strains were mixed in equal proportions and subjected to competitive growth in triplicate in control medium (YPS) and under industrial stress conditions, including 3 g/L acetic acid (HAc), 0.4 g/L furfural, and 30% (v/v) sugarcane LCH (Figure 6A).

**Figure 6.**
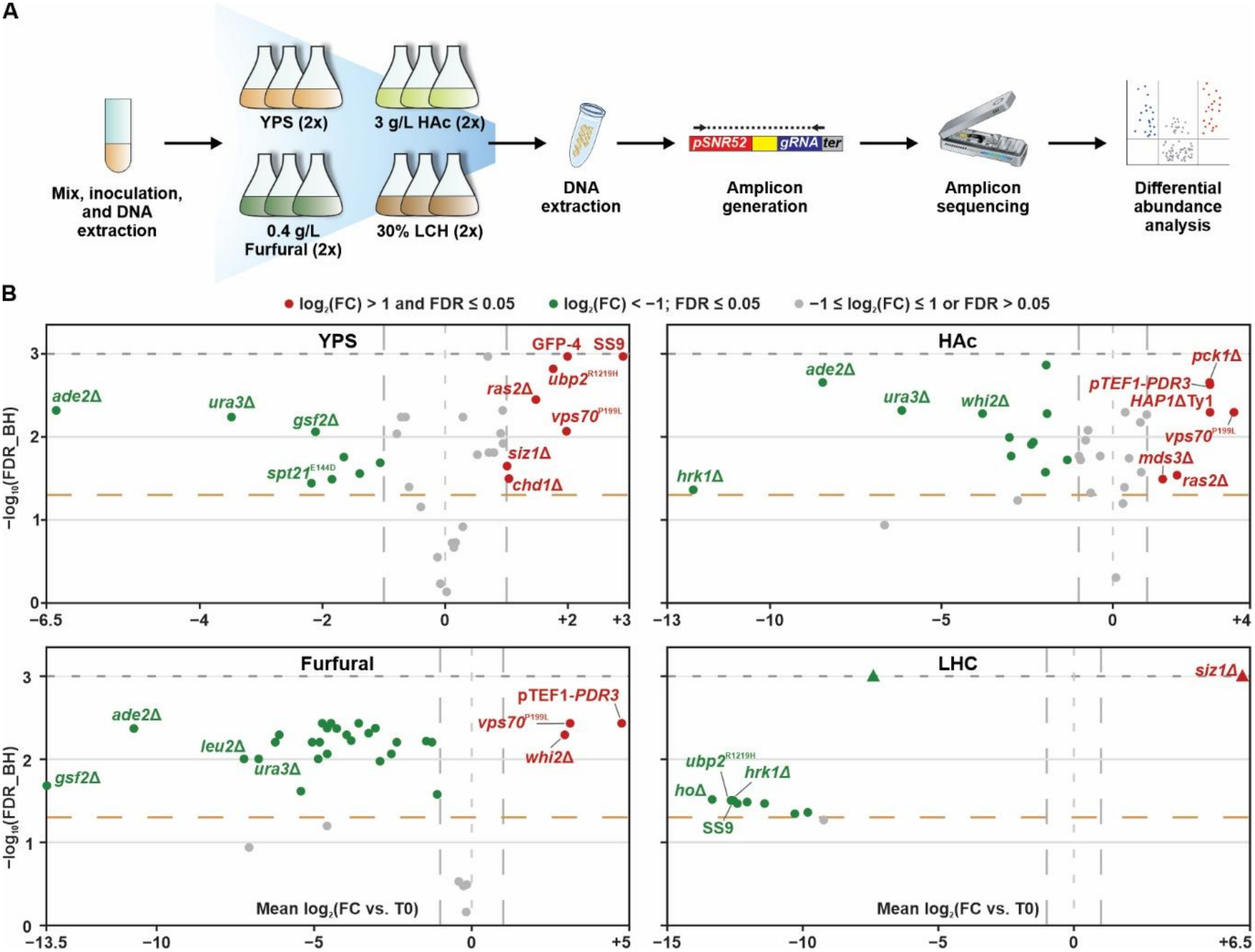
Application of pEasyG4 to strain barcoding and pooled fitness screening under industrial stress. (A) Workflow of the pooled competition assay. A pool of 35 barcoded yeast lineages was cultured in triplicate under four growth conditions: YPS (control), 3 g/L acetic acid (HAc), 0.4 g/L furfural, and 30% (v/v) sugarcane lignocellulosic hydrolysate (LCH). Following two consecutive passages, gRNA spacer barcodes were PCR-amplified from DNA extracted from the initial (T0) and post-competition populations and quantified by ONT sequencing. (B) Volcano plots showing changes in relative lineage abundance (mean log₂FC relative to T0) against statistical significance (−log₁₀ FDR). Red and green circles indicate significantly enriched (log₂FC > 1, FDR ≤ 0.05) and depleted (log₂FC < −1, FDR ≤ 0.05) lineages, respectively. Gray circles indicate lineages not meeting both thresholds. Vertical dashed lines indicate fold-change thresholds (log₂FC = ±1), and the horizontal dashed line indicates the significance threshold (FDR = 0.05). FDR values were calculated using the Benjamini–Hochberg correction. Triangles represent data points exceeding the plot axis limits. Selected genetic variants are labeled. Spacer abundances and statistical analyses are provided in Tables S7 and S8, respectively.

Following two serial passages in Erlenmeyer flasks under each growth condition, total cellular DNA was extracted, and the 20-nt gRNA spacer regions were PCR-amplified and quantified by ONT sequencing. Spacer read counts were normalized to counts per million (CPM) as a proxy for relative lineage abundance (Table S7), enabling pooled fitness profiling across stress conditions.^15,25^ Volcano plots (Figure 6B) display mean log₂ fold changes in abundance relative to the initial population (T0) against statistical significance (−log₁₀ FDR), distinguishing significantly enriched (log₂FC > 1, FDR ≤ 0.05), depleted (log₂FC < −1, FDR ≤ 0.05), and other lineages. Fold changes and Benjamini–Hochberg-adjusted p-values are provided in Table S8.

In control medium (YPS), the non-targeting controls SS9 and GFP-4 were significantly enriched, alongside lineages carrying *vps70^P199L^*, *siz1Δ*, *ubp2^R1219H^*, and *ras2Δ* (Figure 6B). Conversely, auxotrophic mutants (*ade2Δ* and *ura3Δ*) and lineages carrying *gsf2Δ* and *spt21^E144D^* showed significant depletion. Under acetic acid stress (3 g/L HAc), significant enrichment was observed for p*TEF1-PDR3*, *pck1Δ*, *HAP1ΔTy1*, *vps70^P199L^*, *mds3Δ*, and *ras2Δ*, whereas *hrk1Δ*, *whi2Δ*, and auxotrophic mutants were depleted. Under furfural stress (0.4 g/L), p*TEF1-PDR3*, *vps70^P199L^*, and *whi2Δ* showed significant enrichment (Figure 6B). Exposure to 30% LCH resulted in the most pronounced shifts in population composition, with reduced relative abundance of nearly all lineages. Notably, *siz1Δ* was the only variant significantly enriched under this condition, reaching a mean log₂FC of +6.22 (Table S8).

Altogether, these results demonstrate the utility of pEasyG4-based strain barcoding as a rapid primary screening approach for prioritizing candidate adaptive variants from complex pools, paving the way for subsequent validation through conventional growth profiling or pairwise competition assays against reference strains.

## DISCUSSION

Here, we present EasyGuide 4, a multifunctional platform designed to streamline CRISPR-based engineering in *S. cerevisiae* by bypassing conventional gRNA vector construction involving in vitro cloning, *E. coli* propagation, plasmid extraction, and sequence verification.^8,11–13,16^ Although several in vivo assembly methods have been developed to circumvent these limitations,^14,16,31–37^ EasyGuide 4 extends this concept through a modular architecture based on unpurified PCR amplicons, interchangeable selectable markers and replication origins, and flexible multi-gRNA configurations potentially accommodating up to six gRNAs. By combining efficient genome editing with direct in vivo vector assembly, the platform enables gRNA preparation and yeast transformation within a single day.

The EasyOligo strategy further simplifies the pEasyG4 workflow by enabling gRNA cassette synthesis through a one-hour PCR using universal primers and a single 40–50-nt oligonucleotide specifying the 20-nt spacer, together with ready-to-use vector backbone amplicons. In parallel, repair donor generation relies on PCR assembly of three short oligonucleotides (37–60 nt), providing flexibility for introducing nucleotide substitutions, small indels, and precise gene deletions. Moreover, the combined use of EasyOligo and our EasyCAPS web tool (https://easycaps-app.onrender.com)^38^ facilitates donor design incorporating desired genetic alterations alongside silent mutations to disrupt PAM sequences, thereby preventing Cas9 re-cleavage, and introduce diagnostic restriction sites for rapid, low-cost dCAPS genotyping.

Beyond genome editing, EasyAssembler and EasyFusion extend the pEasyG4 platform to in vivo multipart DNA assembly for the construction of repair donors, expression cassettes, and other recombinant DNA constructs. EasyAssembler exploits the endogenous homologous recombination machinery of *S. cerevisiae* to assemble unpurified PCR amplicons with linearized vector backbones in a single transformation. Although 20-bp overlaps may suffice for assembling a small number of fragments, longer overlaps (40 bp) favor the efficient assembly of more complex constructs. To reduce oligonucleotide synthesis costs, EasyFusion incorporates a brief primerless in vitro fusion PCR step that promotes the partial assembly of adjacent fragments, substantially improving in vivo assembly efficiency with 20-bp overlaps. Assembled donors and expression cassettes can be readily recovered by colony PCR without prior DNA extraction. Alternatively, DNA preparations obtained by conventional cell lysis can serve as PCR templates or be used to recover plasmids in *E. coli* when bacterial replication and selection elements are present. By enabling DNA fragment preparation and yeast transformation within a single day without dedicated assembly kits, these strategies offer a practical and cost-effective alternative to Gibson Assembly and Golden Gate assembly.

The modular in vivo multi-gRNA assembly enabled by pEasyG4 extends to transcriptional regulation through CRISPRi and CRISPRa, providing opportunities to investigate gene dosage, dissect regulatory networks, rewire metabolism, and explore genetic targets that are challenging to modify through conventional genome editing, such as essential genes. Furthermore, combining pEasyG4 with pGAL-BE3 enabled donor-free C-to-T base editing at the *URA3* and *GFP* loci. Population sequencing also revealed noncanonical substitutions (C-to-G and C-to-A) and minor indels, consistent with the involvement of base-excision repair and translesion DNA synthesis during cytidine base editing.^28–30^ Together, these mutational outcomes expand the range of accessible genetic alterations, including premature stop codons, amino acid substitutions, and loss-of-function alleles. Although achieving single-nucleotide precision requires minimizing bystander editing and undesired mutational outcomes,^39^ the resulting sequence diversity can be exploited for targeted mutagenesis and directed evolution of specific genomic loci.

The genome editing and transcriptional modulation strategies described above are particularly suited to high-throughput pooled screening. By repurposing the 20-nt gRNA spacer as an intrinsic molecular barcode, changes in relative lineage abundance can be monitored by sequencing without introducing additional barcoding cassettes. As a proof of concept, we applied this approach to a pool of 31 engineered yeast lineages and four non-targeting controls under industrial stress conditions, demonstrating the potential of pEasyG4 for assessing differential fitness across distinct environments through sequencing-based abundance profiling.

Several of the enrichment and depletion patterns observed in our pooled screen are consistent with previously reported genetic determinants of stress tolerance and sensitivity. The enrichment of p*TEF1-PDR3* under both acetic acid and furfural stress is consistent with the involvement of *PDR3* in cellular responses to furanic inhibitors^40^ and organic acids,^41^ potentially through the regulation of multidrug efflux. Similarly, the enrichment of *vps70^P199L^* under both stress conditions is consistent with its previously reported association with tolerance to sugarcane hydrolysate (LCH)^3^ and ethanol.^42^ Under acetic acid stress, the enrichment of *pck1Δ* is consistent with the transcriptional repression of *PCK1* upon acid exposure,^43^ potentially reflecting the benefits of reducing futile gluconeogenesis. The enrichment of *HAP1ΔTy1* may reflect the restoration of respiratory and stress-related functions compromised by the native Ty1 insertion in S288C.^3,44^ Conversely, the depletion of *hrk1Δ* and *whi2Δ* under acetic acid stress is consistent with the involvement of their encoded proteins in Pma1 H⁺-ATPase regulation and Msn2/4-mediated stress signaling, respectively.^45,46^ The contrasting enrichment of *whi2Δ* under furfural stress suggests a condition-dependent fitness trade-off, potentially associated with TORC1-mediated growth regulation.^47^ Notably, *siz1Δ*, which eliminates a SUMO E3 ligase, was the only variant significantly enriched under LCH stress, consistent with previous genome-scale investigations of inhibitor tolerance.^48^ Finally, the depletion of auxotrophic mutants and the retention of non-targeting controls provide internal benchmarks for interpreting the pooled competition results.

While pooled screens enable rapid prioritization of candidate alleles from complex populations, individual hits require validation through conventional phenotypic assays, such as spot assays, growth kinetics, or pairwise competitions, to assess allele-specific fitness contributions. Looking forward, the modular architecture of pEasyG4 offers opportunities for large-scale library construction from array-synthesized oligonucleotide pools, enabling scalable CRISPRi, CRISPRa, and base-editing screens. In these applications, pEasyG4 vectors could serve either as intermediate vehicles for library construction prior to genomic integration or as episomal platforms for gRNA expression. In the latter case, centromeric variants (pEasyG4-cenMX7) offer a low-copy-number format that may help reduce variation in gRNA dosage. Ultimately, EasyGuide 4 provides an accessible and modular framework for combinatorial genetic engineering, functional genomics, and the development of improved yeast cell factories.

## METHODS

### Strains and Growth Conditions

*S. cerevisiae* S288C (GenBank assembly accession GCA_000146045.2) was used as the primary host for genome editing, CRISPRi and CRISPRa assays targeting the *TEF1-GFP* reporter, CBE targeting the *GFP* coding sequence, and pooled growth competition assays. Strain P2c^6^ was used for CRISPRi assays targeting the *HSP12-GFP* reporter, whereas strain DBY43^3^ was employed for multipart DNA assembly using EasyAssembler and EasyFusion and for CBE targeting the *URA3* locus. Strain PE-2_H4 (GenBank assembly accession GCA_905220315.1)^4^ provided the genomic DNA template for allele replacement at the *VPS70* and *HAP1* loci.

Yeast strains were routinely cultured at 28 °C with orbital shaking (120–200 rpm) in YPS medium (1% yeast extract, 2% peptone, and 2% sucrose) or on YPS agar (2% agar). Transformants harboring pEasyG4 vectors were selected on media supplemented with 200 µg/mL geneticin (G418), 300 µg/mL hygromycin B, 100 µg/mL nourseothricin, or 250 µg/mL zeocin.^16^ Selection of transformants carrying the *URA3* marker derived from pEasyG4-MX7-URA was performed on synthetic complete medium lacking uracil (SC−Ura). The *ura3Δ* host strain used for these transformations was propagated in YPS supplemented with 50 mg/L uracil.^49^ Transformants generated for *SUC2* deletion were selected on YPD medium (1% yeast extract, 2% peptone, and 2% glucose).

*E. coli* DH5α harboring pEasyCas9 or pEasyG4 plasmids was cultured at 37 °C in LB broth (200 rpm) or on LB agar, supplemented with 100 µg/mL ampicillin for pEasyCas9 or 50 µg/mL chloramphenicol for pEasyG4 plasmids. Yeast and bacterial strains were cryopreserved in 25% (v/v) glycerol at −80 °C.

### pEasyG4 Series Construction

All oligonucleotides used for plasmid construction, genome editing, diagnostic PCR, and sequencing verification are listed in Table S1. The 11 plasmids comprising the pEasyG4 series were engineered from the earlier pEasyG3 architecture^16^ to reduce the lengths of PCR-amplified modules. The p*SNR52* promoter was shortened by 53 bp, the p*TEF* promoter by 81 bp (preserving the upstream activation sequences at −233 and −263 bp), and the t*TEF* terminator by 155 bp. The shortened terminator was subsequently fused to the 32-bp synthetic terminator Tsynth7,^18^ generating a 91-bp chimeric terminator. Additionally, a 74-bp nonfunctional intervening sequence between the promoters was removed, and a minimized yeast 2µ replication origin was adopted.

Vector backbones and selectable marker cassettes were PCR-amplified using Phusion High-Fidelity DNA Polymerase (Thermo Fisher Scientific, Waltham, MA, USA) or Genie Fusion Ultra High-Fidelity DNA Polymerase (AssayGenie, Dublin, Ireland). PCR products were treated with DpnI (New England BioLabs [NEB], Ipswich, MA, USA) to eliminate template plasmid carryover and assembled by in vivo homologous recombination in *E. coli* DH5α.^50^ The pEasyG4-micMX7 series was assembled in *S. cerevisiae*, followed by plasmid recovery in *E. coli* under chloramphenicol selection. These cloning strategies generated four vector configurations: (i) pEasyG4-mic, serving as a PCR template for the 2µ replication module; (ii) the pEasyG4-MX7 series, carrying four antibiotic resistance markers (*nat*, *hph*, *zeo*, and *kan*) and the *URA3* auxotrophic marker amplified from *S. cerevisiae* S288C genomic DNA; (iii) the single-module pEasyG4-micMX7 series, combining the 2µ replication origin with one of four antibiotic resistance markers (*nat*, *hph*, *zeo*, or *kan*); and (iv) the low-copy-number vector pEasyG4-cenMX7-kan, in which the 2µ replication origin was replaced with a genomic CEN/ARS element.

All plasmids used in this study are listed in Table S3. Detailed construction protocols and plasmid maps for the pEasyG4 series are provided in the Supporting Information (Figures S1–S11). The 11 pEasyG4 plasmids have been submitted to Addgene for distribution to the research community (plasmid IDs 265836–265846).

### pEasyG4 gRNA Assembly and Genome Editing

Target-specific 20-nt spacers adjacent to NGG protospacer-adjacent motifs (PAMs) were selected using CRISPOR.^51^ Universal primers gA and gB, which anneal to the gRNA scaffold and p*SNR52* promoter, respectively, were extended at their 5′ ends with sequences corresponding to the target spacer and its reverse complement. For single-gRNA vector assembly, pEasyG4-micMX7 templates were amplified using gA_target/gB_target primer pairs to generate linear amplicons capable of circularization through homologous recombination. PCR products were treated with 10 U of DpnI (NEB) for 1 h at 37 °C to eliminate parental plasmid carryover. Alternatively, DpnI digestion was bypassed by separately amplifying the 2µ replication origin and selectable marker modules using gB_target/P-mic and gA_target/P-mx, respectively. For dual-gRNA vector assembly, pEasyG4-mic and pEasyG4-MX7 templates were amplified using gA1_target/gB2_target and gA2_target/gB1_target primer pairs, respectively. Vectors expressing three or four gRNAs were assembled from PCR amplicons derived from pEasyG4-mic and distinct pEasyG4-MX7 templates, with complementary spacer sequences specifying the junctions between adjacent modules (Figure S12).

PCR reactions (50 µL) contained 5–10 ng of plasmid template, 0.5 µM of each primer, 200 µM dNTPs, and 1 U of Phusion High-Fidelity DNA Polymerase (Thermo Fisher Scientific) or Genie Fusion Ultra High-Fidelity DNA Polymerase (AssayGenie). Thermocycling conditions consisted of an initial denaturation at 98 °C for 30 s, followed by 30 cycles of 98 °C for 10 s, 58 °C for 20 s, and 72 °C for 45–60 s (approximately 30 s/kb), with a final extension at 72 °C for 5 min.

The gRNA assembly strategies, repair donor designs, diagnostic PCR assays, and sequencing verifications for the genomic modifications performed in this study are detailed in Table S2, with corresponding oligonucleotide sequences provided in Table S1. Repair donors were generated using EasyOligo or EasyAssembler/EasyFusion, as described below, or complementary strategies tailored to specific genomic modifications. These included (i) PCR amplification of genomic loci using primers specifying asymmetric homology arms;^6,19,52^ (ii) annealing of two partially overlapping oligonucleotides followed by polymerase-mediated extension;^32^ (iii) the use of pre-cloned plasmid donors propagated in *E. coli*; and (iv) high-fidelity PCR amplification of donor cassettes or genomic fragments using primers carrying 40-bp locus-specific homology arms at their 5′ ends. The latter approach was employed in two-step genome-editing strategies in which an auxiliary gRNA targeting a previously integrated cassette enabled its scarless replacement with a donor carrying the desired nucleotide substitution (Table S2).

Genome-editing experiments were performed in *S. cerevisiae* S288C harboring the Cas9 expression plasmid pEasyCas9 (kanMX).^16^ For experiments involving pEasyG4 vectors carrying the *kan* selectable marker, the kanMX cassette of pEasyCas9 was replaced with a natMX cassette by in vivo homologous recombination, generating pEasyCas9-nat and enabling independent selection of the Cas9 and gRNA expression plasmids. Competent yeast cells were prepared and transformed using the lithium acetate/single-stranded carrier DNA/polyethylene glycol protocol.^53^ Unpurified PCR products were directly co-transformed into yeast using 10–20 µL of each gRNA vector module and 20–40 µL of double-stranded repair donor DNA. Following heat shock at 42 °C for 40 min, cells were harvested, resuspended in sterile water or YPS, and plated onto the appropriate selective medium, as described above. Plates were incubated at 28 °C for 3–4 days until colonies appeared. Candidate transformants were screened by colony PCR using the diagnostic primers listed in Table S2. Biomass from individual colonies was resuspended in 50 µL of sterile water and incubated at 96 °C for 10 min. An aliquot of the crude cell lysate (11.7 µL) was combined with 8.3 µL of PCR master mix in a 20-µL reaction containing 0.5 U of GoTaq DNA Polymerase (Promega, Madison, WI, USA) or Platus Taq DNA Polymerase (Sinapse Inc., Doral, FL, USA).

Gene deletions and cassette integrations were verified by diagnostic PCR using external locus-specific primers, followed by electrophoresis on 1.5–3% (w/v) agarose gels. Targeted nucleotide substitutions were verified by cleaved amplified polymorphic sequence (CAPS) or derived CAPS (dCAPS) assays^38^ and/or ONT sequencing (Table S2; Figures S14–S27). Unless otherwise specified, genome-editing efficiencies were evaluated in three independent transformations, with ten colonies screened per transformation for each experimental condition.

### Multipart DNA Assembly via EasyAssembler and EasyFusion

For EasyAssembler, individual DNA fragments, including promoters, coding sequences, terminators, and genomic homology arms, were PCR-amplified using primers designed to introduce 40-bp terminal overlaps between adjacent fragments. Shorter 20-bp overlaps were also evaluated to assess the effect of overlap length on in vivo assembly efficiency (Figures 2D and 2F). The pEasyG4-micMX7 vector backbone was PCR-amplified using primers based on the universal E1in and E2in primer sequences, extended with homology tails matching the adjacent insert fragments. Alternatively, the vector backbone was generated as two separate PCR modules: the 2µ replication module amplified from pEasyG4-mic using primers P-mic/E2in_tail and the selectable marker module amplified from pEasyG4-MX7, for example, pEasyG4-MX7-nat using primers P-mx/E1in_tail. Unpurified PCR amplicons (10 µL each) were pooled and directly co-transformed into *S. cerevisiae* DBY43. Endogenous homologous recombination between overlapping terminal sequences mediated the assembly and circularization of the multipart DNA constructs. Assembled cassettes were recovered by PCR using the universal outer primers E1ex/E2ex, either directly from transformant colonies or following rapid DNA extraction using the LiAc–SDS method.^54^

EasyFusion was employed for the assembly of composite repair donors and expression cassettes with shorter terminal overlaps (20–26 bp), including the triple-deletion donor targeting *HO*, *ADH5*, and *SUC2*, and the p*TEF1-GFP*-t*TDH1* reporter cassette (Table S3). Individual PCR amplicons were pooled, co-purified on a single silica column using the QIAquick PCR Purification Kit (QIAGEN, Hilden, Germany), and subjected to primerless overlap extension PCR. Thermocycling conditions consisted of an initial denaturation at 95 °C for 3 min, followed by 15–30 cycles of 95 °C for 15 s, 50 °C for 20 s, and 72 °C for 15 s, with a final extension at 72 °C for 1 min. The resulting PCR products were directly co-transformed with the linearized vector backbone into *S. cerevisiae* DBY43 for in vivo assembly and circularization. Transformants were selected on antibiotic-supplemented YPS agar. Correct assemblies were verified by diagnostic PCR using junction-specific internal primers and the universal outer primers E1ex/E2ex (Tables S1 and S3). Both the composite triple-deletion donor and the pTEF1-GFP-tTDH1 donor cassette were recovered by colony PCR, yielding amplicons of 959 bp and 2,077 bp, respectively. The resulting unpurified PCR products were used directly as repair donors in subsequent CRISPR/Cas9 genome-editing experiments.

### EasyOligo-Mediated Genome Editing

For gRNA cassette generation, a central single-stranded oligonucleotide (Oligo C-gRNA) was designed to carry a 20-nt target spacer flanked by 10–15-nt homology tails matching the p*SNR52* promoter and gRNA scaffold, respectively. The 15-nt overlap configuration followed the sequence 5′-GAAAGATAAATGATC-spacer-GTTTTAGAGCTAGAA-3′, whereas the shorter configuration contained 10-nt terminal overlaps (Tables S1 and S2). The resulting central oligonucleotides ranged from 40 to 50 nt in length. The central oligonucleotide was PCR-amplified using universal outer primers P70 and G70. All three oligonucleotides were prepared at a working concentration of 10 µM and combined at a 1:2:2 volumetric ratio (Oligo C-gRNA/P70/G70; e.g., 1.25, 2.5, and 2.5 µL in a 50-µL reaction). Thermocycling conditions consisted of an initial denaturation at 95 °C for 3 min, followed by 30 cycles of 95 °C for 15 s, 48 °C for 15 s, and 72 °C for 10 s, with a final extension at 72 °C for 1 min, yielding a 160-bp double-stranded DNA (dsDNA) amplicon.

Linear pEasyG4 vector backbone fragments were PCR-amplified in bulk using tailless gA/gB primers and the pEasyG4-mic and pEasyG4-MX7-nat, -hph, -zeo, or -kan templates. The resulting backbone amplicons were column-purified (QIAquick, QIAGEN), stored in aliquots at −20 °C, and thawed immediately before transformation.

Similarly, repair donors (oligo-donors) for targeted nucleotide substitutions or gene deletions were designed using three single-stranded oligonucleotides: a central oligonucleotide (Oligo-Mid) carrying the desired genetic alteration and two flanking oligonucleotides (Oligo-L and Oligo-R) providing the chromosomal homology arms. Individual oligonucleotides ranged from 37 to 60 nt in length, typically 50 nt, and were assembled by PCR into 111–159-bp dsDNA repair donors with variable chromosomal homology arm lengths (Tables S1 and S2). PCR assembly was performed under the same thermocycling conditions used for gRNA cassette generation, except that the annealing temperature was 50 °C. Terminal overlaps of 10–15 nt were used for gRNA cassette assembly. For repair donor assembly, 10-nt overlaps with approximately 60% GC content were preferred, although overlaps of up to 20 nt were employed to accommodate sequence-specific GC content and annealing requirements (Tables S1 and S2).

For genome editing, the unpurified gRNA amplicon and repair donor were directly co-transformed into Cas9-expressing *S. cerevisiae* together with approximately 500 ng of linear pEasyG4 vector backbone fragments. Transformants were selected on the appropriate antibiotic-supplemented medium and screened as described above.

### CRISPRi and CRISPRa Assays for Modulation of GFP Expression

To evaluate transcriptional activation and repression of GFP expression, *S. cerevisiae* S288C cells harboring the integrated TEF1-GFP reporter (*hoΔ*::p*TEF1-GFP*-t*TDH1*) were transformed with either the CRISPRa plasmid EC2_10_dCas9_VPR_HC_sgRNA (Addgene ID 163712) or the CRISPRi plasmid EC2_3_dCas9_Mxi1_sgRNA (Addgene ID 163708).^14^ Vectors expressing three gRNAs targeting the p*TEF1* promoter were assembled in vivo by co-transforming equal aliquots (10 µL each) of three overlapping PCR amplicons derived from pEasyG4-MX7-nat, pEasyG4-MX7-hph, and pEasyG4-mic (Table S2). Additional CRISPRi assays were performed in *S. cerevisiae* P2c harboring the integrated HSP12-GFP reporter.^6^ Two dual-gRNA expression vectors targeting distinct sites within the p*HSP12* promoter were assembled analogously from PCR amplicons derived from pEasyG4-mic and pEasyG4-MX7-hph, with transformants selected on hygromycin B-containing medium. For both reporter systems, non-targeting control vectors were assembled using primers gA_SS9/gB_SS9 (Table S2).

For all CRISPRa and CRISPRi assays, five independent transformants per construct were pre-cultured in selective YPS medium to stationary phase. Each transformant was subsequently inoculated into three independent 50-mL Erlenmeyer flasks containing 10 mL of fresh YPS medium at an initial OD₆₀₀ of 0.1. Cultures were grown to stationary phase, and 10,000 events per sample were acquired using an Attune NxT flow cytometer (Thermo Fisher Scientific). GFP fluorescence intensity was quantified as the median of the single-cell fluorescence distribution.^6^ Values for individual transformants were expressed as the mean ± standard deviation (SD) of the three independent cultures. For comparisons between targeting and non-targeting transformants in Figure 4, statistical significance was assessed using two-tailed one-sample Student’s t-tests, comparing the fluorescence values of each experimental transformant with the overall mean fluorescence of the five non-targeting control transformants. For other comparisons, one-way ANOVA followed by Bonferroni’s multiple-comparison tests was used, as appropriate. Statistical analyses were performed using GraphPad Prism version 8.0.1 (GraphPad Software, Boston, MA, USA). Differences were considered statistically significant at p < 0.01.

### Cytidine Base Editing of *URA3* and *GFP*

To enable the use of pGAL-BE3 (Addgene ID 172409) in prototrophic yeast strains, the original *LEU2* selectable marker was replaced with a nourseothricin resistance cassette (*nat*) by in vivo homologous recombination, generating pGAL-BE3-nat in *S. cerevisiae* S288C and DBY43 (Table S3). For CBE targeting *URA3*, a vector expressing four gRNAs targeting distinct sites within or near the *URA3* coding sequence was assembled in vivo in *S. cerevisiae* DBY43 harboring pGAL-BE3-nat. Cells were co-transformed with equal aliquots (10 µL each) of four overlapping PCR amplicons derived from pEasyG4-MX7-kan, pEasyG4-MX7-zeo, pEasyG4-MX7-hph, and pEasyG4-mic (Table S2). For CBE targeting *GFP*, a vector expressing three gRNAs was assembled in vivo in *S. cerevisiae* S288C harboring the integrated GFP reporter (*hoΔ*::p*TEF1-GFP*-t*TDH1*) and pGAL-BE3-nat by co-transforming three overlapping pEasyG4-derived PCR amplicons (10 µL each) (Table S2). For both target loci, non-targeting control vectors were assembled analogously using primers gA_SS9/gB_SS9.

For base editor induction, three independent transformants carrying targeting gRNAs and one non-targeting control transformant were pre-cultured in YPS medium, normalized to equivalent OD₆₀₀ values, and incubated for 44 h in YP medium supplemented with 2% galactose and the appropriate antibiotics to maintain both the base editor and gRNA expression plasmids. Parallel uninduced controls were cultured without galactose under the same antibiotic selection conditions.

To evaluate GFP mutagenesis, post-induction cultures were serially diluted to 10⁻⁶ and plated onto antibiotic-supplemented YPS agar to obtain isolated colonies. After incubation at 30 °C for 2 days, fluorescent and nonfluorescent colonies were visualized using a handheld UV-A light source. All colonies from each plate were collectively harvested, irrespective of their fluorescence phenotype, and pooled for DNA extraction using the rapid LiAc–SDS method.^54^ The GFP-containing genomic region was PCR-amplified using primers HoEf/HoRr_2, yielding a 2,173-bp amplicon for ONT sequencing. For *URA3* mutagenesis assays, spot dilution assays on 5-fluoroorotic acid (5-FOA)-containing medium were performed immediately after the 44-h galactose induction period. Triplicate cultures were adjusted to an OD₆₀₀ of 1.0, serially diluted tenfold to 10⁻⁴, and spotted onto 5-FOA-containing agar alongside uninduced and *ura3Δ* control strains. To characterize base-editing events, the cellular biomass from the 10⁻¹ and 10⁻² dilution spots grown on 5-FOA-containing medium was harvested and pooled for DNA extraction. Biomass from the undiluted URA3 wild-type control spot was similarly harvested to evaluate spontaneous background mutations. The targeted *URA3* genomic region was PCR-amplified using primers CheckURA3_f/CheckURA3_r, yielding a 1,147-bp amplicon for ONT sequencing.

The GFP- and *URA3*-containing amplicons were quantified using a Qubit fluorometer (Thermo Fisher Scientific), barcoded using the Rapid Barcoding Kit 96 V14 (SQK-RBK114.96), and sequenced on a MinION Mk1B using a FLO-MIN114 (R10.4.1) flow cell (Oxford Nanopore Technologies, Oxford, UK). Quality-filtered basecalled reads (Q ≥ 10) were mapped to the corresponding wild-type reference sequences using the Map Reads to Reference tool in CLC Genomics Workbench 8.2 (QIAGEN), with minimum length and similarity fractions of 0.8. Sequence variants and their frequencies were determined in CLC Genomics Workbench using a ploidy setting of 1, a minimum coverage of 50×, and a minimum variant frequency of 5%. Canonical C-to-T transitions, noncanonical nucleotide substitutions, and indels were characterized across the targeted regions (Tables S4 and S5). Raw sequencing data have been deposited in the NCBI Sequence Read Archive (SRA) under BioProject accession PRJNA1579031.

### Pooled Growth Competition Assays

Pooled growth competition assays were performed using 31 engineered *S. cerevisiae* S288C lineages carrying targeted genetic alterations and four non-targeting control lineages (Tables S2 and S6). All strains harbored pEasyCas9 and the corresponding in vivo-assembled dual-gRNA pEasyG4 vectors.

Strains were individually pre-cultured to stationary phase in YPS medium supplemented with nourseothricin. Cell concentrations were determined using an Attune NxT flow cytometer, and equivalent numbers of cells from each lineage were combined to establish the initial pooled population (T0). An aliquot of this population was immediately harvested for baseline DNA extraction using the phenol–chloroform method, as previously described.^3^ Aliquots (50 µL) of the initial pooled population were inoculated in triplicate into 125-mL Erlenmeyer flasks containing 50 mL of medium under four growth conditions: standard YPS medium containing 2% sucrose (control), YPS supplemented with 3 g/L acetic acid, YPS supplemented with 0.4 g/L furfural, and medium containing 30% (v/v) sugarcane lignocellulosic hydrolysate (LCH; pH 5.5), produced by dilute acid pretreatment at LNBR/CNPEM.^3^ Competition cultures were incubated at 28 °C with orbital shaking at 120 rpm until stationary phase. Aliquots (50 µL) of each culture were subsequently transferred into fresh medium under identical growth conditions for a second passage. Both growth passages were conducted under nourseothricin and G418 selection to maintain the pEasyG4 and pEasyCas9 plasmids, respectively. Following the second passage (P2), total cellular DNA was extracted using the phenol–chloroform method.

The plasmid region encompassing the gRNA spacer was PCR-amplified using primers ProSNR52f and E1rev, with 120 ng of total cellular DNA as template, yielding a 250-bp amplicon. Thermocycling conditions consisted of an initial denaturation at 95 °C for 3 min, followed by 20 cycles of 95 °C for 20 s, 55 °C for 30 s, and 72 °C for 15 s, with a final extension at 72 °C for 5 min. Sequencing libraries were prepared from the purified PCR products using the Rapid Barcoding Kit 96 V14 (SQK-RBK114.96), according to the manufacturer’s instructions, and sequenced on a MinION Mk1B platform using a FLO-MIN114 (R10.4.1) flow cell. Raw sequencing data from the initial (T0) and post-competition (P2) populations have been deposited in the NCBI Sequence Read Archive (SRA) under BioProject accession PRJNA1579031.

### gRNA Counting and Differential Abundance Analysis

The relative abundances of the 35 gRNAs included in the pooled competition assays were determined by matching their 20-nt spacer sequences (Table S7) to quality-filtered Nanopore FASTQ reads (Q ≥ 10). Spacer sequences were searched in both orientations, prioritizing exact matches, followed by matches allowing edit distances of one or two nucleotides, including substitutions, insertions, and deletions. Reads were assigned to a gRNA only when a unique best match was identified; ambiguously assigned reads were excluded from the analysis. The presence of flanking sequences was assessed for quality control.

Read counts were normalized to counts per million (CPM), using the total number of reads uniquely assigned to the 35 gRNAs within each sample as the denominator (Table S7). The three independently amplified PCR products from the initial pooled population (T0) were treated as technical replicates, and the mean CPM of each gRNA across these replicates was used as a common baseline for differential abundance analysis. For each biological replicate at P2, the log₂ fold change (log₂FC) in gRNA abundance relative to T0 was calculated as: log₂FC = log₂[(CPMₚ₂ + 1)/(mean CPMₜ₀ + 1)] where CPMₚ₂ represents the normalized gRNA abundance in an individual P2 replicate and mean CPMₜ₀ represents the mean normalized abundance across the three T0 technical replicates. A pseudocount of 1 CPM was added to avoid division by zero and undefined logarithmic values.

For each gRNA under each growth condition, the mean and SD of the three biological replicate log₂FC values were calculated. A two-sided one-sample Student’s t-test was used to evaluate whether the mean log₂FC differed significantly from zero. The resulting p-values were adjusted separately for each growth condition across the 35 gRNAs using the Benjamini–Hochberg procedure.^55^ When the three biological replicate log₂FC values exhibited zero variance, the statistical test was considered non-estimable, and the corresponding p-value and false discovery rate (FDR) were reported as missing values. For multiple-testing correction only, a p-value of 1 was assigned internally to these cases as a conservative placeholder. Lineages were classified as significantly enriched when mean log₂FC > 1 and FDR ≤ 0.05, and significantly depleted when mean log₂FC < −1 and FDR ≤ 0.05. All remaining lineages were classified as not meeting the enrichment or depletion criteria. Differential abundance estimates and statistical results are provided in Table S8. The scripts used for gRNA counting and differential abundance analysis are archived on Zenodo (https://doi.org/10.5281/zenodo.25240604).

## Supporting Information

Detailed plasmid construction procedures and maps, supplementary experimental schemes, and genome-editing validation results (Figures S1–S27; DOCX).

Oligonucleotide sequences (Table S1); genome-editing strategies and diagnostic assays (Table S2); plasmids (Table S3); cytidine base-editing variants at *URA3* and *GFP* (Tables S4 and S5); engineered and control yeast lineages (Table S6); gRNA spacer counts and normalized abundances (Table S7); and differential abundance analysis (Table S8) (XLSX).

## Author Contributions

J.G. conceived and supervised the study, acquired funding, designed experiments, performed bioinformatic analyses, and wrote the manuscript. J.A.B. designed and led the experimental work, interpreted the data, performed genomic and bioinformatic analyses, and wrote the manuscript. A.P.J. acquired funding and contributed to experimental design and statistical analyses. L.S.d.B. performed the cytidine base-editing experiments. S.F.D.d.S. implemented the EasyOligo method and assisted with additional genome-editing experiments. All authors read and approved the final manuscript.

## Acknowledgments

This work was supported by the São Paulo Research Foundation (FAPESP) through grants 2023/04162-7 (J.G.), 2017/24453-5 (A.P.J.), and 2025/06049-9 (J.A.B.), and by the Brazilian National Council for Scientific and Technological Development (CNPq) through grant 404603/2023-8.

The authors used ChatGPT (OpenAI) and Gemini Notebook (Google) during manuscript preparation to assist with English language editing, manuscript organization, literature searches and reference formatting. All AI-generated suggestions were critically reviewed by the authors, who take full responsibility for the final content.

## Data Availability

Sequencing data from cytidine base editing and pooled growth competition experiments are available in the NCBI Sequence Read Archive (SRA) under BioProject accession number PRJNA1579031. The processed data are provided in the Supporting Tables.

All 11 plasmids of the pEasyG4 series have been submitted to Addgene for distribution to the research community (plasmid IDs 265836–265846).

The scripts used for gRNA counting, CPM normalization, log₂ fold change calculation, FDR estimation, and volcano plot generation are available on GitHub and archived on Zenodo (https://doi.org/10.5281/zenodo.25240604).

## REFERENCES

(1) Wei, J.; Li, Y. CRISPR-based gene editing technology and its application in microbial engineering. Eng. Microbiol. 2023, 3 (4), 100101. DOI: 10.1016/j.engmic.2023.100101.

(2) Baptista, S. L.; Costa, C. E.; Cunha, J. T.; Soares, P. O.; Domingues, L. Metabolic engineering of *Saccharomyces cerevisiae* for the production of top value chemicals from biorefinery carbohydrates. Biotechnol. Adv. 2021, 47, 107697. DOI: 10.1016/j.biotechadv.2021.107697.

(3) de Bem, L. S.; Barreto, J. A.; de Souza, D. T.; Jordan, D. O.; de Souza, S. F. D.; Marin, D. C.; da Silva, J. J.; Brienzo, M.; dos Santos, L. V.; Rabelo, S. C.; Margarido, G. A.; Gross, J.; Jacobus, A. P. QTL mapping, breeding, and debugging *Saccharomyces cerevisiae* strains through Reiterated Mass Selection and backcrosSing (ReMaSSing). Biotechnol. Biofuels Bioprod. 2026, 19, 29. DOI: 10.1186/s13068-026-02748-4.

(4) Jacobus, A. P.; Stephens, T. G.; Youssef, P.; González-Pech, R.; Ciccotosto-Camp, M. M.; Dougan, K. E.; Chen, Y.; Basso, L. C.; Frazzon, J.; Chan, C. X.; Gross, J. Comparative genomics supports that Brazilian bioethanol *Saccharomyces cerevisiae* comprise a unified group of domesticated strains related to cachaça spirit yeasts. Front. Microbiol. 2021, 12, 644089. DOI: 10.3389/fmicb.2021.644089.

(5) Jacobus, A. P.; Gross, J.; Evans, J. H.; Ceccato-Antonini, S. R.; Gombert, A. K. *Saccharomyces cerevisiae* strains used industrially for bioethanol production. Essays Biochem. 2021, 65 (2), 147–161. DOI: 10.1042/EBC20200160.

(6) Jacobus, A. P.; Cavassana, S. D.; de Oliveira, I. I.; Barreto, J. A.; Rohwedder, E.; Frazzon, J.; Basso, T. P.; Basso, L. C.; Gross, J. Optimal trade-off between boosted tolerance and growth fitness during adaptive evolution of yeast to ethanol shocks. Biotechnol. Biofuels Bioprod. 2024, 17, 63. DOI: 10.1186/s13068-024-02503-7.

(7) Menegon, Y. A.; Gross, J.; Jacobus, A. P. How adaptive laboratory evolution can boost yeast tolerance to lignocellulosic hydrolyses. Curr. Genet. 2022, 68 (3–4), 319–342. DOI: 10.1007/s00294-022-01237-z.

(8) Stovicek, V.; Holkenbrink, C.; Borodina, I. CRISPR/Cas system for yeast genome engineering: advances and applications. FEMS Yeast Res. 2017, 17 (5), fox030. DOI: 10.1093/femsyr/fox030.

(9) DiCarlo, J. E.; Norville, J. E.; Mali, P.; Rios, X.; Aach, J.; Church, G. M. Genome engineering in *Saccharomyces cerevisiae* using CRISPR-Cas systems. Nucleic Acids Res. 2013, 41 (7), 4336–4343. DOI: 10.1093/nar/gkt135.

(10) Meng, J.; Qiu, Y.; Shi, S. CRISPR/Cas9 systems for the development of *Saccharomyces cerevisiae* cell factories. Front. Bioeng. Biotechnol. 2020, 8, 594347. DOI: 10.3389/fbioe.2020.594347.

(11) Antony, J. S.; Hinz, J. M.; Wyrick, J. J. Tips, tricks, and potential pitfalls of CRISPR genome editing in *Saccharomyces cerevisiae*. Front. Bioeng. Biotechnol. 2022, 10, 924914. DOI: 10.3389/fbioe.2022.924914.

(12) Liang, Y.; Gao, S.; Qi, X.; Valentovich, L. N.; An, Y. Progress in gene editing and metabolic regulation of *Saccharomyces cerevisiae* with CRISPR/Cas9 tools. ACS Synth. Biol. 2024, 13 (2), 428–448. DOI: 10.1021/acssynbio.3c00685.

(13) Wu, X.; Wan, X.; Yu, H.; Liu, H. Recent advances in CRISPR-Cas system for *Saccharomyces cerevisiae* engineering. Biotechnol. Adv. 2025, 81, 108557. DOI: 10.1016/j.biotechadv.2025.108557.

(14) Cámara, E.; Lenitz, I.; Nygård, Y. A CRISPR activation and interference toolkit for industrial *Saccharomyces cerevisiae* strain KE6-12. Sci. Rep. 2020, 10, 14605. DOI: 10.1038/s41598-020-71648-w.

(15) Schubert, O. T.; Bloom, J. S.; Sadhu, M. J.; Kruglyak, L. Genome-wide base editor screen identifies regulators of protein abundance in yeast. eLife 2022, 11, e79525. DOI: 10.7554/eLife.79525.

(16) Jacobus, A. P.; Barreto, J. A.; de Bem, L. S.; Menegon, Y. A.; Fier, Í.; Bueno, J. G. R.; dos Santos, L. V.; Gross, J. EasyGuide plasmids support in vivo assembly of gRNAs for CRISPR/Cas9 applications in *Saccharomyces cerevisiae*. ACS Synth. Biol. 2022, 11 (11), 3886–3891. DOI: 10.1021/acssynbio.2c00348.

(17) Wach, A.; Brachat, A.; Pöhlmann, R.; Philippsen, P. New heterologous modules for classical or PCR-based gene disruptions in *Saccharomyces cerevisiae*. Yeast 1994, 10 (13), 1793–1808. DOI: 10.1002/yea.320101310.

(18) Curran, K. A.; Morse, N. J.; Markham, K. A.; Wagman, A. M.; Gupta, A.; Alper, H. S. Short synthetic terminators for improved heterologous gene expression in yeast. ACS Synth. Biol. 2015, 4 (7), 824–832. DOI: 10.1021/sb5003357.

(19) Barreto, J. A.; Lacôrte e Silva, M. V. M.; Marin, D. C.; Brienzo, M.; Jacobus, A. P.; Contiero, J.; Gross, J. Engineering adaptive alleles for Escherichia coli growth on sucrose using the EasyGuide CRISPR system. J. Biotechnol. 2025, 403, 126–139. DOI: 10.1016/j.jbiotec.2025.04.016.

(20) Brezgin, S.; Kostyusheva, A.; Kostyushev, D.; Chulanov, V. Dead Cas systems: types, principles, and applications. Int. J. Mol. Sci. 2019, 20 (23), 6041. DOI: 10.3390/ijms20236041.

(21) Gilbert, L. A.; Larson, M. H.; Morsut, L.; Liu, Z.; Brar, G. A.; Torres, S. E.; Stern-Ginossar, N.; Brandman, O.; Whitehead, E. H.; Doudna, J. A.; Lim, W. A.; Weissman, J. S.; Qi, L. S. CRISPR-mediated modular RNA-guided regulation of transcription in eukaryotes. Cell 2013, 154 (2), 442–451. DOI: 10.1016/j.cell.2013.06.044.

(22) Qi, L. S.; Larson, M. H.; Gilbert, L. A.; Doudna, J. A.; Weissman, J. S.; Arkin, A. P.; Lim, W. A. Repurposing CRISPR as an RNA-guided platform for sequence-specific control of gene expression. Cell 2013, 152 (5), 1173–1183. DOI: 10.1016/j.cell.2013.02.022.

(23) Chavez, A.; Scheiman, J.; Vora, S.; Pruitt, B. W.; Tuttle, M.; Iyer, E. P. R.; Lin, S.; Kiani, S.; Guzman, C. D.; Wiegand, D. J.; Ter-Ovanesyan, D.; Braff, J. L.; Davidsohn, N.; Housden, B. E.; Perrimon, N.; Weiss, R.; Aach, J.; Collins, J. J.; Church, G. M. Highly efficient Cas9-mediated transcriptional programming. Nat. Methods 2015, 12 (4), 326–328. DOI: 10.1038/nmeth.3312.

(24) Munshi, R.; Kandl, K. A.; Carr-Schmid, A.; Whitacre, J. L.; Adams, A. E.; Kinzy, T. G. Overexpression of translation elongation factor 1A affects the organization and function of the actin cytoskeleton in yeast. Genetics 2001, 157 (4), 1425–1436. DOI: 10.1093/genetics/157.4.1425.

(25) Smith, J. D.; Suresh, S.; Schlecht, U.; Wu, M.; Wagih, O.; Peltz, G.; Davis, R. W.; Steinmetz, L. M.; Parts, L.; St Onge, R. P. Quantitative CRISPR interference screens in yeast identify chemical-genetic interactions and new rules for guide RNA design. Genome Biol. 2016, 17, 45. DOI: 10.1186/s13059-016-0900-9.

(26) Satomura, A.; Nishioka, R.; Mori, H.; Sato, K.; Kuroda, K.; Ueda, M. Precise genome-wide base editing by the CRISPR nickase system in yeast. Sci. Rep. 2017, 7, 2095. DOI: 10.1038/s41598-017-02013-7.

(27) Boeke, J. D.; Lacroute, F.; Fink, G. R. A positive selection for mutants lacking orotidine-5’-phosphate decarboxylase activity in yeast: 5-fluoro-orotic acid resistance. Mol. Gen. Genet. 1984, 197 (2), 345–346. DOI: 10.1007/BF00330984.

(28) Komor, A. C.; Zhao, K. T.; Packer, M. S.; Gaudelli, N. M.; Waterbury, A. L.; Koblan, L. W.; Kim, Y. B.; Badran, A. H.; Liu, D. R. Improved base excision repair inhibition and bacteriophage Mu Gam protein yields C:G-to-T:A base editors with higher efficiency and product purity. Sci. Adv. 2017, 3 (8), eaao4774. DOI: 10.1126/sciadv.aao4774.

(29) Wang, L.; Xue, W.; Yan, L.; Li, X.; Wei, J.; Chen, M.; Wu, J.; Yang, B.; Yang, L.; Chen, J. Enhanced base editing by co-expression of free uracil DNA glycosylase inhibitor. Cell Res. 2017, 27 (10), 1289–1292. DOI: 10.1038/cr.2017.111.

(30) Jiang, G.; Wang, J.; Zhao, D.; Chen, X.; Pu, S.; Zhang, C.; Li, J.; Li, Y.; Yang, J.; Li, S.; Liao, X.; Ma, H.; Ma, Y.; Zhou, Z.; Bi, C.; Zhang, X. Molecular mechanism of the cytosine CRISPR base editing process and the roles of translesion DNA polymerases. ACS Synth. Biol. 2021, 10 (12), 3353–3358. DOI: 10.1021/acssynbio.1c00293.

(31) Horwitz, A. A.; Walter, J. M.; Schubert, M. G.; Kung, S. H.; Hawkins, K.; Platt, D. M.; Hernday, A. D.; Mahatdejkul-Meadows, T.; Szeto, W.; Chandran, S. S.; Newman, J. D. Efficient multiplexed integration of synergistic alleles and metabolic pathways in yeasts via CRISPR-Cas. Cell Syst. 2015, 1 (1), 88–96. DOI: 10.1016/j.cels.2015.02.001.

(32) Mans, R.; van Rossum, H. M.; Wijsman, M.; Backx, A.; Kuijpers, N. G.; van den Broek, M.; Daran-Lapujade, P.; Pronk, J. T.; van Maris, A. J.; Daran, J. M. CRISPR/Cas9: a molecular Swiss army knife for simultaneous introduction of multiple genetic modifications in *Saccharomyces cerevisiae*. FEMS Yeast Res. 2015, 15 (2), fov004. DOI: 10.1093/femsyr/fov004.

(33) Generoso, W. C.; Gottardi, M.; Oreb, M.; Boles, E. Simplified CRISPR-Cas genome editing for *Saccharomyces cerevisiae*. J. Microbiol. Methods 2016, 127, 203–205. DOI: 10.1016/j.mimet.2016.06.020.

(34) Reider Apel, A.; d’Espaux, L.; Wehrs, M.; Sachs, D.; Li, R. A.; Tong, G. J.; Garber, M.; Nnadi, O.; Zhuang, W.; Hillson, N. J.; Keasling, J. D.; Mukhopadhyay, A. A Cas9-based toolkit to program gene expression in *Saccharomyces cerevisiae*. Nucleic Acids Res. 2017, 45 (1), 496–508. DOI: 10.1093/nar/gkw1023.

(35) Degreif, D.; Kremenovic, M.; Geiger, T.; Bertl, A. Preloading budding yeast with all-in-one CRISPR/Cas9 vectors for easy and high-efficient genome editing. J. Biol. Methods 2018, 5 (3), e98. DOI: 10.14440/jbm.2018.254.

(36) Li, Z. H.; Meng, H.; Ma, B.; Tao, X.; Liu, M.; Wang, F. Q.; Wei, D. Z. Immediate, multiplexed and sequential genome engineering facilitated by CRISPR/Cas9 in *Saccharomyces cerevisiae*. J. Ind. Microbiol. Biotechnol. 2020, 47 (1), 83–96. DOI: 10.1007/s10295-019-02251-w.

(37) Randazzo, P.; Bennis, N. X.; Daran, J. M.; Daran-Lapujade, P. gEL DNA: a cloning- and polymerase chain reaction-free method for CRISPR-based multiplexed genome editing. CRISPR J. 2021, 4 (6), 896–913. DOI: 10.1089/crispr.2020.0028.

(38) de Bem, L. S.; Gross, J.; Jacobus, A. P. The EasyCAPS web tool enables restriction enzyme genotyping and donor DNA design for CRISPR/Cas9 genome editing. Discov. Genet. Evol. 2026, 72, 7. DOI: 10.1007/s00294-026-01341-4.

(39) Doman, J. L.; Raguram, A.; Newby, G. A.; Liu, D. R. Evaluation and minimization of Cas9-independent off-target DNA editing by cytosine base editors. Nat. Biotechnol. 2020, 38 (5), 620–628. DOI: 10.1038/s41587-020-0414-6.

(40) Ma, M.; Liu, Z. L. Comparative transcriptome profiling analyses during the lag phase uncover YAP1, PDR1, PDR3, RPN4, and HSF1 as key regulatory genes in genomic adaptation to the lignocellulose derived inhibitor HMF for Saccharomyces cerevisiae. BMC Genomics 2010, 11, 660. DOI: 10.1186/1471-2164-11-660.

(41) Yamada, R.; Kumata, Y.; Mitsui, R.; Matsumoto, T.; Ogino, H. Improvement of lactic acid tolerance by cocktail δ-integration strategy and identification of the transcription factor PDR3 responsible for lactic acid tolerance in yeast Saccharomyces cerevisiae. World J. Microbiol. Biotechnol. 2021, 37 (2), 19. DOI: 10.1007/s11274-020-02977-1.

(42) Voordeckers, K.; Kominek, J.; Das, A.; Espinosa-Cantú, A.; De Maeyer, D.; Arslan, A.; Van Pee, M.; van der Zande, E.; Meert, W.; Yang, Y.; Zhu, B.; Marchal, K.; Verstrepen, K. J. Adaptation to high ethanol reveals complex evolutionary pathways. PLoS Genet. 2015, 11 (11), e1005635. DOI: 10.1371/journal.pgen.1005635.

(43) Xia, Y.-P.; Wang, X.-Y.; Yang, B.-X.; Xie, C.-Y.; Tang, Y.-Q. Response mechanisms of xylitol-producing Saccharomyces cerevisiae strains to acetic acid and furfural and the role of SPI1, CTT1, and CLB1 in tolerance. Microb. Cell Fact. 2026, 25, 114. DOI: 10.1186/s12934-026-02987-y.

(44) Gaisne, M.; Bécam, A. M.; Verdière, J.; Herbert, C. J. A ‘natural’ mutation in *Saccharomyces cerevisiae* strains derived from S288c affects the complex regulatory gene HAP1 (CYP1). Curr. Genet. 1999, 36 (4), 195–200. DOI: 10.1007/s002940050490.

(45) Guerreiro, J. F.; Mira, N. P.; Santos, A. X. S.; Riezman, H.; Sá-Correia, I. Membrane phosphoproteomics of yeast early response to acetic acid: role of Hrk1 kinase and lipid biosynthetic pathways, in particular sphingolipids. Front. Microbiol. 2017, 8, 1302. DOI: 10.3389/fmicb.2017.01302.

(46) Chen, Y.; Stabryla, L.; Wei, N. Improved acetic acid resistance in *Saccharomyces cerevisiae* by overexpression of the *WHI2* gene identified through inverse metabolic engineering. Appl. Environ. Microbiol. 2016, 82 (7), 2156–2166. DOI: 10.1128/AEM.03718-15.

(47) Chen, X.; Wang, G.; Zhang, Y.; Dayhoff-Brannigan, M.; Diny, N. L.; Zhao, M.; He, G.; Sing, C. N.; Metz, K. A.; Stolp, Z. D.; Aouacheria, A.; Cheng, W.-C.; Hardwick, J. M.; Teng, X. Whi2 is a conserved negative regulator of TORC1 in response to low amino acids. PLoS Genet. 2018, 14 (8), e1007592. DOI: 10.1371/journal.pgen.1007592.

(48) Bao, Z.; HamediRad, M.; Xue, P.; Xiao, H.; Tasan, I.; Chao, R.; Liang, J.; Zhao, H. Genome-scale engineering of *Saccharomyces cerevisiae* with single-nucleotide precision. Nat. Biotechnol. 2018, 36 (6), 505–508. DOI: 10.1038/nbt.4132.

(49) Brachmann, C. B.; Davies, A.; Cost, G. J.; Caputo, E.; Li, J.; Hieter, P.; Boeke, J. D. Designer deletion strains derived from *Saccharomyces cerevisiae* S288C: a useful set of strains and plasmids for PCR-mediated gene disruption and other applications. Yeast 1998, 14 (2), 115–132. DOI: 10.1002/(SICI)1097-0061(19980130)14:2<115::AID-YEA204>3.0.CO;2-2.

(50) Jacobus, A. P.; Gross, J. Optimal cloning of PCR fragments by homologous recombination in *Escherichia coli*. PLoS One 2015, 10 (3), e0119221. DOI: 10.1371/journal.pone.0119221.

(51) Concordet, J.-P.; Haeussler, M. CRISPOR: intuitive guide selection for CRISPR/Cas9 genome editing experiments and screens. Nucleic Acids Res. 2018, 46 (W1), W242–W245. DOI: 10.1093/nar/gky354.

(52) Shukal, S.; Lim, X. H.; Zhang, C.; Chen, X. Metabolic engineering of *Escherichia coli* BL21 strain using simplified CRISPR-Cas9 and asymmetric homology arms recombineering. Microb. Cell Fact. 2022, 21, 19. DOI: 10.1186/s12934-022-01746-z.

(53) Gietz, R. D.; Woods, R. A. Transformation of yeast by lithium acetate/single-stranded carrier DNA/polyethylene glycol method. Methods Enzymol. 2002, 350, 87–96. DOI: 10.1016/S0076-6879(02)50957-5.

(54) Lõoke, M.; Kristjuhan, K.; Kristjuhan, A. Extraction of genomic DNA from yeasts for PCR-based applications. BioTechniques 2011, 50 (5), 325–328. DOI: 10.2144/000113672.

(55) Benjamini, Y.; Hochberg, Y. Controlling the false discovery rate: a practical and powerful approach to multiple testing. J. R. Stat. Soc. Ser. B Methodol. 1995, 57 (1), 289–300. DOI: 10.1111/j.2517-6161.1995.tb02031.x.

