## Supplemental Text and Figures S1-S27 for "EasyGuide 4: A Multimodal CRISPR System for *Saccharomyces cerevisiae* via In Vivo gRNA and Donor Assembly"

***Corresponding author: jeferson.gross@unesp.br**


### pEasyG4 Series Construction

The pEasyG4 plasmid series was engineered from the previously established EasyGuide plasmid architecture.[1] Standard molecular cloning procedures, including restriction enzyme digestion, agarose gel electrophoresis, and plasmid DNA manipulation, were based on established protocols.[2] All oligonucleotides were synthesized by Exxtend Biotecnologia (Paulínia, SP, Brazil). Vector backbones and selectable marker cassettes were PCR-amplified using Phusion High-Fidelity DNA Polymerase (Thermo Fisher Scientific, Waltham, MA, USA) or Genie Fusion Ultra High-Fidelity DNA Polymerase (AssayGenie, Dublin, Ireland). Restriction enzymes were obtained from New England BioLabs (NEB, Ipswich, MA, USA). Oligonucleotide sequences and plasmids used for vector construction are listed in Tables S1 and S3, respectively.

Chemically competent *Escherichia coli* DH5α cells were prepared using the rubidium chloride method described by Hanahan,[3] and heat-shock transformations were performed according to standard procedures.[2] In vivo plasmid assembly in *E. coli* through homologous recombination of overlapping PCR fragments was performed as previously described by Jacobus and Gross.[4] Yeast transformations were performed using the lithium acetate/single-stranded carrier DNA/polyethylene glycol (LiAc/ssDNA/PEG) method described by Gietz and Woods.[5] Electrocompetent *E. coli* DH5α cells were prepared according to Lessard.[6] Electroporation was performed based on the method described by Dower et al.,[7] using a MicroPulser electroporator (Bio-Rad, Hercules, CA, USA). Cells were washed and resuspended in 10% glycerol and electroporated in 0.2-cm-gap cuvettes at 2.5 kV with a pulse duration of approximately 5 ms. Following electroporation, cells were recovered in 1 mL of LB medium at 37 °C for 1 h before plating on selective medium.

To construct pEasyG4-mic, two overlapping PCR fragments (2,551 bp with primers gRNA_mic/SNR_Mic and 1,405 bp with primers Mic_SUP4/Mic_SNR) were amplified from pEasyG3-mic. Following digestion with 10 U of DpnI (NEB) for 1 h at 37 °C to eliminate template DNA, the amplicons were co-transformed by heat shock into competent *E. coli* DH5α cells for in vivo plasmid assembly.[4] Transformants selected on chloramphenicol-containing medium were screened by colony PCR using primers gB/2micron3_r (yielding 732 bp for pEasyG4-mic vs. 785 bp for pEasyG3-mic), and purified plasmids were verified using primers gA/gB (1,685 bp for pEasyG4-mic vs. 1,848 bp for pEasyG3-mic).

To construct the plasmids carrying distinct selectable markers, the intermediate vector pEasyG4-zeo was first assembled. Two overlapping DNA fragments were PCR-amplified: a 2,571-bp fragment from pEasyG3-mic using primers SNR_MX/gRNA_T7 and a 690-bp fragment from pEasyG3-zeo using primers BleT7/prMX_SNR. Following DpnI digestion to eliminate template DNA, the amplicons were co-transformed into competent *E. coli* DH5α cells for in vivo plasmid assembly. Transformants selected on chloramphenicol-containing medium were screened by colony PCR using primers gB/ProMX10r, yielding a diagnostic amplicon of 469 bp.

Following validation of pEasyG4-zeo, the shortened terminator of the MX selection cassette[8] was fused to the synthetic terminator Tsynth7[9] to generate the MX7 selection cassette. To this end, pEasyG4-zeo was digested with SalI (NEB), purified from an agarose gel using the QIAquick Gel Extraction Kit (QIAGEN, Hilden, Germany), and PCR-amplified using primers SNR_MX/gRNA_T7 (yielding a 2,568-bp backbone fragment), followed by DpnI (NEB) treatment to eliminate template DNA. In parallel, the promoter and coding regions of the respective resistance markers were amplified using primers tMX_syt7/prMX_SNR from pEasyG3-nat, pEasyG3-hph, pEasyG3-zeo, and pEasyCas9 (yielding amplicons of 941 bp, 1,397 bp, 749 bp, and 1,149 bp, respectively).

The backbone amplicon was co-transformed individually with each resistance cassette into competent *E. coli* DH5α cells for in vivo plasmid assembly, generating four vectors: pEasyG4-MX7-nat, pEasyG4-MX7-hph, pEasyG4-MX7-zeo, and pEasyG4-MX7-kan. Transformants selected on chloramphenicol-containing medium were screened by colony PCR using construct-specific primer pairs: gA/NAT2_for (219 bp for pEasyG4-MX7-nat), gA/Hph2_for (259 bp for pEasyG4-MX7-hph), gA/Zeo2_for (238 bp for pEasyG4-MX7-zeo), and gA/Kan5_for (253 bp for pEasyG4-MX7-kan), as well as the universal primer pair ProUAS2_r/gB (242 bp for all constructs).

To construct the pEasyG4-micMX7 vector series, the 2µ replication origin and *SNR52* promoter were PCR-amplified from pEasyG4-mic using primers P-mic/gB (1,611 bp). The backbone fragment containing the *E. coli* replication origin, chloramphenicol resistance marker, and gRNA scaffold was amplified from SalI-digested pEasyG4-zeo using primers SNR_MX/gRNA_T7 (2,568 bp). The individual selectable marker cassettes were amplified using primers tMX_syt7/P-mx from pEasyG4-MX7-nat (957 bp), pEasyG4-MX7-hph (1,413 bp), pEasyG4-MX7-zeo (765 bp), and pEasyG4-MX7-kan (1,165 bp). The resulting amplicons were co-transformed into *S. cerevisiae* cells for in vivo plasmid assembly via endogenous homologous recombination,[1] and transformants were selected on medium containing the appropriate antibiotic. Positive colonies were screened by PCR using construct-specific primer pairs: gA/NAT2_for (219 bp for pEasyG4-micMX7-nat), gA/Hph2_for (259 bp for pEasyG4-micMX7-hph), gA/Zeo2_for (238 bp for pEasyG4-micMX7-zeo), and gA/Kan5_for (253 bp for pEasyG4-micMX7-kan), alongside the universal primer pair 2mic_r2/ProMX10r (360 bp for all constructs). Following PCR confirmation, transformants were cultured under selection. Yeast cells were mechanically disrupted with zirconia beads using a BeadBeater homogenizer (BioSpec Products, Bartlesville, OK, USA), and plasmid DNA was subsequently extracted using the QIAprep Spin Miniprep Kit (QIAGEN, Hilden, Germany). Assembled vectors were subsequently recovered by electroporation into competent *E. coli* DH5α cells as described above, followed by selection on chloramphenicol-containing medium.

To construct pEasyG4-MX7-URA, the vector backbone was PCR-amplified from pEasyG4-MX7-nat using primers MXproFull_f/MXterFull_R (2,887 bp) and digested with DpnI to eliminate template DNA. Concurrently, the *URA3* coding region was PCR-amplified from *S. cerevisiae* S288C genomic DNA using primers URA3cds_f/URA3cds_r (852 bp). These two overlapping DNA fragments were co-transformed into competent *E. coli* DH5α cells for plasmid assembly via in vivo homologous recombination.[4] Transformant colonies were screened by PCR using primer pairs UraInt_r/PromMX2-f and gA/gB, yielding diagnostic amplicons of 620 bp and 1,473 bp, respectively.

To construct pEasyG4-cenMX7-kan, two overlapping DNA fragments were PCR-amplified. The vector backbone was amplified from pEasyG4-micMX7-kan using primers ProUAS2_f/SNR_Mic (3,708 bp) and digested with DpnI to eliminate template DNA. The second fragment, carrying the CEN/ARS replication element, was PCR-amplified from *S. cerevisiae* S288C genomic DNA using primers MXCEN/CEN_SNR (594 bp). The two amplicons were co-transformed into competent *E. coli* DH5α cells for in vivo plasmid assembly. Transformants were verified by colony PCR using primer pairs ProMX10r/CENcheck_r (397 bp) and CENcheck_f/gB (409 bp).

### References


(1) Jacobus, A. P.; Barreto, J. A.; de Bem, L. S.; Menegon, Y. A.; Fier, Í.; Bueno, J. G. R.; dos Santos, L. V.; Gross, J. EasyGuide Plasmids Support in Vivo Assembly of gRNAs for CRISPR/Cas9 Applications in *Saccharomyces cerevisiae*. ACS Synth. Biol. 2022, 11 (11), 3886–3891. DOI: 10.1021/acssynbio.2c00348.

(2) Maniatis, T.; Fritsch, E. F.; Sambrook, J. Molecular Cloning: A Laboratory Manual; Cold Spring Harbor Laboratory: Cold Spring Harbor, NY, 1982.

(3) Hanahan, D. Studies on Transformation of *Escherichia coli* with Plasmids. J. Mol. Biol. 1983, 166 (4), 557–580. DOI: 10.1016/S0022-2836(83)80284-8.

(4) Jacobus, A. P.; Gross, J. Optimal Cloning of PCR Fragments by Homologous Recombination in *Escherichia coli*. PLoS One 2015, 10 (3), e0119221. DOI: 10.1371/journal.pone.0119221.

(5) Gietz, R. D.; Woods, R. A. Transformation of Yeast by Lithium Acetate/Single-Stranded Carrier DNA/Polyethylene Glycol Method. Methods Enzymol. 2002, 350, 87–96. DOI: 10.1016/S0076-6879(02)50957-5.

(6) Lessard, J. C. Transformation of *E. coli* via Electroporation. Methods Enzymol. 2013, 529, 321–327. DOI: 10.1016/B978-0-12-418687-3.00027-6.

(7) Dower, W. J.; Miller, J. F.; Ragsdale, C. W. High Efficiency Transformation of *E. coli* by High Voltage Electroporation. Nucleic Acids Res. 1988, 16 (13), 6127–6145. DOI: 10.1093/nar/16.13.6127.

(8) Wach, A.; Brachat, A.; Pöhlmann, R.; Philippsen, P. New Heterologous Modules for Classical or PCR-Based Gene Disruptions in *Saccharomyces cerevisiae*. Yeast 1994, 10 (13), 1793–1808. DOI: 10.1002/yea.320101310.

(9) Curran, K. A.; Morse, N. J.; Markham, K. A.; Wagman, A. M.; Gupta, A.; Alper, H. S. Short Synthetic Terminators for Improved Heterologous Gene Expression in Yeast. ACS Synth. Biol. 2015, 4 (7), 824–832. DOI: 10.1021/sb5003357.

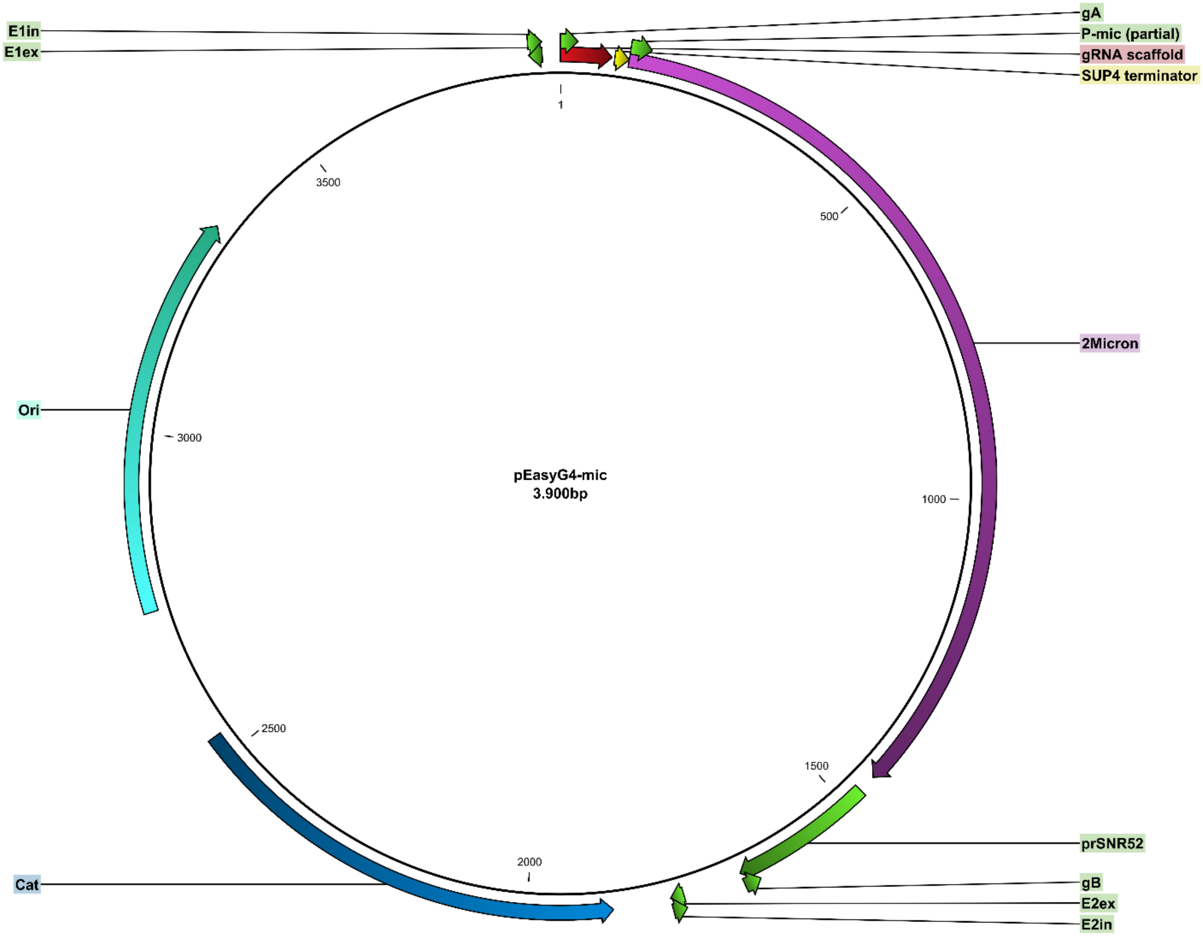


**Figure S1. Plasmid map of pEasyG4-mic (3,900 bp).** This plasmid serves as a PCR template for the 2μ replication module used in the bipartite in vivo gRNA assembly strategy. The map indicates the minimized 2μ origin, *SNR52* promoter, gRNA scaffold, *SUP4* terminator, bacterial replication and selection elements (Ori and *cat*), and universal primer-binding sites.

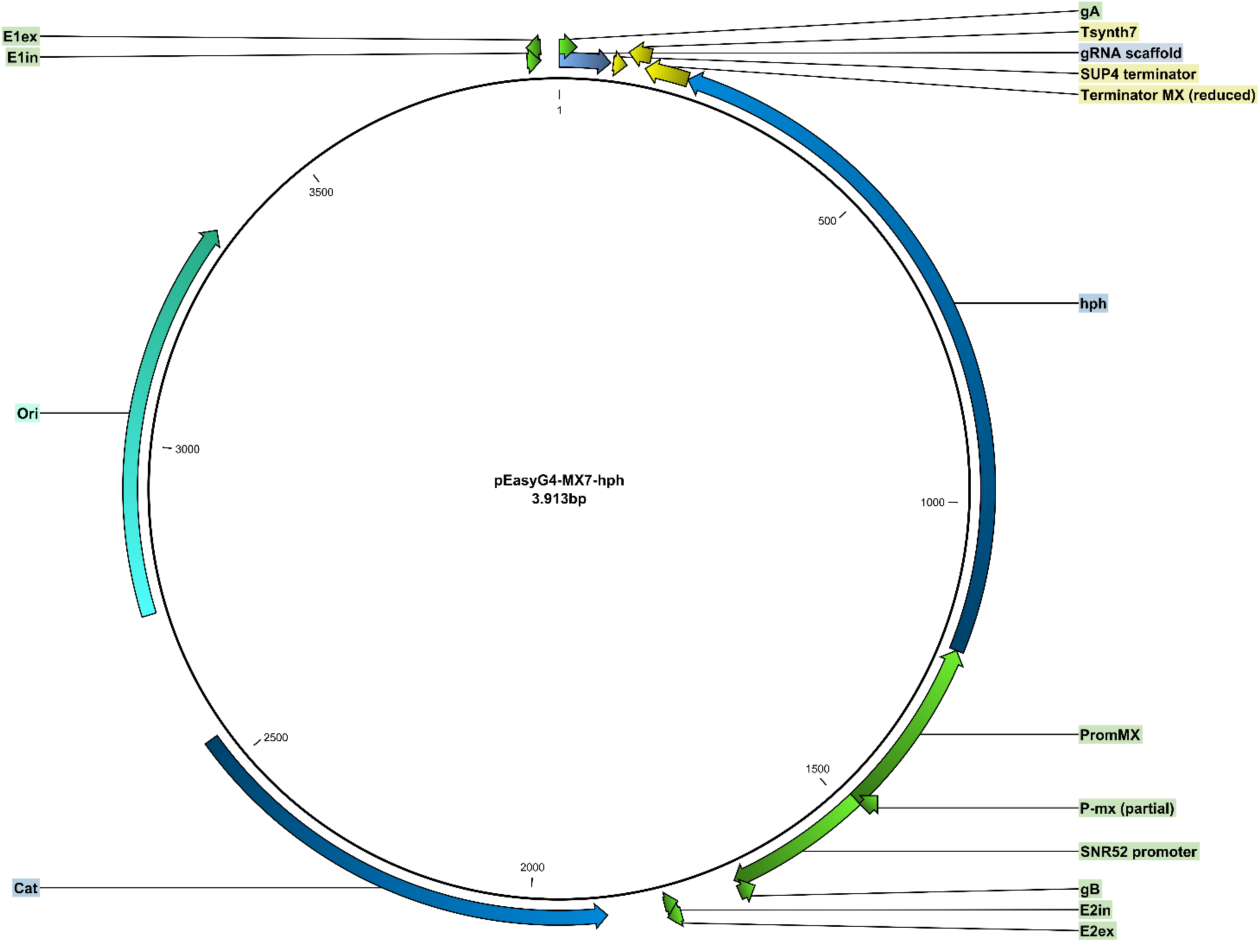


**Figure S2. Plasmid map of pEasyG4-MX7-hph (3,913 bp).** This plasmid serves as a template for PCR amplification of the MX7 module carrying the *hph* marker for hygromycin B resistance. The map shows the minimized MX regulatory elements, *SNR52* promoter, gRNA scaffold, *SUP4* terminator, and primer-binding sites for modular assembly.

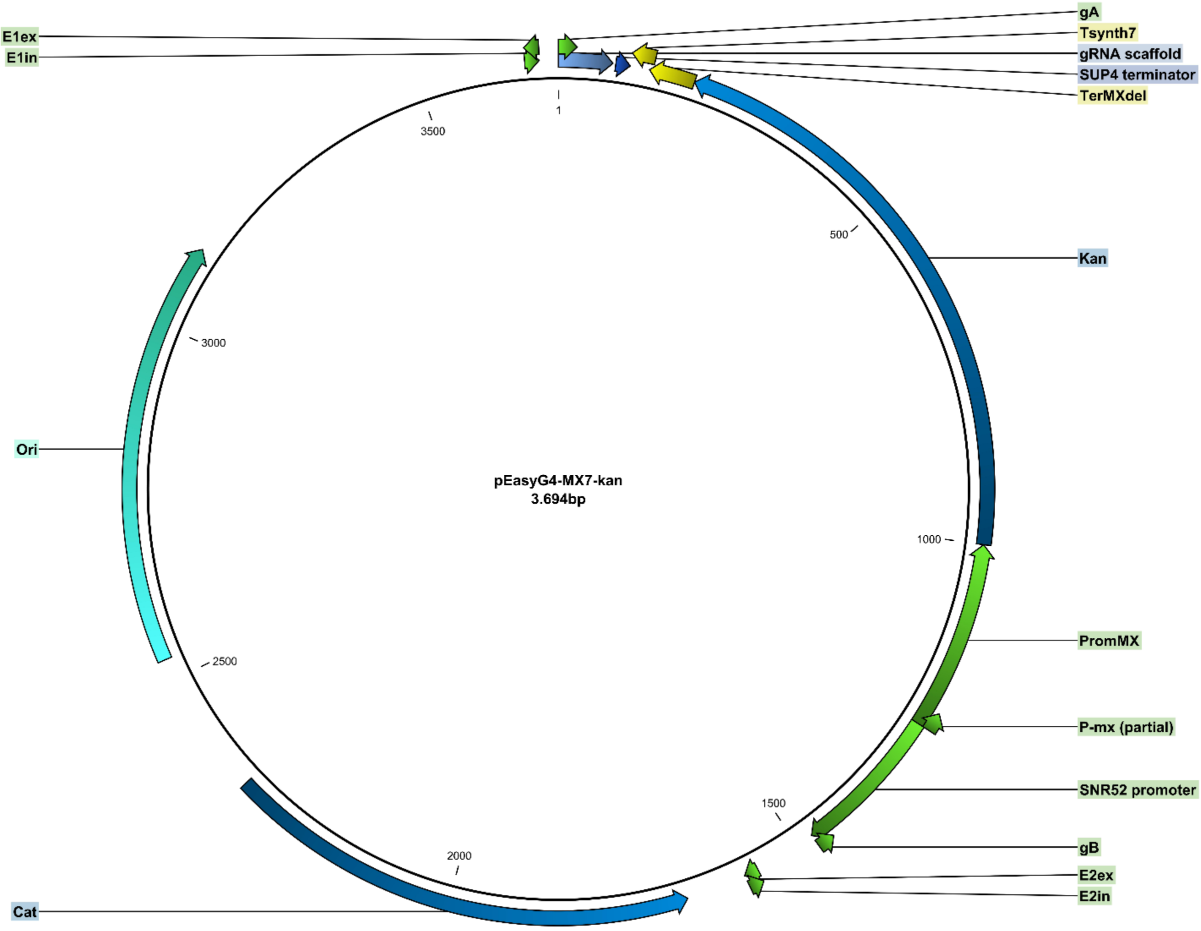


**Figure S3. Plasmid map of pEasyG4-MX7-kan (3,694 bp).** This plasmid provides the MX7 module carrying the *kan* marker for G418 resistance. The map indicates the minimized MX regulatory elements, *SNR52* promoter, gRNA scaffold, *SUP4* terminator, and primer-binding sites used for PCR-based assembly.

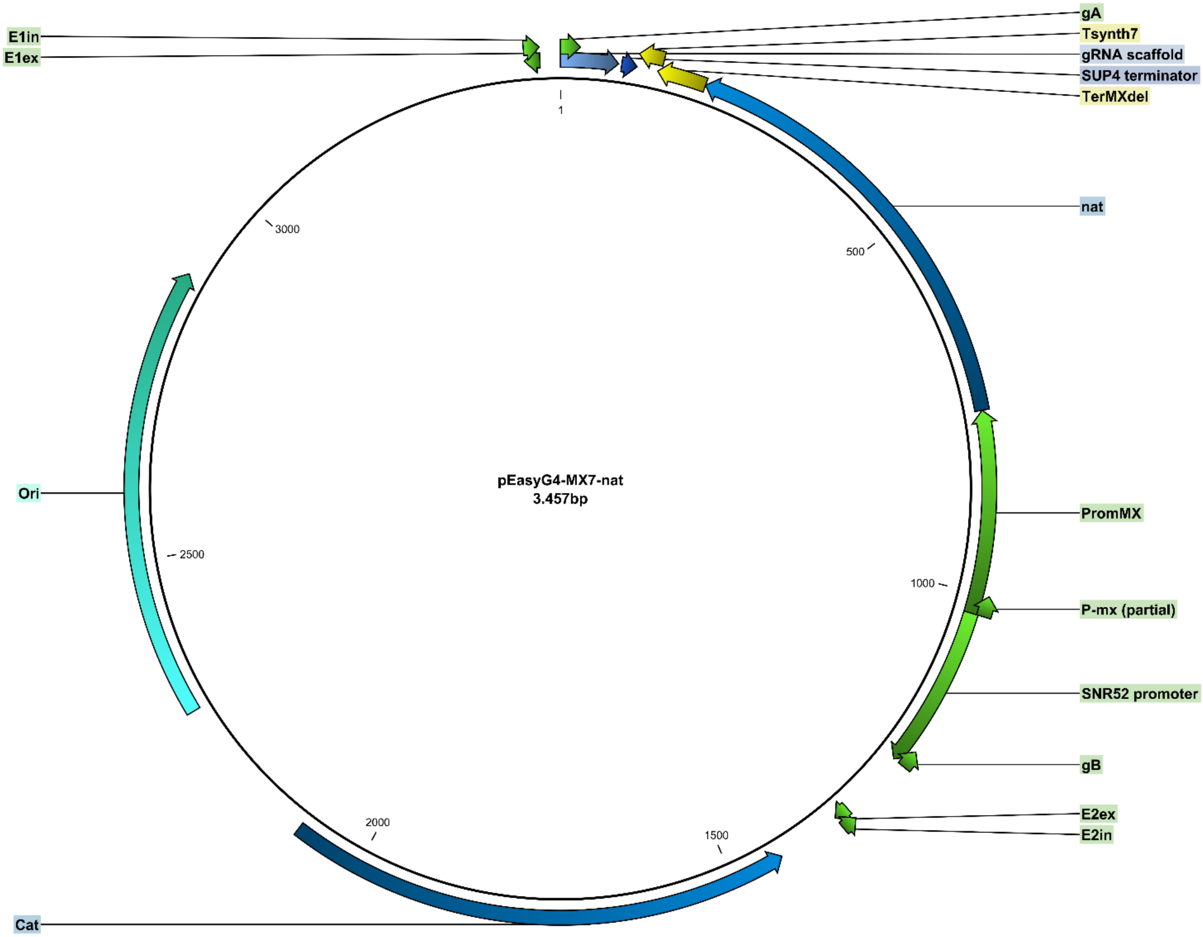


**Figure S4. Plasmid map of pEasyG4-MX7-nat (3,457 bp).** This plasmid serves as a template for amplification of the MX7 module carrying the *nat* marker for nourseothricin resistance. The map shows the minimized MX regulatory elements, gRNA expression components, and primer-binding sites for modular assembly.

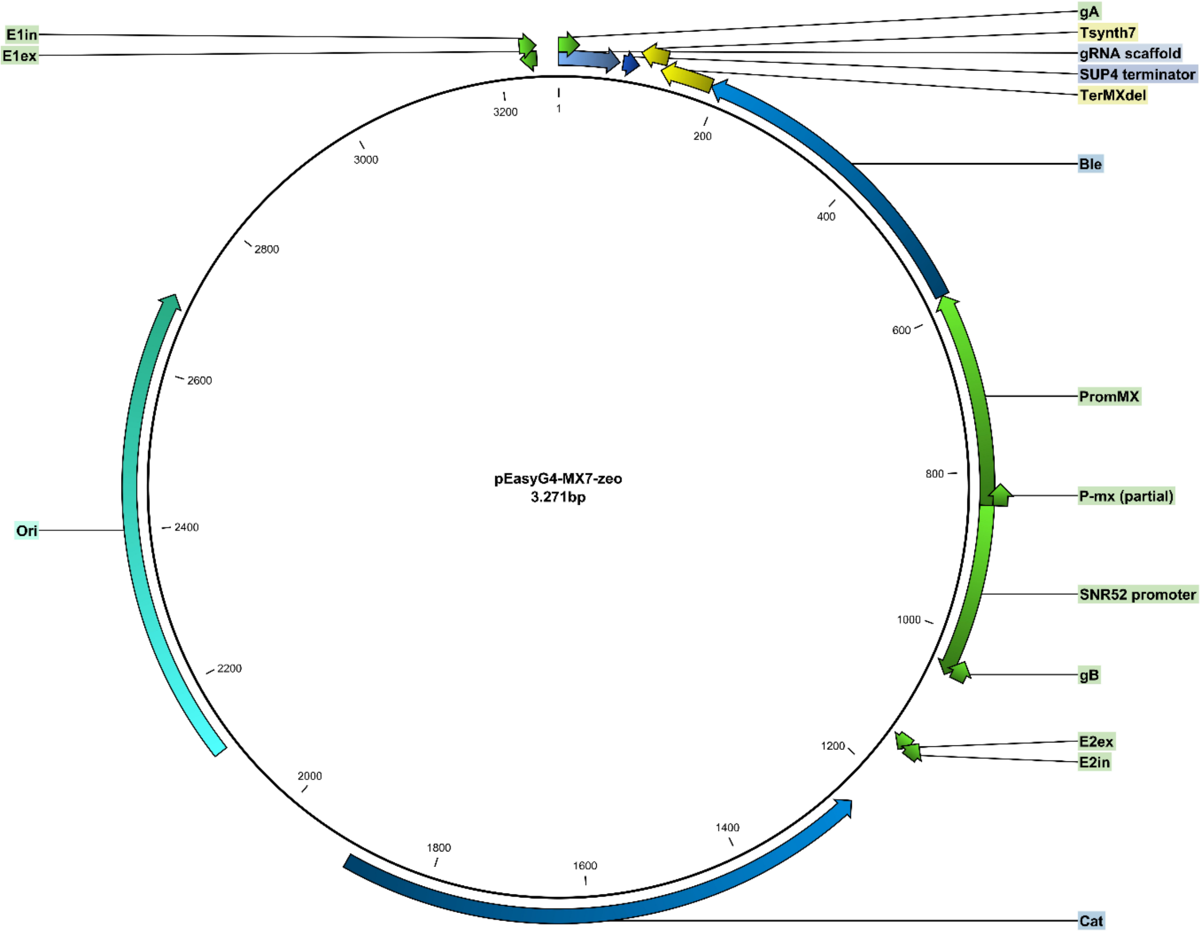


**Figure S5. Plasmid map of pEasyG4-MX7-zeo (3,271 bp).** This plasmid provides the MX7 module carrying the *ble* marker for zeocin resistance. The map indicates the minimized MX regulatory elements, gRNA expression components, and primer-binding sites for PCR-based assembly.

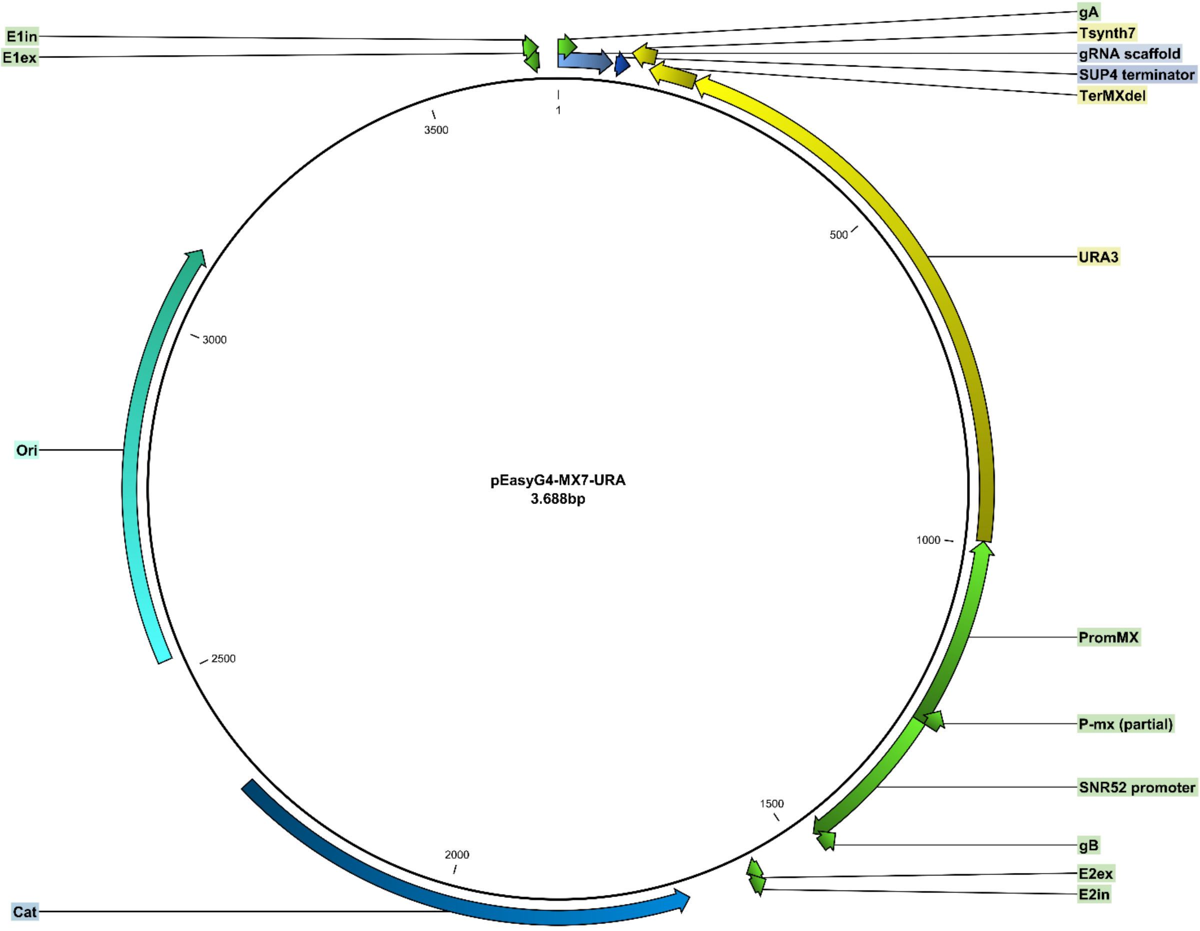


**Figure S6. Plasmid map of pEasyG4-MX7-URA (3,688 bp).** This plasmid provides an MX7-based module carrying *URA3* as an auxotrophic selectable marker, enabling subsequent plasmid counterselection using 5-fluoroorotic acid (5-FOA). The map also shows the gRNA expression components and primer-binding sites for modular assembly.

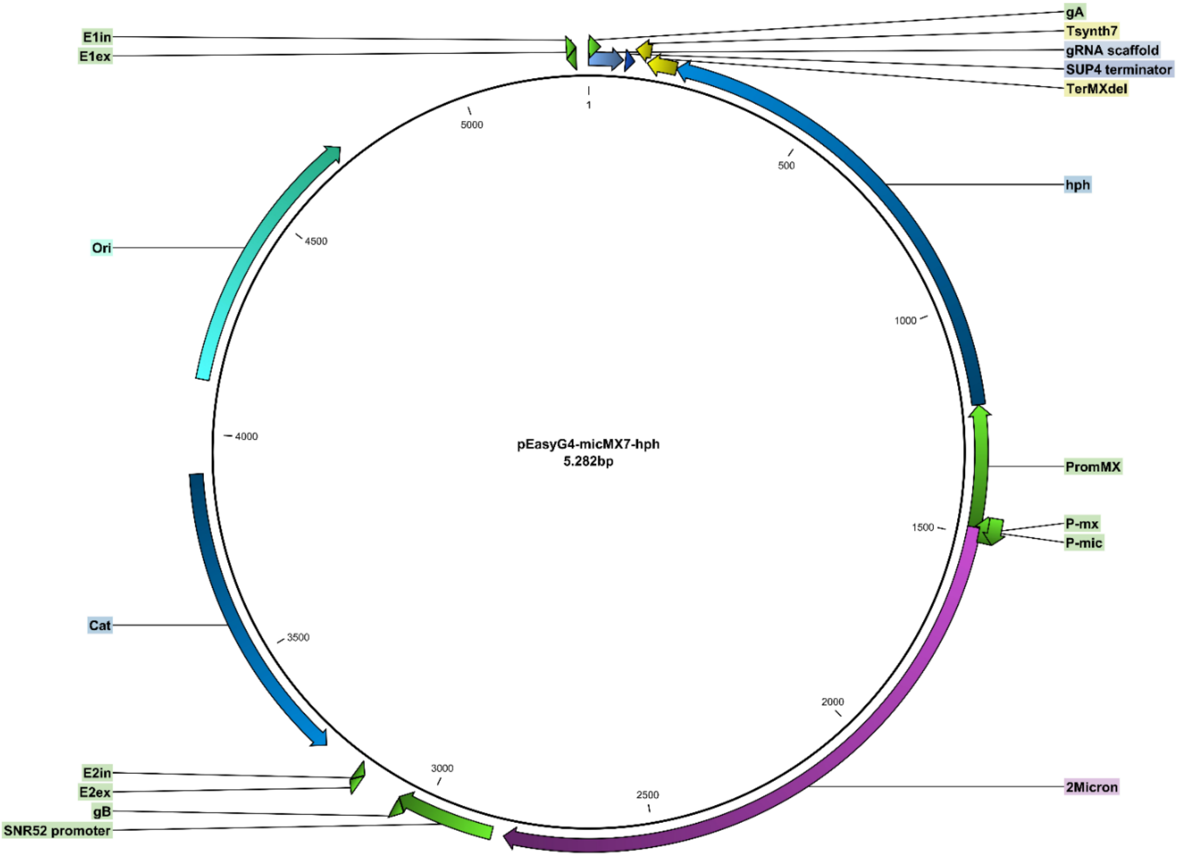


**Figure S7. Plasmid map of pEasyG4-micMX7-hph (5,282 bp).** This plasmid combines the minimized 2µ replication origin and the *hph* resistance cassette within a single architecture. PCR amplification with universal gA/gB primers generates a module suitable for in vivo circularization and single-gRNA vector assembly.

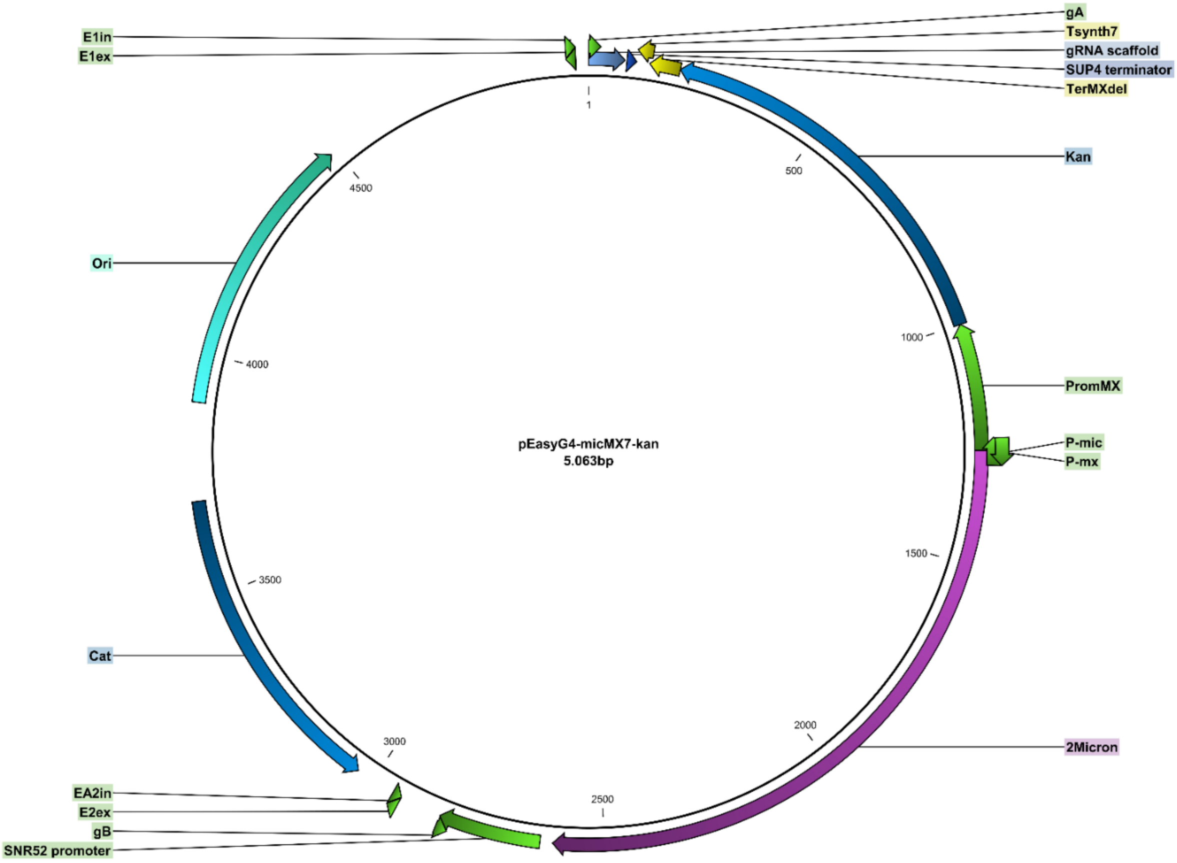


**Figure S8. Plasmid map of pEasyG4-micMX7-kan (5,063 bp).** This plasmid combines the minimized 2µ replication origin and the *kan* resistance cassette within a single architecture. The map indicates the gRNA expression components and primer-binding sites for single-module or multipart PCR-based assembly.

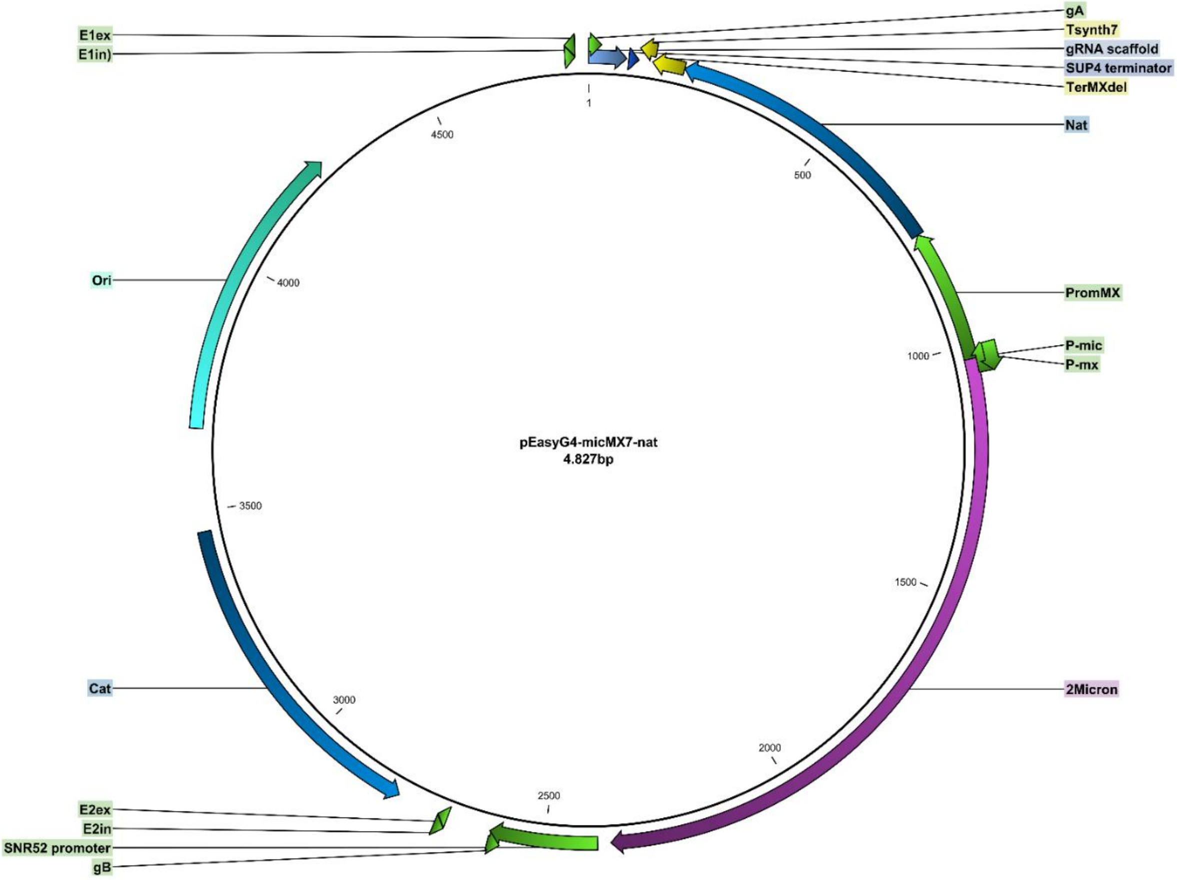


**Figure S9. Plasmid map of pEasyG4-micMX7-nat (4,827 bp).** This plasmid contains the minimized 2µ replication origin and the *nat* resistance cassette in a unified architecture, allowing PCR-based generation of a single module for in vivo gRNA vector assembly. Additional primer-binding sites enable alternative multipart assembly configurations.

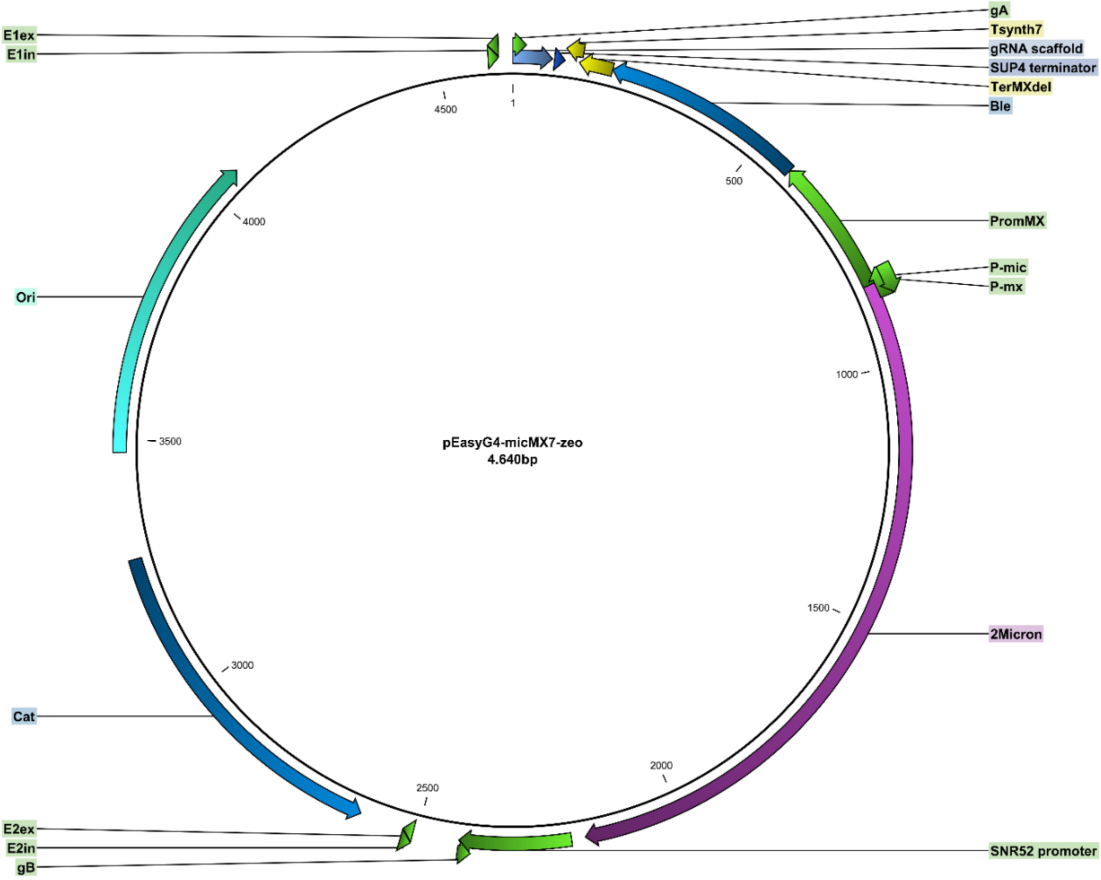


**Figure S10. Plasmid map of pEasyG4-micMX7-zeo (4,640 bp).** This plasmid combines the minimized 2µ replication origin and the *ble* resistance cassette for zeocin selection. The architecture supports PCR-based generation of a single circularizable gRNA module or separate fragments for multipart assembly.

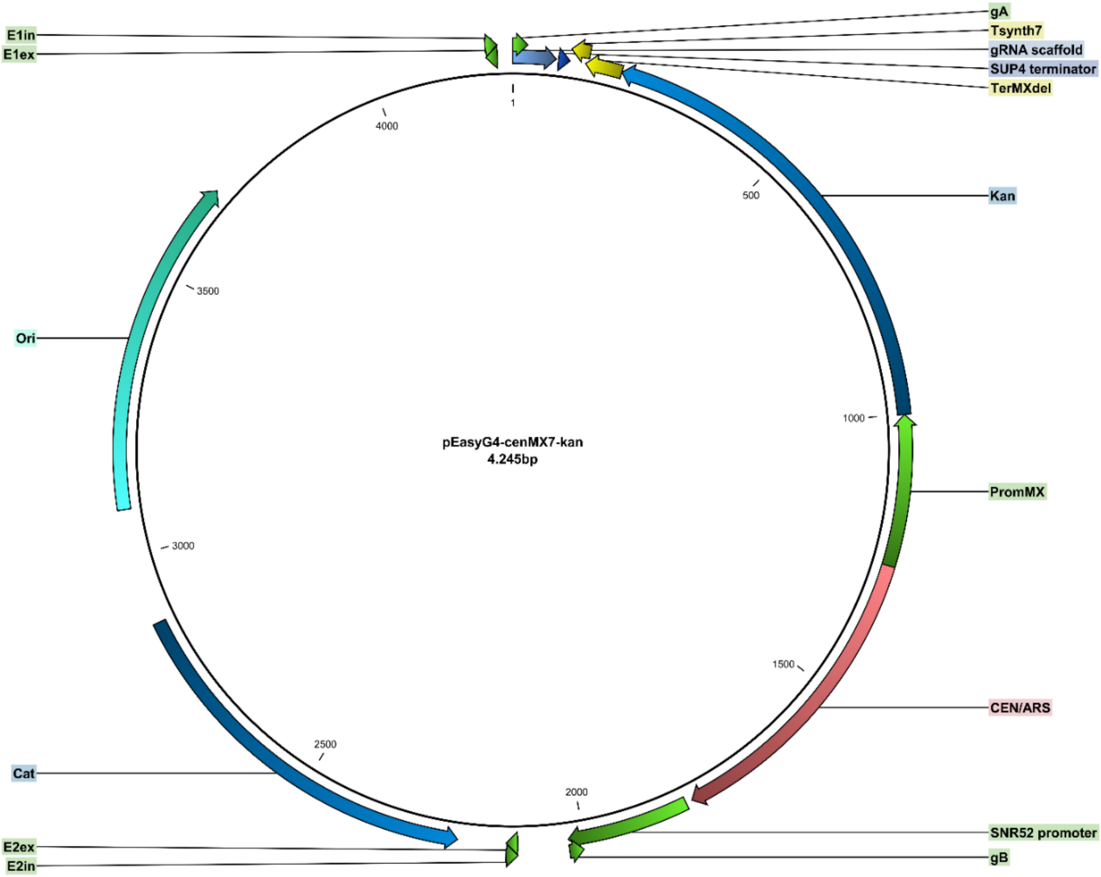



**Figure S11. Plasmid map of pEasyG4-cenMX7-kan (4,245 bp).** This plasmid contains a centromeric CEN/ARS replication element instead of the 2µ origin, together with the *kan* resistance cassette. The architecture provides a low-copy-number alternative for in vivo gRNA vector assembly in *S. cerevisiae*.

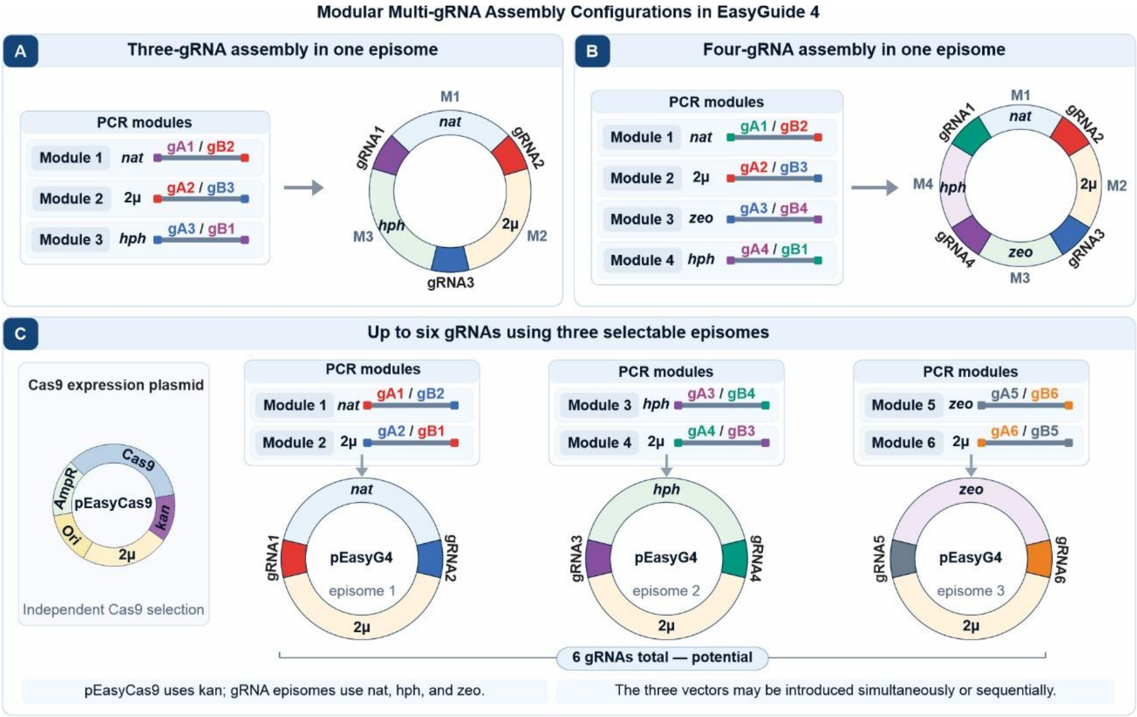


**Figure S12. Modular multi-gRNA assembly configurations in EasyGuide 4.** (A) Three-gRNA assembly into a single episomal vector through in vivo homologous recombination of three PCR modules carrying two distinct antibiotic resistance markers (*nat* and *hph*) and the 2μ replication origin. (B) Four-gRNA assembly into a single episomal vector using four PCR modules containing three distinct antibiotic resistance markers (*nat*, *zeo*, and *hph*) and the 2μ replication origin. In both configurations, spacer-specific overlaps introduced by the indicated gA/gB primer combinations enable the assembly of distinct gRNA expression cassettes at the junctions between adjacent modules. (C) Potential expression of up to six gRNAs using three independently selectable pEasyG4 episomes, each assembled from two PCR modules carrying the 2μ replication origin and a distinct resistance marker (*nat*, *hph*, or *zeo*). The separate pEasyCas9 plasmid carries the *kan* marker, allowing independent selection of the Cas9-expressing host. The three gRNA vectors may be introduced simultaneously or sequentially. Plasmid maps are schematic and not drawn to scale.

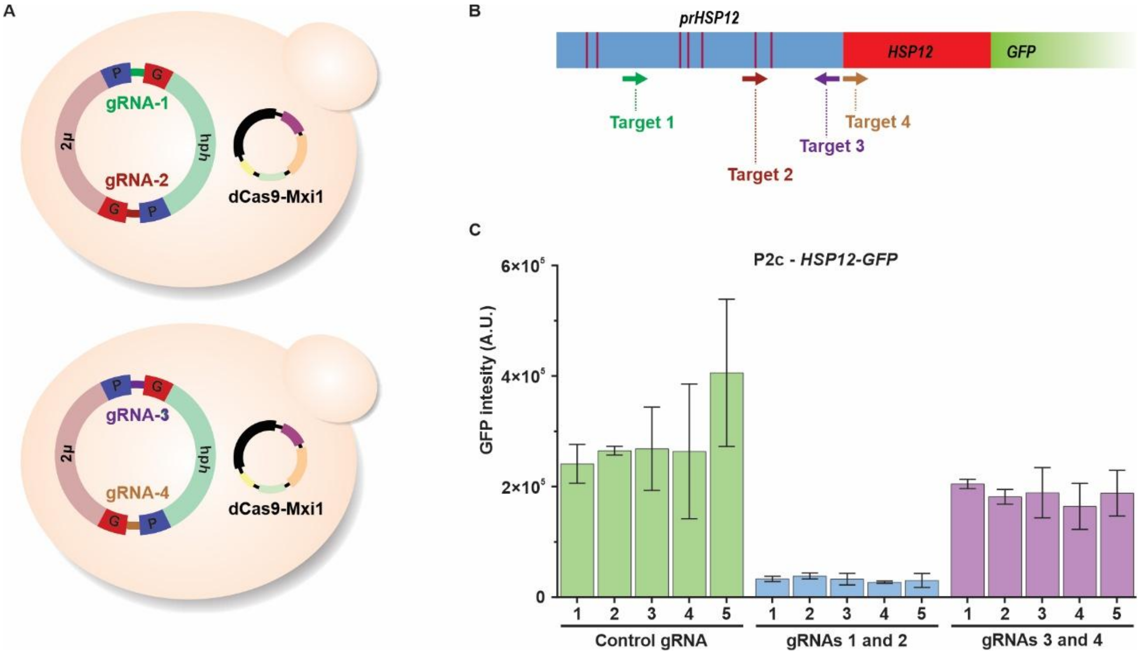


**Figure S13. CRISPRi-mediated repression of the *HSP12-GFP* reporter using pEasyG4-derived gRNAs.** (A) Schematic representation of pEasyG4 episomal vectors expressing two gRNAs (gRNAs 1 and 2 or gRNAs 3 and 4) in yeast cells also carrying a plasmid expressing the dCas9-Mxi1 transcriptional repressor. (B) Schematic representation of the *HSP12-GFP* reporter, showing the positions and orientations of four gRNA target sites (colored arrows) within the *HSP12* promoter (p*HSP12*). Vertical red lines indicate stress response elements (STREs). (C) GFP fluorescence intensity (arbitrary units, a.u.) measured in five independent transformants expressing a non-targeting control gRNA or either of the two gRNA pairs. Bars represent the mean ± standard deviation (SD) of three independent cultures per transformant. Targeting with gRNAs 1 and 2 markedly reduced GFP fluorescence, whereas gRNAs 3 and 4 did not produce significant repression, indicating differences in CRISPRi repression efficiency between the two gRNA pairs.

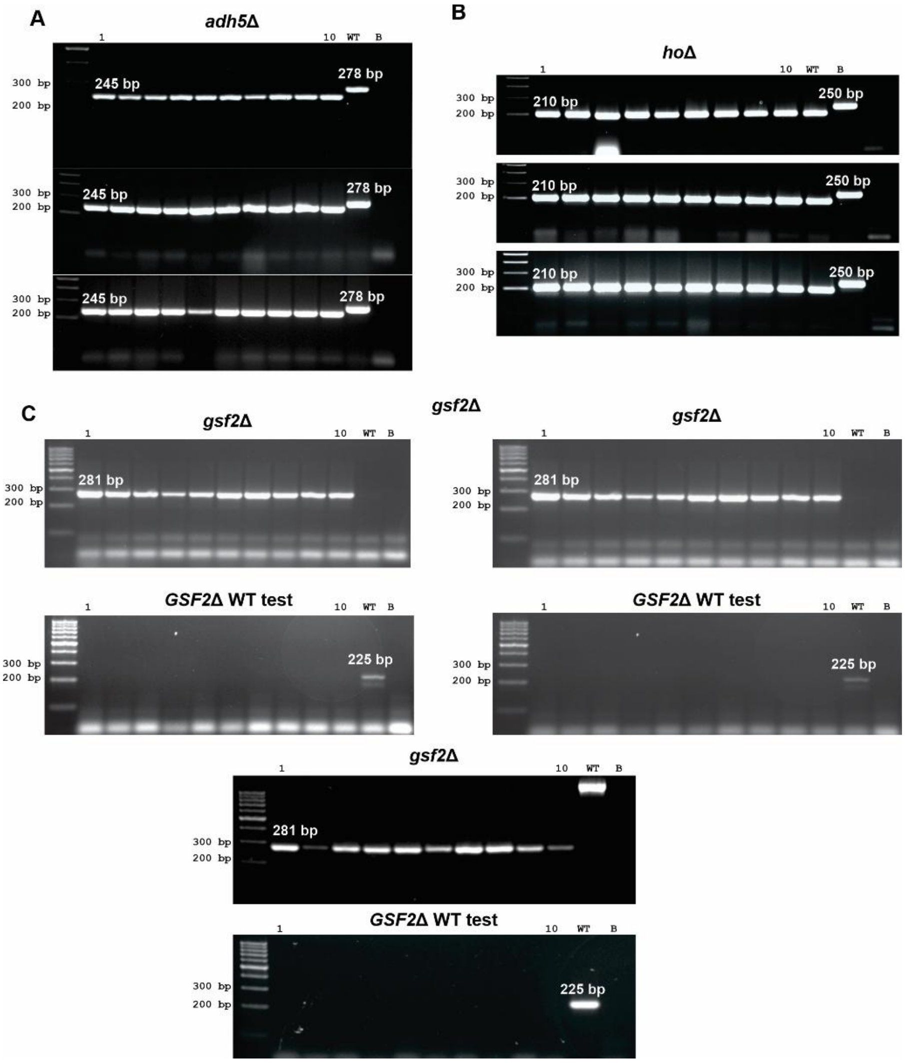


**Figure S14. Colony PCR analysis of gene knockouts using mic + MX7 modules and two identical gRNAs.** (A) *adh5Δ* screening (deletion allele: 245 bp; wild-type, WT: 278 bp). (B) *hoΔ* screening (deletion allele: 210 bp; WT: 250 bp). (C) *gsf2Δ* screening showing deletion-specific (281 bp) and WT-specific (225 bp) amplicon assays. PCR products were resolved on 2% agarose gels with a 100-bp DNA ladder. Numbers 1–10 designate tested colonies; WT, untransformed wild-type control; B, blank (no-template control). Three independent transformations were performed. Primer sequences and details of the corresponding diagnostic PCR assays, including expected amplicon sizes, are provided in Tables S1 and S2, respectively.

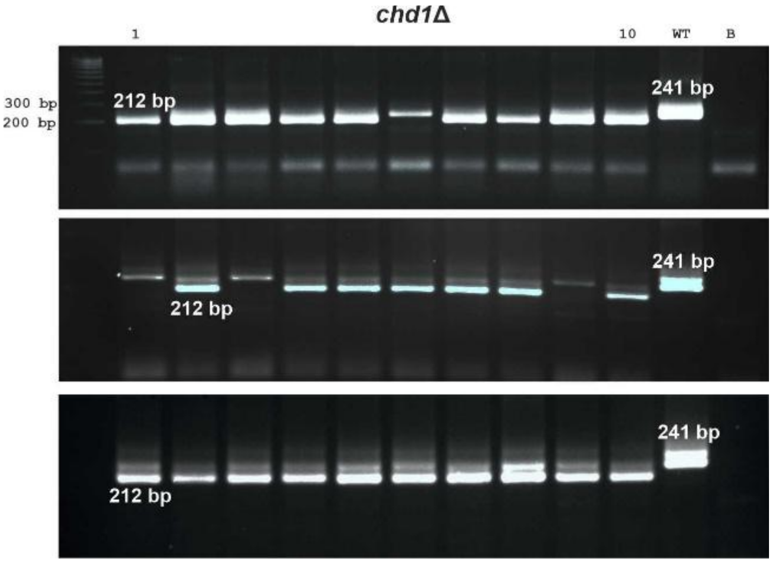


**Figure S15. Colony PCR analysis of gene knockout using the micMX7 module and one gRNA.** *chd1Δ* screening (deletion allele: 212 bp; wild-type, WT: 241 bp). PCR products were resolved on 3% agarose gels with a 100-bp DNA ladder. Numbers 1–10 designate tested colonies; WT, untransformed wild-type control; B, blank (no-template control). Three independent transformations were performed. Primer sequences and details of the corresponding diagnostic PCR assays, including expected amplicon sizes, are provided in Tables S1 and S2, respectively.

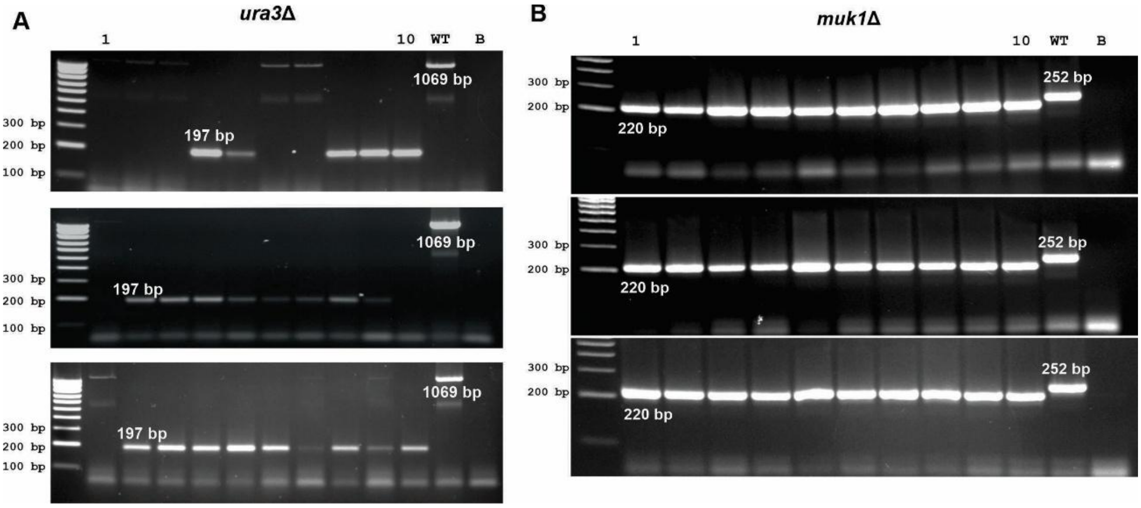


**Figure S16. Colony PCR analysis of gene knockouts using mic + MX7 modules and one gRNA.** (A) *ura3Δ* screening (deletion allele: 197 bp; wild-type, WT: 1,069 bp). (B) *muk1Δ* screening (deletion allele: 220 bp; wild-type, WT: 252 bp). PCR products were resolved on 3% agarose gels with a 100-bp DNA ladder. Numbers 1–10 designate tested colonies; WT, untransformed wild-type control; B, blank (no-template control). Three independent transformations were performed. Primer sequences and details of the corresponding diagnostic PCR assays, including expected amplicon sizes, are provided in Tables S1 and S2, respectively.

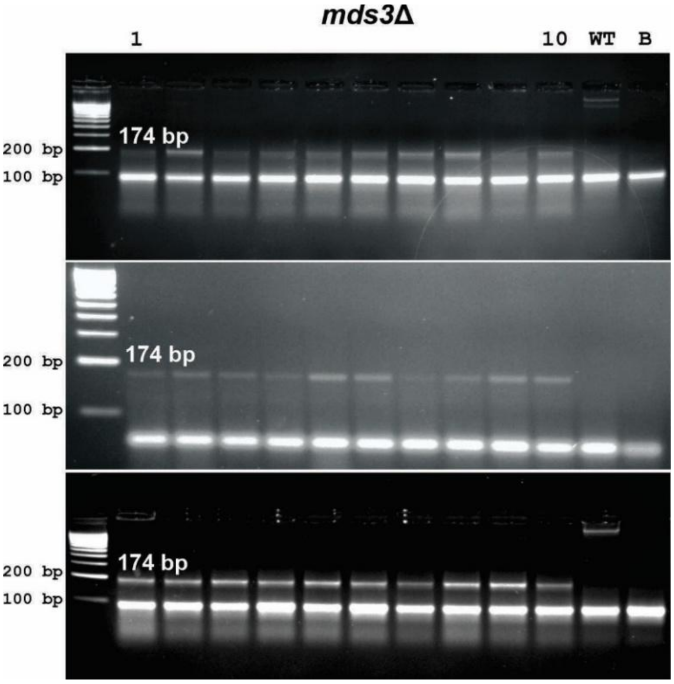


**Figure S17. Colony PCR analysis of gene knockout using the cenMX7 module and one gRNA.** *mds3Δ* screening (deletion allele: 174 bp). PCR products were resolved on 3% agarose gels with a 100-bp DNA ladder. Numbers 1–10 designate tested colonies; WT, untransformed wild-type control; B, blank (no-template control). Three independent transformations were performed. Primer sequences and details of the corresponding diagnostic PCR assays, including expected amplicon sizes, are provided in Tables S1 and S2, respectively.

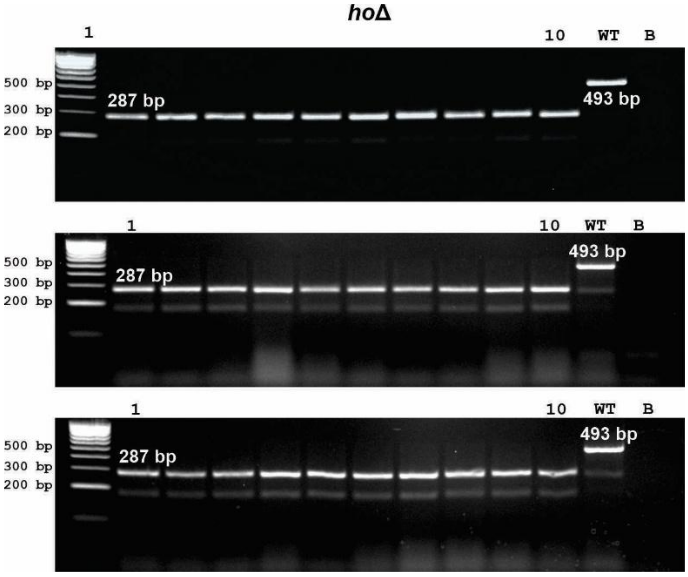


**Figure S18. Colony PCR analysis of gene knockout using mic + MX7-URA modules and two identical gRNAs.** *hoΔ* screening (deletion allele: 287 bp; wild-type, WT: 493 bp). PCR products were resolved on 3% agarose gels with a 100-bp DNA ladder. Numbers 1–10 designate tested colonies; WT, untransformed wild-type control; B, blank (no-template control). Three independent transformations were performed. Primer sequences and details of the corresponding diagnostic PCR assays, including expected amplicon sizes, are provided in Tables S1 and S2, respectively.

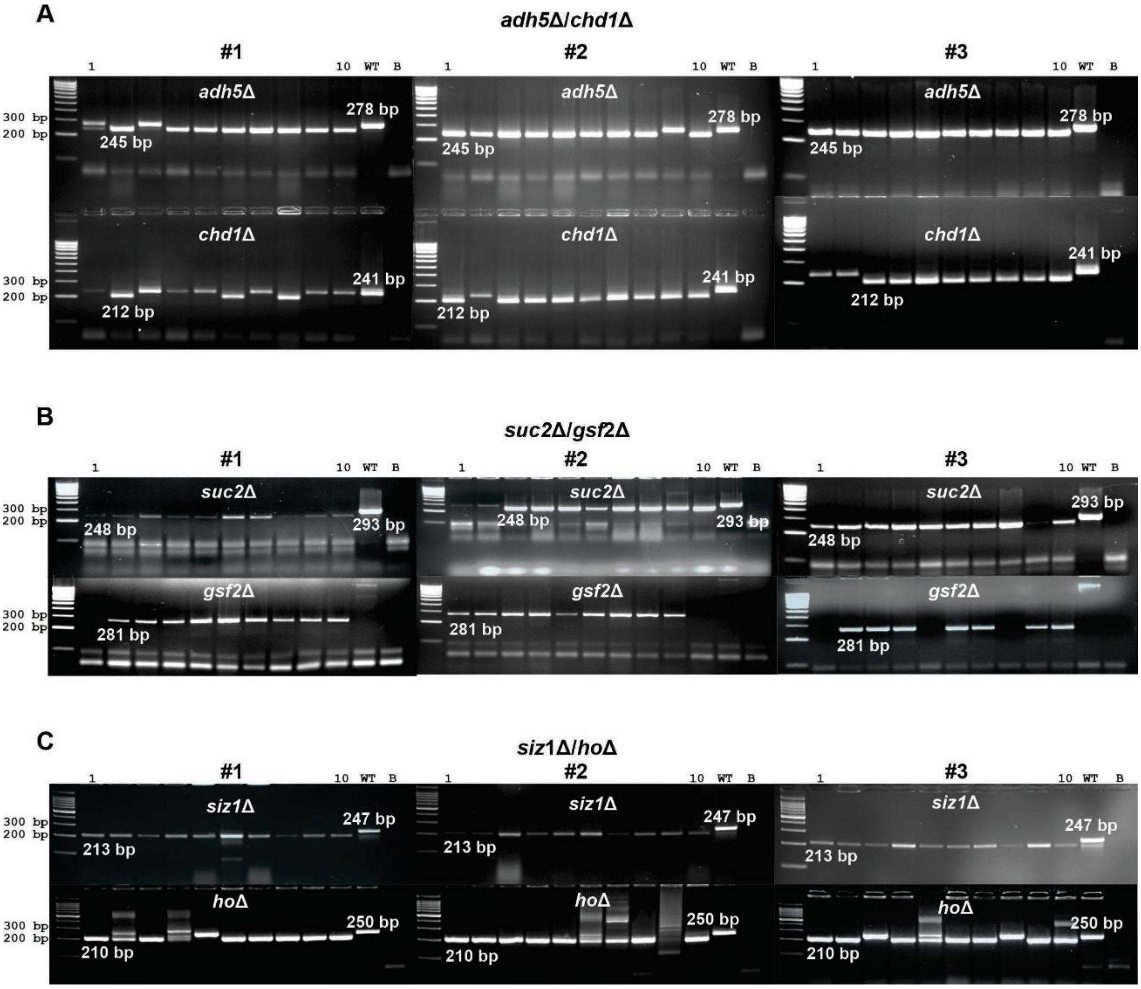


**Figure S19. Colony PCR analysis of double gene knockouts using mic + MX7 modules and two different gRNAs.** (A) *adh5Δ*/*chd1Δ* screening (*adh5Δ* allele: 245 bp, WT: 278 bp; *chd1Δ* allele: 212 bp; wild-type, WT: 241 bp). (B) *suc2Δ*/*gsf2Δ* screening (*suc2Δ* allele: 248 bp, WT: 293 bp; *gsf2Δ* allele: 281 bp). (C) *siz1Δ*/*hoΔ* screening (*siz1Δ* allele: 213 bp, WT: 247 bp; *hoΔ* allele: 210 bp; WT: 250 bp). PCR products were resolved on 3% agarose gels with a 100-bp DNA ladder. Numbers 1–10 designate tested colonies; WT, untransformed wild-type control; B, blank (no-template control). Three independent transformations were performed. Primer sequences and details of the corresponding diagnostic PCR assays, including expected amplicon sizes, are provided in Tables S1 and S2, respectively.

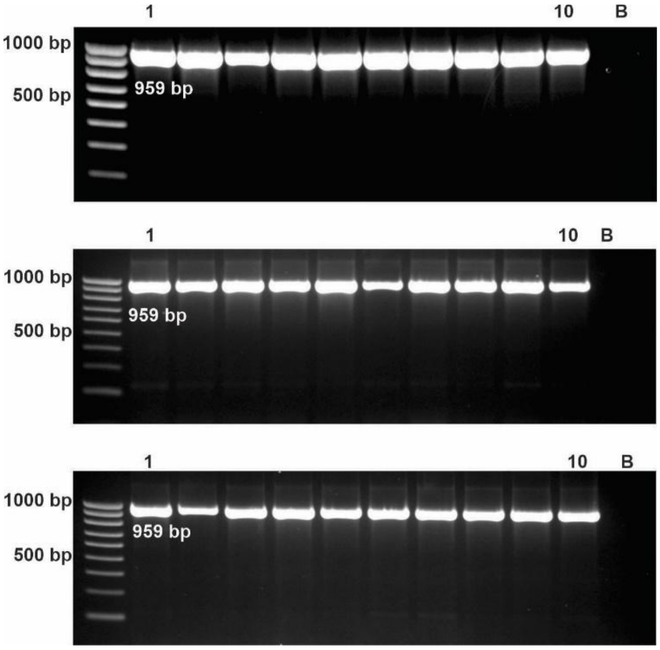


**Figure S20. PCR confirmation of composite triple-repair donor assembly.** Successful assembly yields a characteristic 959-bp diagnostic amplicon. PCR products were resolved on 1% agarose gels alongside a 100-bp DNA ladder. Lanes 1–10: tested colonies/transformants; B, blank (no-template control). The three vertical panels represent three independent transformations. Primer sequences and details of the donor assembly are provided in Tables S1 and S3, respectively.

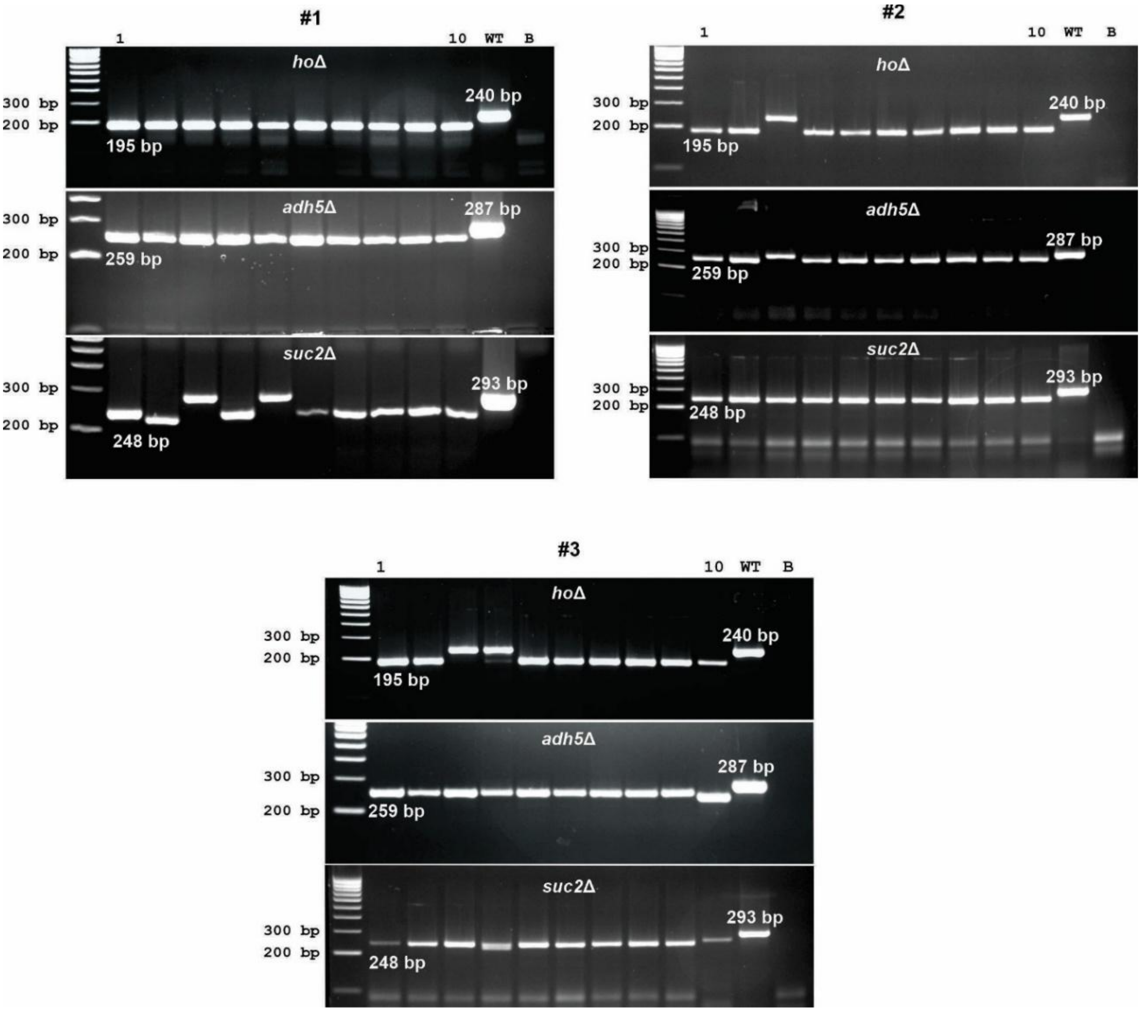



**Figure S21. Colony PCR confirmation of simultaneous triple-gene knockouts using a composite repair donor.** Screening of targeted deletions for *hoΔ* (deletion allele: 195 bp; wild-type, WT: 240 bp), *adh5Δ* (deletion allele: 259 bp; WT: 287 bp), and *suc2Δ* (deletion allele: 248 bp; WT: 293 bp). PCR products were resolved on 3% agarose gels alongside a 100-bp DNA ladder. Lanes 1–10: tested transformant colonies; WT: untransformed wild-type control; B: blank (no-template control). Panels #1, #2, and #3 represent three independent transformations. Primer sequences and details of the corresponding diagnostic PCR assays, including expected amplicon sizes, are provided in Tables S1 and S2, respectively.

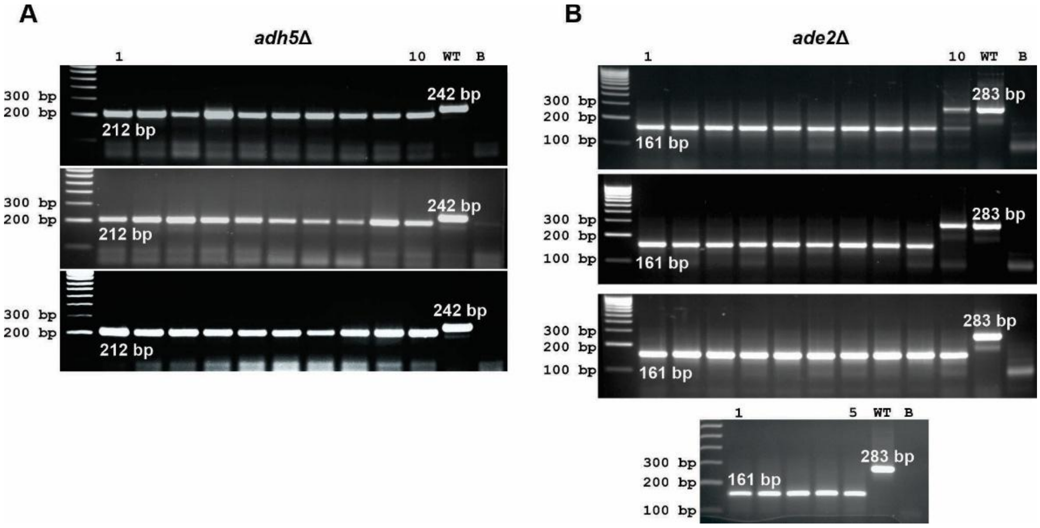


**Figure S22. Colony PCR analysis of gene knockouts using mic + MX7 modules and two identical gRNAs and repair donors generated via EasyOligo.** (A) *adh5Δ* screening (deletion allele: 212 bp; wild-type, WT: 242 bp). (B) *ade2Δ* screening (deletion allele: 161 bp; wild-type, WT: 283 bp). PCR products were resolved on 3% agarose gels with a 100-bp DNA ladder. Numbers 1–10 (or 1–15 for the third *ade2Δ* replicate) designate tested colonies; WT, untransformed wild-type control; B, blank (no-template control). Three independent transformations were performed. For *ade2Δ*, 15 transformant colonies were screened in the third transformation. Primer sequences and details of the corresponding diagnostic PCR assays, including expected amplicon sizes, are provided in Tables S1 and S2, respectively.

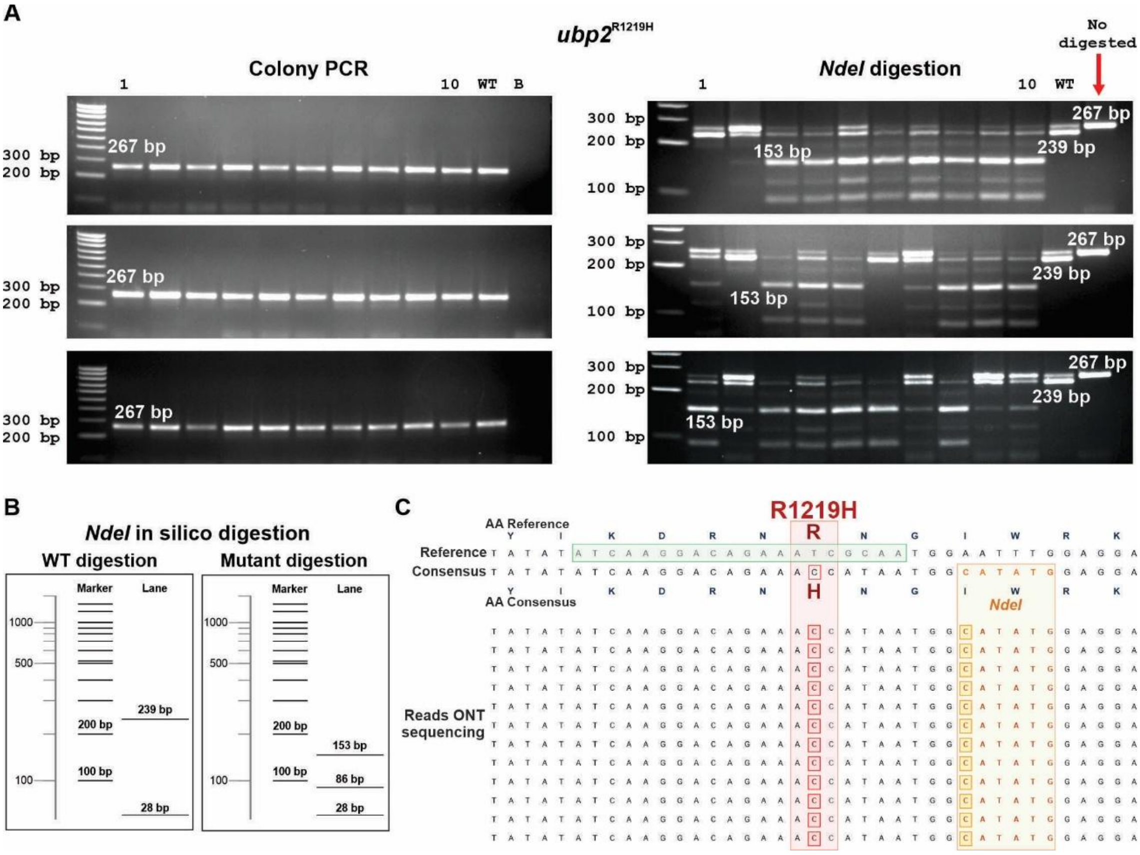



**Figure S23. Molecular confirmation of oligonucleotide-mediated $ubp2^{R1219H}$ point mutation.** (A) Colony PCR and PCR restriction digest screening. A silent (synonymous) nucleotide substitution was co-engineered adjacent to the target mutation to introduce a novel NdeI restriction site (CATATG) for diagnostic screening. Digestion of the 267-bp colony PCR amplicon with NdeI converts the wild-type (WT) cleavage pattern (239 bp and 28 bp) into diagnostic mutant fragments of 153 bp, 86 bp, and 28 bp. Amplicons and cleavage products were resolved on 3% agarose gels alongside a 100-bp DNA ladder. Lanes 1–10: tested transformant colonies; WT: untransformed wild-type control; B: blank (no-template control). Three independent transformations were performed. (B) In silico NdeI restriction map generated using NEBcutter (New England BioLabs; https://nc3.neb.com/NEBcutter/). (C) Representative Oxford Nanopore Technologies (ONT) sequencing read alignment, confirming the co-incorporation of the silent NdeI restriction tag alongside the targeted codon modification encoding the Arg1219His (R1219H) substitution in Ubp2. Primer sequences and details of the corresponding diagnostic PCR assays, including expected amplicon sizes, are provided in Tables S1 and S2, respectively.

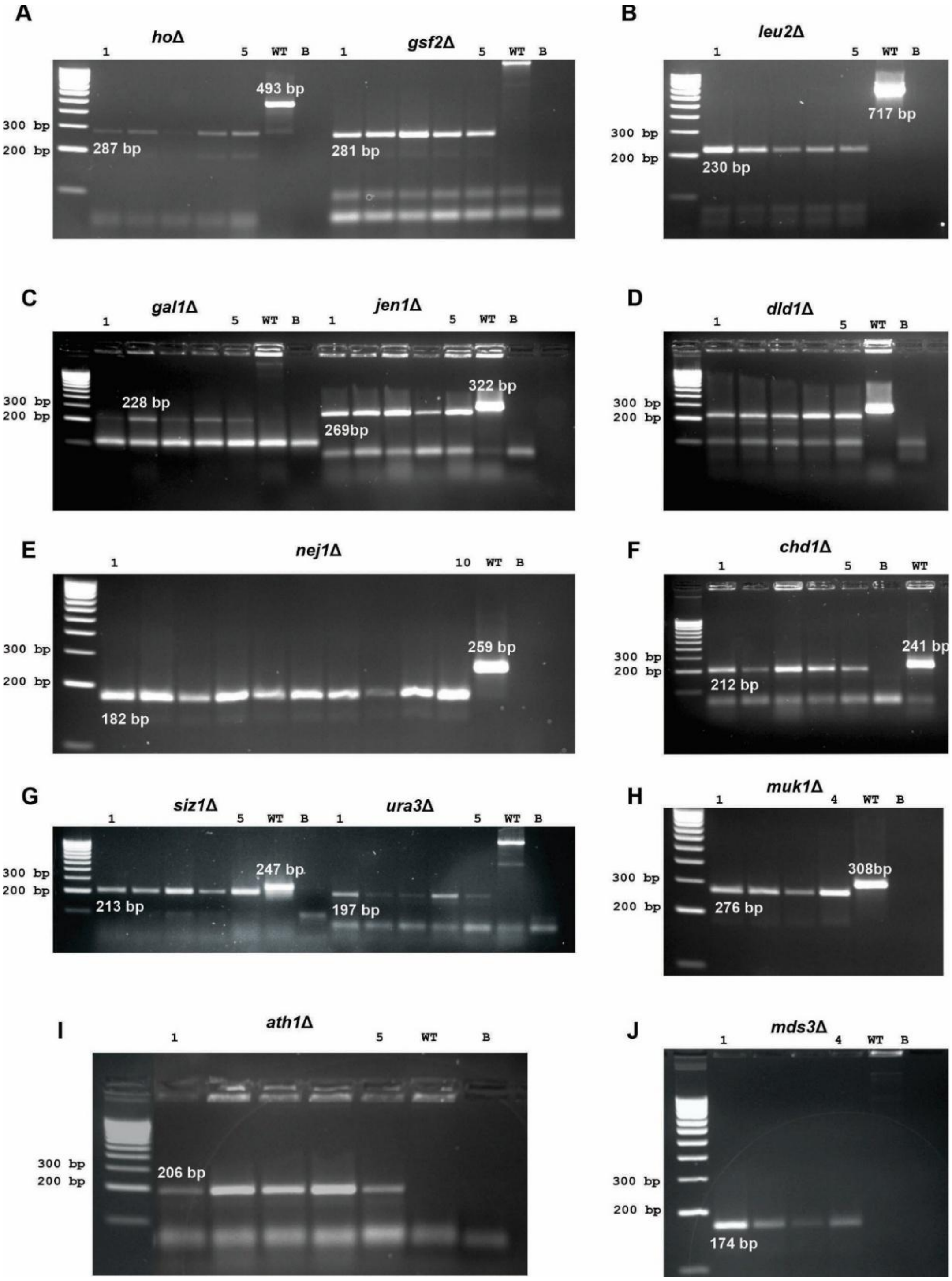



**Figure S24. Colony PCR confirmation of targeted single-gene knockouts for pooled screening.** (A–J) Diagnostic PCR gel electrophoresis confirming targeted gene deletions across tested *S. cerevisiae* strains: (A) *hoΔ* and *gsf2Δ*; (B) *leu2Δ*; (C) *gal1Δ* and *jen1Δ*; (D) *dld1Δ*; (E) *nej1Δ*; (F) *chd1Δ*; (G) *siz1Δ* and *ura3Δ*; (H) *muk1Δ*; (I) *ath1Δ*; and (J) *mds3Δ*. Amplicons were resolved on 3% agarose gels with a 100-bp DNA ladder. Numbers (1–5 or 1–10) designate tested transformants; WT: untransformed wild-type control; B: blank (no-template control). Primer sequences and details of the corresponding diagnostic PCR assays, including expected amplicon sizes, are provided in Tables S1 and S2, respectively.

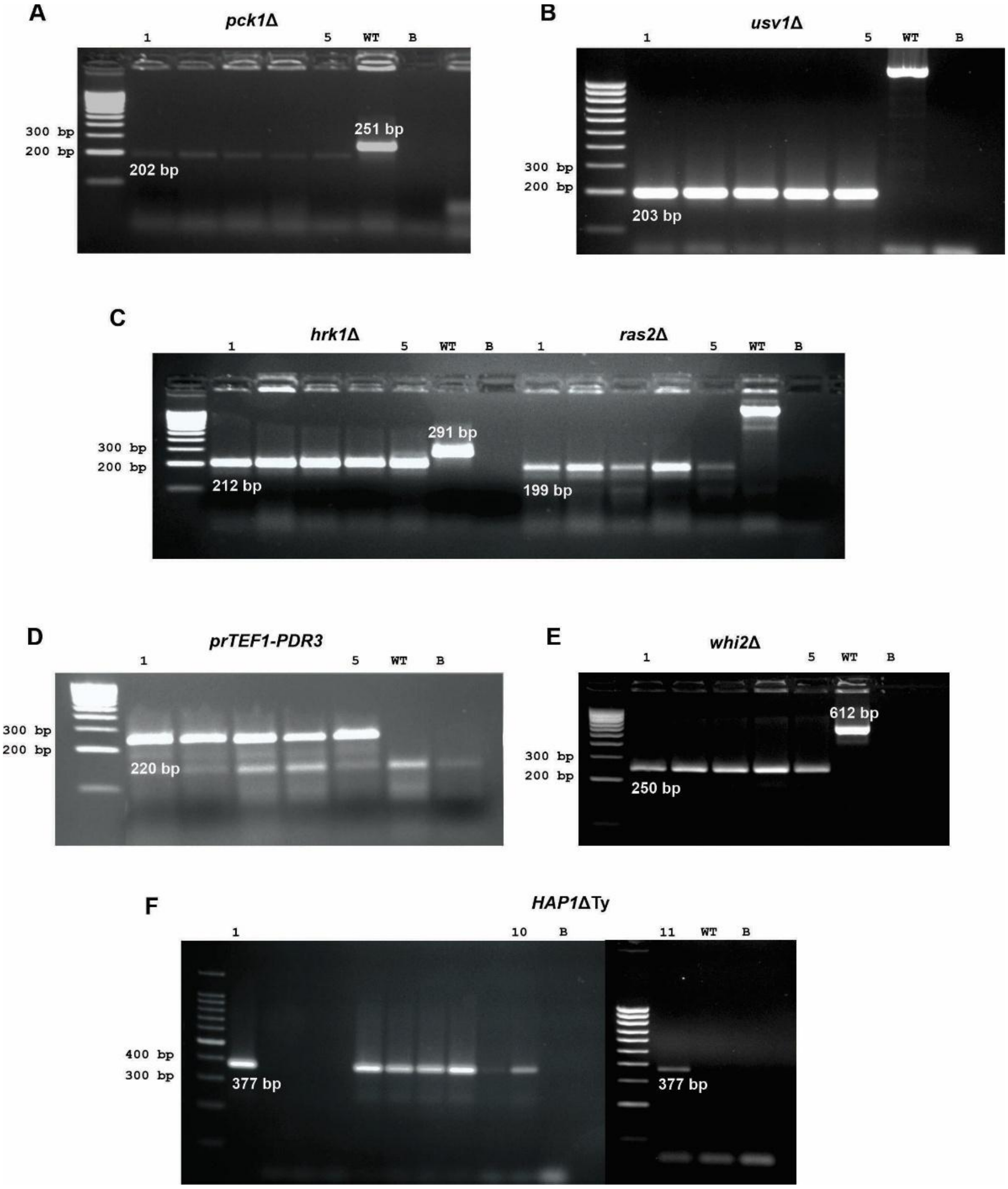


**Figure S25. Colony PCR confirmation of targeted genomic modifications for pooled screening.** (A–F) Diagnostic PCR gel electrophoresis confirming genomic modifications across engineered *S. cerevisiae* strains: (A) *pck1Δ*; (B) *usv1Δ*; (C) *hrk1Δ* and *ras2Δ*; (D) p*TEF1-PDR3* promoter-swap construct; (E) *whi2Δ*; and (F) *HAP1ΔTy1*. Amplicons were resolved on 3% agarose gels alongside a 100-bp DNA ladder. Numbers (1–5, 1–10, 1–11) designate tested transformant colonies; WT: untransformed wild-type control; B: blank (no-template control). Primer sequences and details of the corresponding diagnostic PCR assays, including expected amplicon sizes, are provided in Tables S1 and S2, respectively.

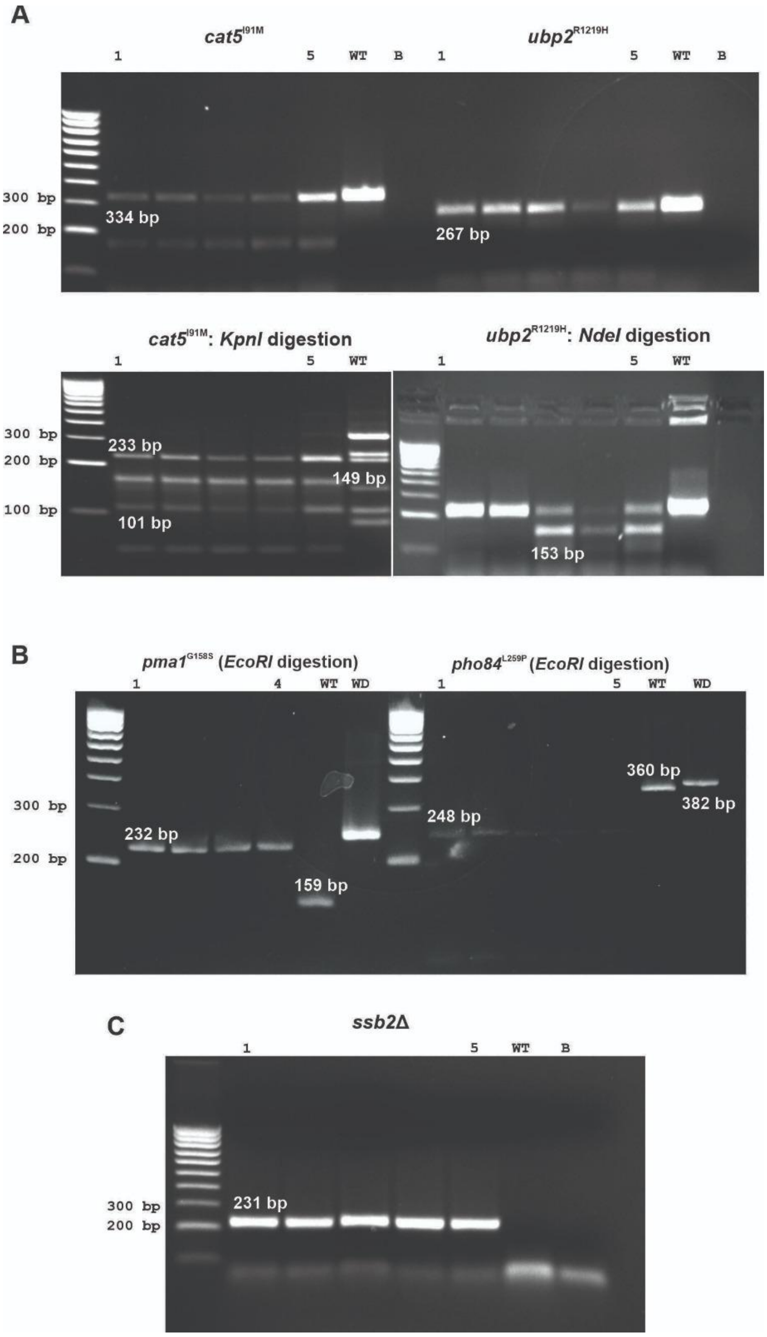


**Figure S26. Molecular confirmation of targeted point mutations and single-gene deletions for pooled screening.** (A–C) Diagnostic colony PCR and PCR-RFLP screening of engineered *S. cerevisiae* mutant strains: (A) Colony PCR amplicons and restriction digests for $cat5^{I91M}$ (KpnI digestion) and $ubp2^{R1219H}$ (NdeI digestion); (B) PCR assays for $pma1^{G158S}$ (EcoRI digestion) and $pho84^{L259P}$ (EcoRI digestion); (C) Diagnostic colony PCR confirming the *ssb2Δ* deletion allele. Amplicons and cleavage products were resolved on 3% agarose gels alongside a 100-bp DNA ladder. Numbers (1–4 or 1–5) designate tested transformant colonies; WT: digested wild-type control; WD: undigested wild-type control (without digestion); B: blank (no-template control). Primer sequences and details of the corresponding diagnostic PCR assays, including expected amplicon sizes, are provided in Tables S1 and S2, respectively.

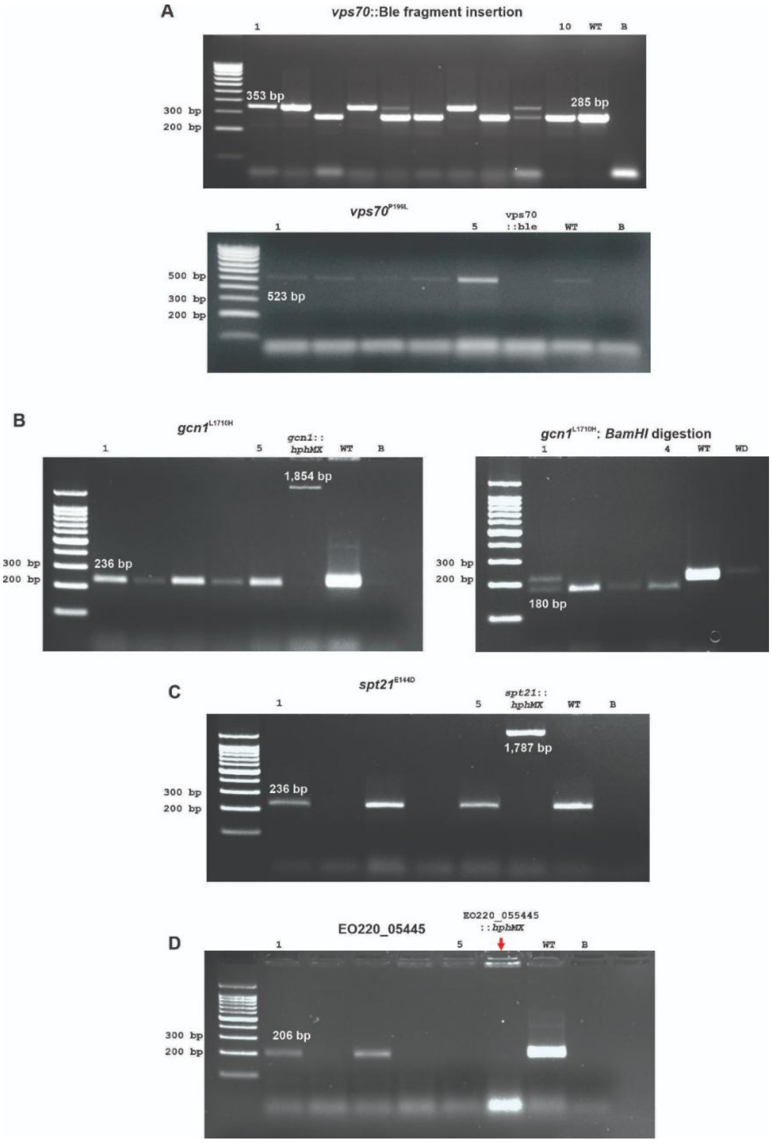


**Figure S27. Molecular confirmation of candidate point mutations, cassette integrations, and gene disruptions for pooled screening.** (A–D) Diagnostic colony PCR and restriction digest screening of engineered mutant strains: (A) Screening of the *vps70*::*ble* fragment integration followed by replacement with the $vps70^{P199L}$ allele; (B) Colony PCR amplicons and BamHI restriction digest assays confirming the $gcn1^{L1710H}$ point mutation following removal of the *hphMX* cassette (*gcn1*::*hphMX*); (C) Diagnostic PCR screening for the $spt21^{E144D}$ point mutation following removal of the *hphMX* cassette (*spt21*::*hphMX*); (D) Diagnostic colony PCR confirming targeted disruption of *EO220_05445* (*EO220_05445*::*hphMX*) and introduction of a point mutation within its putative promoter region confirmed by ONT sequencing. Amplicons and cleavage products were resolved on 3% agarose gels alongside a 100-bp DNA ladder. Numbers (1–4, 1–5, or 1–10) designate tested transformant colonies; WT: wild-type control (or digested wild-type control); WD: undigested wild-type control; B: blank (no-template control). All allele replacements were confirmed by ONT sequencing. Primer sequences and details of the corresponding diagnostic PCR assays, including expected amplicon sizes, are provided in Tables S1 and S2, respectively.
